# Autologous immunopeptidomics and target-agnostic T cell cloning resolve two checkpoints of CD8^+^ T cell immunodominance

**DOI:** 10.64898/2026.11.28.769863

**Authors:** Cecilia Adragna, Camilla Tagliabue, Emilia Malvicini, Matteo Pecoraro, Corinne De Gregorio, Tommaso Basini, Mariacristina Crosti, Blanca Maria Fernandez, David Jarrossay, Donatella Galgano, Ludovica Bruno, Federica Sallusto, Antonio Lanzavecchia

## Abstract

CD8^+^ T cell responses focus on a few immunodominant epitopes, yet how this hierarchy is selected from the peptides naturally presented in the same individual remains undefined. Here we combine immunopeptidomics of Spike-transduced autologous B cells with target-agnostic cloning of memory and in vivo-activated CD8^+^ T cells in five SARS-CoV-2-vaccinated donors. Of 115–181 predicted strong HLA class I binders per genotype, only 14–32 were recovered from autologous HLA molecules, alongside 13–25 weak or unpredicted binders. In every donor, the vast majority of Spike-specific clones converged on just 2–3 immunodominant peptides, including two N-glycanase-deamidated peptides and a predicted non-binder, while a few additional presented ligands elicited smaller, subdominant responses. Two HLA-identical brothers displayed nearly identical Spike immunopeptidomes yet established partially divergent T cell responses. Collectively, our findings demonstrate that immunodominance is shaped by drastic, unpredictable attrition at antigen processing followed by narrow, donor-specific selection by the host T cell repertoire, leaving most predicted binders as cryptic peptides that can elicit only futile T cell responses.

## Introduction

CD8^+^ T cells protect against viral infections and cancer by recognizing short peptides presented by HLA class I molecules^1^. These peptides are generated from intracellular proteins by proteasomal degradation, transported into the endoplasmic reticulum by TAP, trimmed at their N termini by ERAP1/2, and loaded onto nascent HLA class I complexes^1,2^. Peptide–HLA binding motifs are well characterized, and computational algorithms can be used to predict numerous candidate binders within a complex antigen^3–9^. Yet, the CD8^+^ T cell response is known to focus on a small fraction of potentially binding peptides, a phenomenon defined as immunodominance^10–12^. Immunodominance hierarchies are highly reproducible in inbred mice^10,11^ and have often been assumed to be conserved among humans sharing HLA class I alleles. However, whether identical antigen presentation yields identical hierarchies in outbred humans or whether selection among presented peptides is contingent on the individual T cell repertoire has not been directly tested.

Three main factors have been proposed to underpin CD8^+^ T cell immunodominance: (i) the efficiency with which individual peptides are generated by the antigen processing machinery^13^; (ii) the stability of the peptide–HLA complex at the cell surface, which determines the duration and extent of TCR stimulation^14–16^; and (iii) the size and composition of the peptide-specific precursor pool in the pre-existing T cell repertoire, shaped by naive T cell diversity^17–20^ and prior antigenic exposure^21,22^. The relative contribution of these factors, and whether presentation alone predicts immunodominance, has not been assessed systematically for a defined antigen, because no study has combined mass-spectrometric definition of the presented peptide repertoire with unbiased analysis of the T cell response in the same individual. Prior viral immunopeptidomics studies have profiled infected cell lines or monoallelic surrogates rather than autologous donor APCs^23–25^, whereas the closest autologous comparisons come from tumor immunopeptidomics paired with functional screening of tumor-infiltrating lymphocytes^26,27^, in which the source antigens are undefined.

Understanding immunodominance has direct consequences for vaccine design and for predicting T cell responses to pathogens and tumors. Current epitope discovery relies predominantly on in silico prediction of HLA binders^28^, which remains blind to processing constraints and to non-canonical peptide species such as those of unusual length or bearing post-translational modifications^29–32^. In contrast, mass spectrometry-based immunopeptidomics directly identifies the peptides presented at the cell surface^33,34^. Here we combine immunopeptidomics of autologous Spike-transduced APC with the isolation of T cell clones from memory or in vivo activated CD8^+^ T cells in donors vaccinated against SARS-CoV-2 and show that successive attrition at the processing and repertoire checkpoints reduces over a hundred predicted binders per genotype to the two or three peptides that dominate the CD8^+^ T cell response.

## Results

### Immunopeptidomics recovers a small and partly unpredicted subset of Spike peptides

We studied five donors (D1–D5) who had received at least three doses of the Wuhan-Hu-1-based BNT162b2 mRNA vaccine, two of whom (D3 and D5) are HLA-identical brothers (**Supplementary Table 1**). EBV-immortalized B cell lines (B-LCLs) from each donor were transduced with lentiviral vectors encoding the S1 or S2 subunit of Spike. HLA class I complexes were immunoprecipitated with the monoclonal antibody W6/32 and the bound peptides identified by LC-MS/MS^33,34^. For each genotype, we defined candidate strong binders as Spike-derived peptides of 8-12 residues with a NetMHCpan-4.1 %Rank below 0.5, yielding 173, 115, 121 and 181 peptides for the genotypes of D1, D2, D3/D5 and D4, respectively (**Fig. 1a** and **Supplementary Table 2**). Of these predicted strong binders, only 26, 19, 20 and 32 were recovered from the Spike-transduced B-LCLs of D1, D2, D3 and D4, respectively (**Fig. 1b** and **Supplementary Table 3**), corresponding to 15-18% of the binders predicted for each genotype. Recovery was not ordered by predicted binding rank: the identified peptides spanned the full range of %Rank below 0.5, and for each recovered peptide there were others of equal or better rank that were not detected (**Fig. 1b**). Conversely, the eluted repertoire contained peptides excluded by standard prediction (15, 15, 25 and 13 in D1-D4), which were ranked either as weak binders (%Rank 0.5–2) or as non-binders (%Rank > 2).

**Figure 1.**
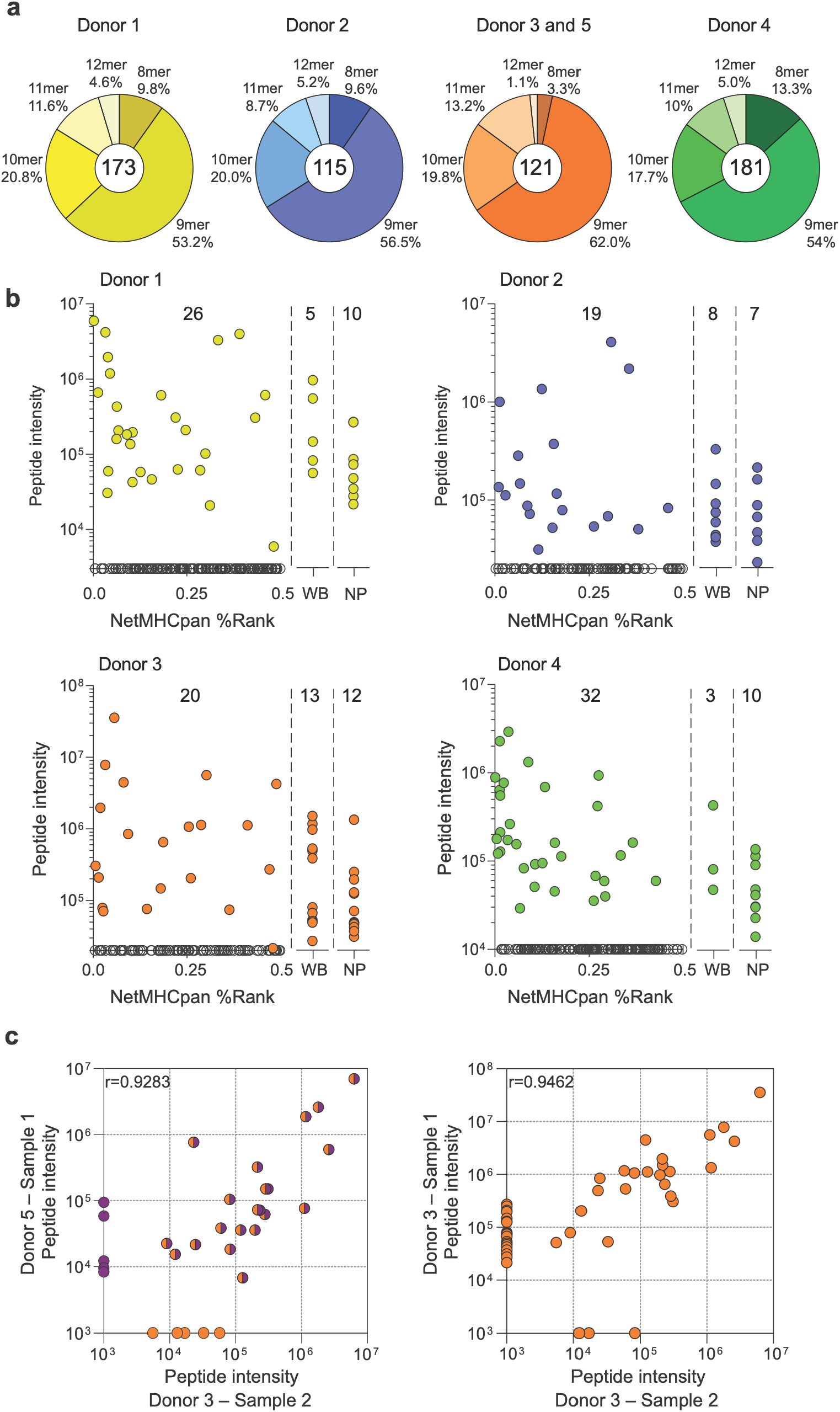
Only a fraction of predicted HLA binders is recovered in the immunopeptidome of Spike-transduced B-LCLs. **a**, Pie charts showing for each donor genotype the total number and length distribution of predicted strong-binding 8-mer to 12-mer peptides (NetMHCpan-4.1 %Rank < 0.5). **b**, B-LCLs from Donors 1 to 4 were transduced with lentiviral vectors encoding the S1 and S2 subdomains of Wuhan-Hu-1 Spike. The cells were lysed, HLA class I complexes were immunoprecipitated with the W6/32 antibody, and bound peptides were identified by LC-MS/MS. Each filled symbol represents a peptide identified by immunopeptidomics, plotted by NetMHCpan-4.1 %Rank (x-axis) against its peptide intensity (y-axis). Open symbols along the x-axis are peptides predicted to be strong binders but undetected (%Rank < 0.5; **Supplementary Table 2**). Also shown are peptides recovered by immunopeptidomics and predicted to be weak binders (WB, %Rank 0.5–2) or non-predicted (NP, %Rank > 2). Numbers at the top of each section indicate the count of recovered peptides in each category. **c**, Spike immunopeptidomes of the HLA-identical brothers (Donors 3 and 5), showing a comparative analysis at the peptide level. The left plot shows two parallel runs of matched depth for Donors 3 and 5. The right plot compares two biological replicates of Donor 3 samples. Correlation was assessed using Pearson’s correlation coefficient (two-sided *P* < 0.0001; left graph n = 31 peptide pairs, right graph = 49 peptide pairs).

To assess the extent to which the immunopeptidome is determined by HLA genotype alone, we analyzed transduced B-LCLs from the two HLA-identical brothers (D3 and D5) in parallel and at matched depth. Of 26 peptides detected in either donor in this comparison, 21 were shared, with a correlation of *r* = 0.9283 between their intensities (**Fig. 1c**). For comparison, two independent analyses of D3 shared 23 of 26 peptides at *r* = 0.9462. Concordance between the brothers was thus comparable to that of biological replicates, indicating that an identical HLA class I genotype specifies a largely reproducible immunopeptidome.

Allowing for post-translational modifications in the database search identified an additional set of peptides carrying an asparagine-to-aspartate deamidation, detected as a mass shift of +0.98 Da (**Supplementary Table 3**). The modified residues (N122, N165, N343 and N616) lie within canonical N-X-S/T sequons and correspond to documented Spike N-glycosylation sites^35^. Deamidation at N122 yielded a 9-mer in D4 (DATNVVIKV), whereas deamidation at N343 yielded a nested family comprising a 13-mer in D4 (GEVFDATRFASVY), a 12-mer in D3 and D5 (EVFDATRFASVY), an 11-mer (S158-168, RVYSSANDCTF) and 10-mer and 9-mer truncations in D3 (FDATRFASVY and DATRFASVY). Deamidation at N616 yielded two nested peptides in D4 (VLYQDVDCTEV and LYQDVDCTEV).

Collectively, this analysis shows that in silico prediction and physical presentation identify overlapping but distinct sets of peptides. More than 80% of predicted strong binders were not detected on HLA class I molecules, whereas roughly a third to a half of the presented peptides were not predicted as strong binders, including species generated by post-translational modification.

### Target-agnostic cloning of memory CD8^+^ T cells maps the response to two or three peptides per donor

To identify vaccine-specific CD8^+^ T cells without prior epitope assumptions, CellTrace Violet (CTV)-labeled PBMCs from the five donors were stimulated for 7 days with ChAdOx1 nCoV-19^36^, used here solely as a source of Spike antigen. Proliferating CTV^lo^CD25^+^CD8^+^ T cells were identified in all 5 donors. The cells were sorted and cloned by limiting dilution (**Fig. 2a** and **Extended Data Fig. 1a, b**). T cell clones were found to recognize S1- or S2-transduced autologous B-LCLs and, in some experiments, autologous monocyte-derived dendritic cells (moDCs) infected with ChAdOx1 nCoV-19 (**Fig. 2b, c**). Across the five donors, 168 T cell clones recognized S1- or S2-transduced B-LCLs, with the proportion mapping to S1 or S2 varying among donors (**Fig. 2d**). TRBV sequencing of 143 clones resolved them into 29 clonotypes, with the largest clonotypes such as 1.1 and 2.5 comprising 30 and 18 sister clones, respectively (**Fig. 2e**).

**Figure 2.**
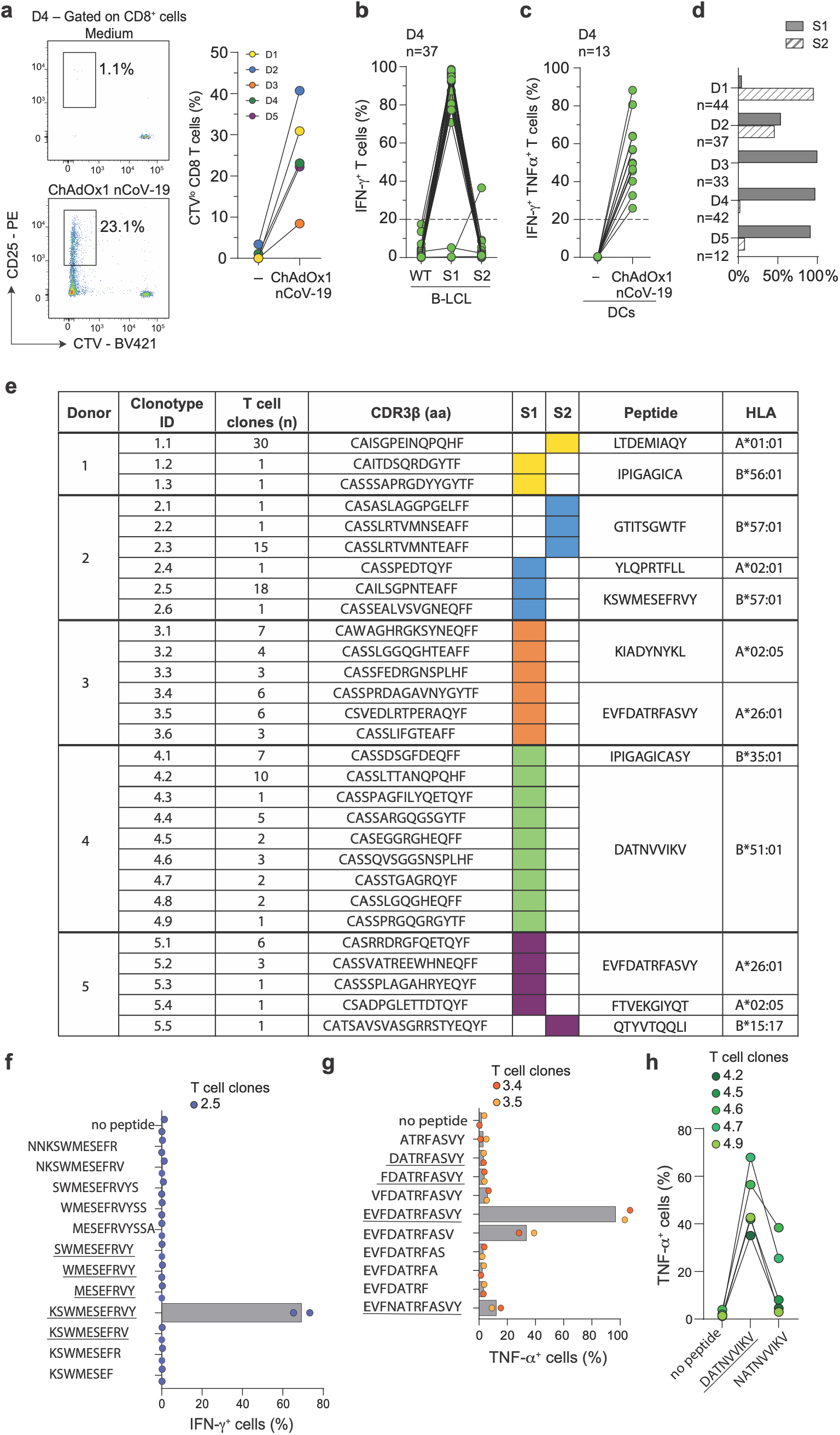
Target-agnostic stimulation of memory CD8^+^ T cells identifies 2–3 dominant Spike peptides per donor. CTV-labeled PBMCs were cultured for 7 days, left untreated (medium) or stimulated with ChAdOx1 nCoV-19. Proliferating CTV^lo^CD25^+^CD8^+^ T cells were sorted and cloned by limiting dilution. The clones were sequenced to identify clonotypes and their specificity was mapped using synthetic peptides identified by immunopeptidomics. **a**, Representative flow cytometry plots of CD8^+^ gated T cells from D4 (left) and percentage of proliferating CTV^lo^CD25^+^CD8^+^ T cells across the 5 donors (right). **b**, Percentage of IFN-γ^+^ T cells among individual clones from D4 (n = 37) stimulated with untransduced (WT) autologous B-LCLs or autologous B-LCLs transduced with S1 or S2 lentiviral vectors. **c**, Percentage of IFN-γ^+^TNF-α^+^ T cells among individual clones from D4 (n = 13) stimulated with uninfected (−) or ChAdOx1 nCoV-19-infected autologous moDCs. **d**, Proportion of Spike-specific clones per donor mapping to S1 or S2; n, number of CD8^+^ T cell clones tested. **e**, Clonotypes identified in each donor, showing the number of sister clones (n) for each clonotype defined by TCRβ CDR3 amino acid sequence, recognition of S1- or S2-transduced B-LCLs (colored boxes), peptide specificity, and restricting HLA class I allele. **f**, IFN-γ^+^ response of two sister clones of clonotype 2.5 (D2) to autologous B-LCLs pulsed with N- and C-terminal length variants of KSWMESEFRVY. **g**, TNF-α^+^ response of clonotypes 3.4 and 3.5 (D3) to autologous B-LCLs pulsed with N- and C-terminal length variants of EVFDATRFASVY or the unmodified counterpart EVFNATRFASVY. **h**, TNF-α^+^ response of clonotypes 4.2, 4.5, 4.6, 4.7, and 4.9 (D4) to the deamidated DATNVVIKV peptide and its unmodified counterpart NATNVVIKV. Underlined sequences in **f–h** indicate peptides recovered by immunopeptidomics.

Testing the T cell clones against the synthetic peptides identified by immunopeptidomics assigned a specificity to every clonotype (**Fig. 2e**). In each donor, the clones converged on two or three peptides, which we define operationally as immunodominant: LTDEMIAQY and IPIGAGICA in D1; GTITSGWTF, YLQPRTFLL and KSWMESEFRVY in D2; and IPIGAGICASY and DATNVVIKV in D4. The two HLA-identical brothers both responded dominantly to the deamidated 12-mer EVFDATRFASVY but diverged on the remaining specificities. In particular, KIADYNYKL was recognized by clones from D3 but not from D5, a finding that was supported by the analysis of polyclonal vaccine-reactive T cells of D5 that likewise failed to respond to KIADYNYKL (**Extended Data Fig. 2**). Clones from D5 instead recognized QTYVTQQLI and, unexpectedly, FTVEKGIYQT, a peptide present in the immunopeptidome of both brothers but predicted to be a non-binder (**Fig. 2e**).

HLA class I restriction was provisionally inferred from NetMHCpan-4.1 predicted binding ranks across the donor’s HLA genotype (**Supplementary Table 3**) and confirmed by testing against peptide-pulsed monoallelic B-LCLs or allogeneic B-LCLs sharing only the candidate allele (**Extended Data Fig. 3**).With few exceptions, the peptides recognized by T cells had favorable predicted binding rank and high MS intensity, yet most presented peptides of comparable or superior rank and intensity were not recognized (**Extended Data Fig. 4**).

Because several dominant epitopes are longer than the canonical nine residues and co-eluted with shorter nested forms, we determined the optimal length required for T cell recognition by pulsing autologous B-LCLs with graded length variants. In D2, immunopeptidomics identified the 11-mer KSWMESEFRVY (HLA-B*57:01, %Rank 0.356) at high intensity alongside shorter trimmed forms, and both sister clones tested were strictly specific for the 11-mer (**Fig. 2f**). In D3, the deamidated 12-mer EVFDATRFASVY was recovered together with shorter nested peptides, and both clonotypes tested recognized only the 12-mer and only in its deamidated form (**Fig. 2g**). In D4, all five DATNVVIKV-specific clonotypes tested recognized the deamidated peptide, and two of them also cross-reacted with the unmodified peptide NATNVVIKV, which was not itself recovered from HLA class I (**Fig. 2h**).

### Further T cell specificities are found among presented but not among cryptic peptides

The T cell clones isolated after ChAdOx1 nCoV-19 restimulation accounted for only two or three of the presented peptides in each donor. We therefore searched for T cell responses to the remaining presented peptides and asked in parallel whether predicted strong binders absent from the immunopeptidome could elicit responses when supplied as synthetic peptides. CTV-labeled PBMCs from D1–D5 were stimulated for 7 days with one of three peptide pools: (i) the peptides identified as dominant in that donor (dominant pool); (ii) the remaining peptides recovered by immunopeptidomics (subdominant pool); or (iii) predicted strong binders not recovered by immunopeptidomics (cryptic pool) (**Supplementary Table 4**). In all five donors the proliferative responses to the dominant pool were 3- to 15-fold greater than to the subdominant pool, whereas responses to the cryptic pool were indistinguishable from the unstimulated control (**Fig. 3a**). The same hierarchy was observed upon secondary stimulation of polyclonal vaccine-reactive T cells with the three peptide pools (**Extended Data Fig. 5**).

**Figure 3.**
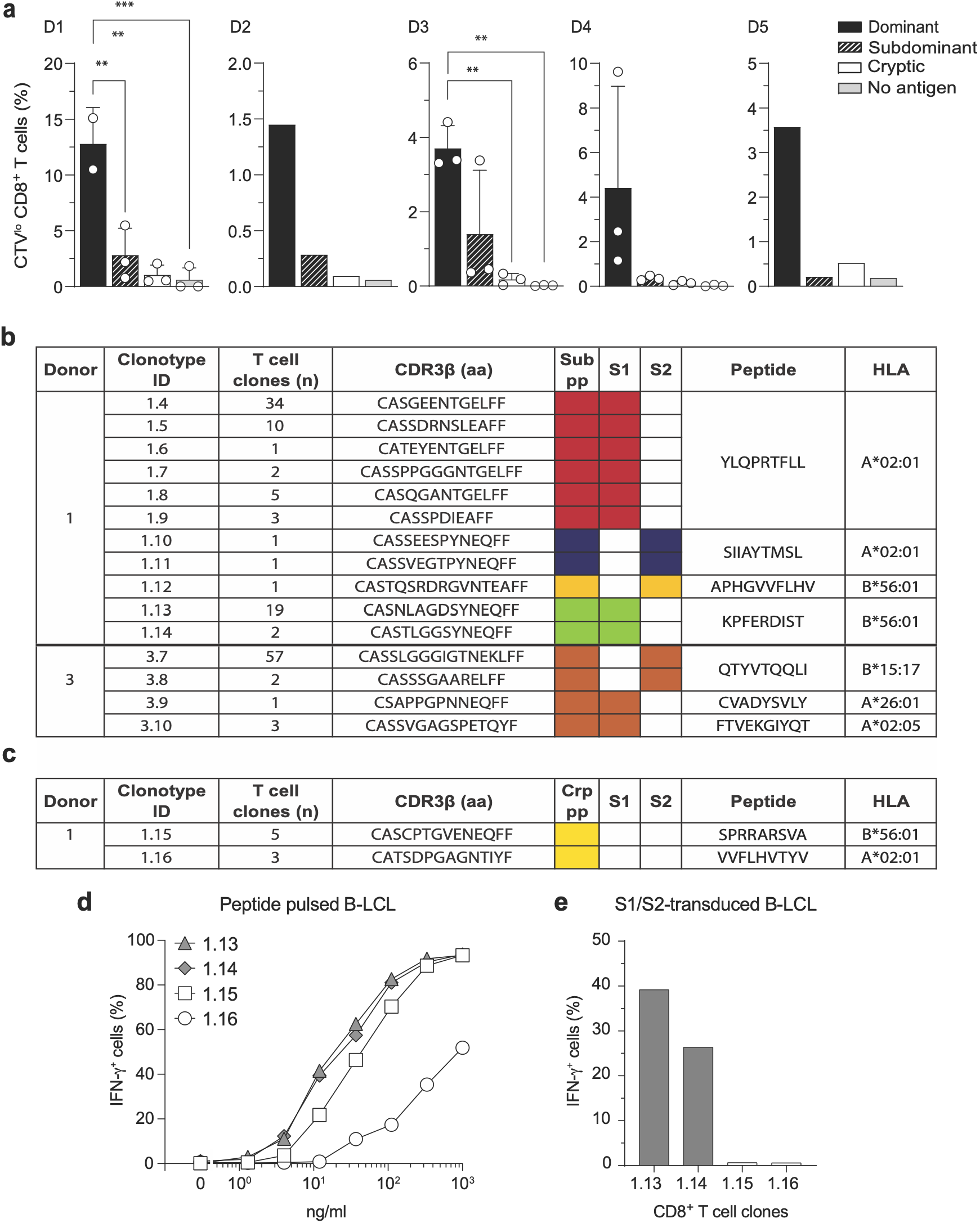
Search for T cells recognizing subdominant and cryptic peptides. **a**, CTV-labeled PBMCs from the 5 donors were stimulated for 7 days with pools of: (i) the donor’s dominant peptides identified in Fig. 2 (Dominant), (ii) the remaining immunopeptidomics-identified peptides (Subdominant), or (iii) predicted strong binders not recovered by immunopeptidomics (Cryptic), or no antigen. Shown is the percentage of proliferating CTV^lo^CD8^+^ T cells. Bars, mean ± s.d. (n = 2–3 independent replicates for D1, D3, and D4; n = 1 for D2 and D5); symbols, individual replicates. \**P* < 0.05, \*\**P* < 0.01, \*\*\**P* < 0.001, one-way ANOVA followed by Tukey’s multiple-comparisons test. **b**, Proliferating T cells from subdominant- and cryptic-stimulated cultures were sorted and cloned. Clonotypes isolated after stimulation with the subdominant peptide pool in D1 and D3, showing the number of sister clones (n), TCRβ CDR3 amino acid sequence, recognition of autologous B-LCLs pulsed with the subdominant peptide pool (Sub pp) or transduced with S1 or S2 (colored boxes), subdominant peptide specificity, and restricting HLA class I allele. For D1, clonotypes are color-coded by peptide specificity, with colors matching those shown in Fig. 4g. **c**, Clonotypes isolated after stimulation with the cryptic peptide pool (Crp pp) in D1, presented as in **b**. **d**, IFN-γ^+^ response of two subdominant-specific clones (1.13 and 1.14, specific for KPFERDIST) and two cryptic-specific clones (1.15, specific for SPRRARSVA; 1.16, specific for VVFLHVTYV) from D1 to autologous B-LCLs pulsed with titrated concentrations of their cognate synthetic peptides. **e**, IFN-γ^+^ response of the same four clones to S1- or S2-transduced autologous B-LCLs.

T cell clones could be isolated from the subdominant-pool stimulated cultures in D1 and D3, though not in the other donors (**Fig. 3b**). In D1, 11 clonotypes recognized four presented peptides (YLQPRTFLL, SIIAYTMSL, APHGVVFLHV and KPFERDIST). In D3, the four clonotypes isolated recognized three peptides: QTYVTQQLI and FTVEKGIYQT, which were identified as dominant in the HLA-identical brother D5, as well as CVADYSVLY. All these clones recognized S1- or S2-transduced autologous B-LCLs (**Fig. 3b**). Targeted stimulation with the remaining presented ligands thus uncovers additional specificities without altering the dominance hierarchy, indicating that these subdominant peptides are naturally presented at levels sufficient for recognition, but the T cell responses they elicit are substantially smaller.

Cloning of T cells from the cryptic-pool cultures yielded only two clonotypes, both from D1, specific for SPRRARSVA (%Rank 0.092, HLA-B*56:01) and VVFLHVTYV (%Rank 0.153, HLA-A*02:01) (**Fig. 3c**). Both clones responded robustly to titrated synthetic peptide, yet neither recognized Spike-transduced autologous B-LCLs (**Fig. 3d, e**). The fact that these clones were recovered only as singletons from cultures lacking detectable bulk proliferation suggests that they may have been primed in vitro from naive precursors. Notably, SPRRARSVA spans the furin cleavage site at the S1/S2 junction^37^, whereas VVFLHVTYV overlaps by six residues with APHGVVFLHV, a peptide naturally presented in the same donor and recognized by subdominant clones.

Taken together, CD8^+^ T cell clones specific for dominant and subdominant peptides invariably recognized Spike-transduced autologous B-LCLs and differed only in their clonal abundance. By contrast, predicted strong binders absent from the immunopeptidome failed to elicit bulk memory proliferation, and the rare clones isolated against them recognized synthetic peptide but were blind to cells expressing endogenous Spike.

### Analysis of in vivo activated T cells confirms the immunodominance hierarchy

The approaches above rely on in vitro restimulation of memory CD8^+^ T cells, which could favor high-avidity or rapidly dividing clonotypes and be influenced by the viral vector or APC type. To sample the vaccine response without in vitro selection, we collected PBMCs from D1 and D2 six days after BNT162b2 booster vaccination (following the third dose in D1 and the fourth dose in D2), when recently activated effector CD8^+^ T cells transiently peak in the circulation^38^. Activated CD38^+^HLA-DR^+^CD8^+^ T cells were sorted (**Fig. 4a** and **Extended Data Fig. 1c**); one aliquot was cloned directly by limiting dilution, and the other was analyzed ex vivo by paired single-cell RNA and TCR sequencing.

**Figure 4.**
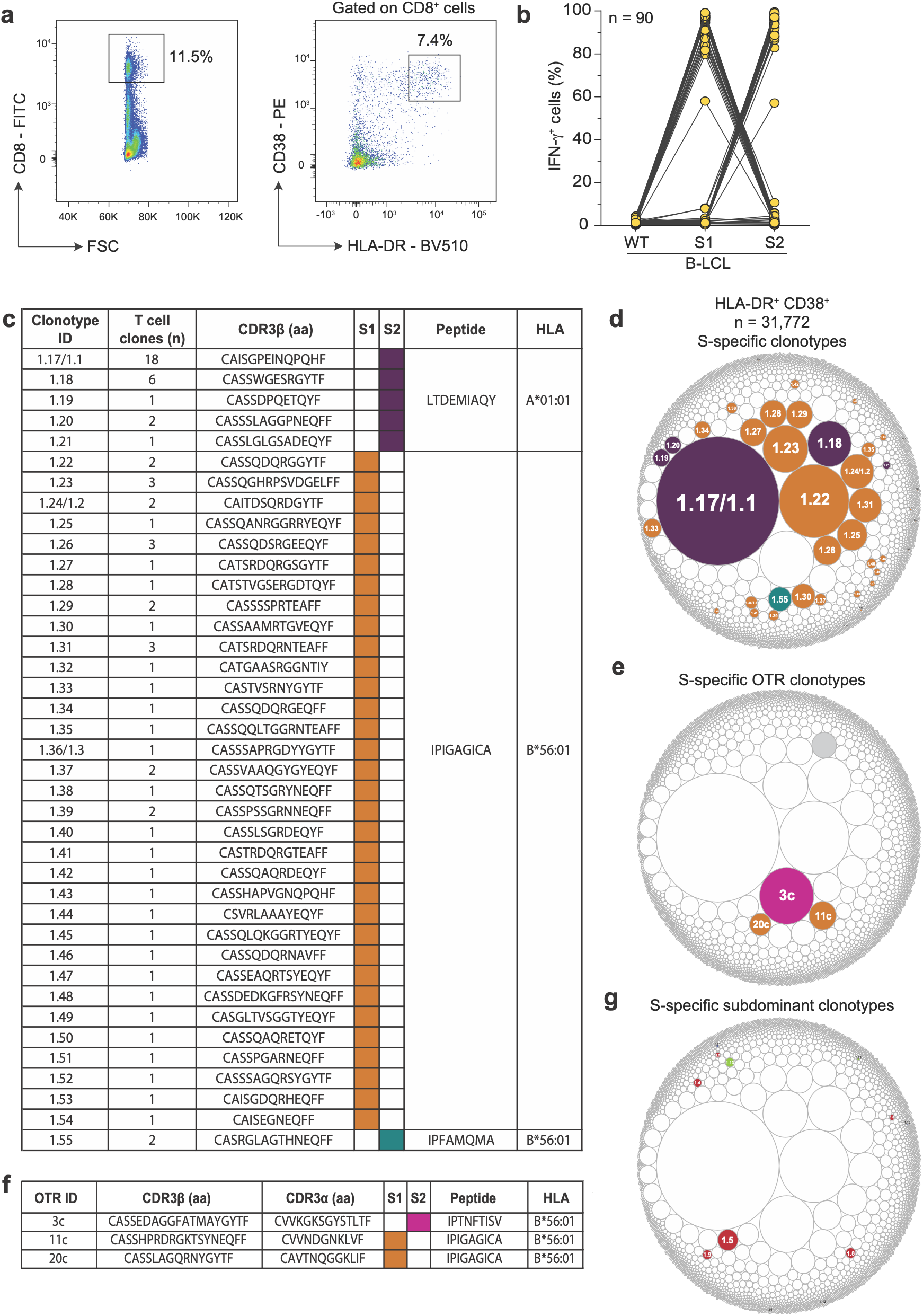
Immunodominance analyzed on in vivo-activated CD8^+^ T cells. **a**, Representative flow cytometry plots showing the isolation of recently activated CD38^+^HLA-DR^+^CD8^+^ T cells from D1 on day 6 after BNT162b2 vaccination; sorted cells were partly cloned by limiting dilution and partly analyzed by single-cell mRNA and TCR sequencing. **b**, Percentage of IFN-γ^+^ T cells among individual clones from D1 (n = 90) stimulated with untransduced (WT) autologous B-LCLs or autologous B-LCLs transduced with S1 or S2 lentiviral vectors. **c**, Clonotypes and sister clones (n) recovered by limiting-dilution cloning in D1, showing TCRβ CDR3 amino acid sequence, recognition of S1- or S2-transduced autologous B-LCLs (colored boxes), peptide specificity, and restricting HLA class I allele. Clonotypes already identified in Fig. 2 are indicated (1.17/1.1, 1.24/1.2, and 1.36/1.3). **d**, Bubble plot depicting the clonal composition of the sorted CD38^+^HLA-DR^+^CD8^+^ population (n = 31,772 cells) obtained from single-cell sequencing. Each bubble represents one clonotype and its area the size of the clonal family; filled bubbles denote Spike-specific clonotypes colored by peptide specificity as in **c**. **e, f**, Mapping of additional clonotypes that were not identified by limiting-dilution cloning. Paired TCRα and TCRβ sequences from four unmapped clonal families in the single-cell data were re-expressed by orthotopic TCR replacement (OTR) and tested for peptide specificity, leading to the identification of three Spike-specific clonotypes (**e**, colored bubbles; **f**, table of CDR3β and CDR3α sequences, S1/S2 recognition, peptide specificity, and HLA restriction) and one clonotype that was not Spike-specific. **g**, Subdominant Spike-specific clonotypes identified in D1 (from Fig. 3b) mapped onto the bubble plot.

In D1, 80 of the 90 clones isolated (89%) recognized S1- or S2-transduced autologous B-LCLs (**Fig. 4b**), demonstrating that nearly all recently activated circulating CD8^+^ T cells in this donor were Spike-specific. Of these, 73 clones (comprising 38 clonotypes) recognized the two dominant peptides previously identified from in vitro restimulation of memory T cells, LTDEMIAQY and IPIGAGICA, while two clones recognized a third presented peptide, IPFAMQMA (**Fig. 4c**). Single-cell TCR sequencing of the same sorted population resolved the clonal composition of the response (**Fig. 4d**). The largest clonal family was specific for LTDEMIAQY, and families specific for IPIGAGICA accounted for most of the remainder, demonstrating that the in vivo frequency distribution directly mirrored both the limiting-dilution clones and the hierarchy inferred from memory T cells. The combined single-cell RNA-seq analysis identified seven transcriptionally distinct clusters, characterized by differential expression of genes associated with T cell activation, proliferation, differentiation and cytotoxicity (**Extended Data Fig. 6**).

To assign specificities to clonal families not captured by T cell cloning, paired TRAV and TRBV sequences from four unmapped clonotypes in the single-cell dataset were re-expressed via orthotopic TCR replacement (OTR)^39^ and screened against the eluted Spike peptides. Two reconstructed TCRs recognized IPIGAGICA, one recognized an additional HLA-B*56:01-restricted peptide (IPTNFTISV), and one was not Spike-specific (**Fig. 4e,f**). Furthermore, several subdominant clonotypes previously isolated from memory T cells (**Fig. 3b**) were identified as minor expansions within the in vivo-activated population (**Fig. 4g**).

Applying the same strategy to D2 yielded 35 Spike-specific clones across 17 clonotypes. Thirteen clonotypes recognized GTITSGWTF or YLQPRTFLL, two of the three dominant epitopes identified in this donor after memory T cell cloning. The remaining four clonotypes recognized three additional peptides: KIADYNYKL, RLQSLQTYV and ADAGFIKQY (**Extended Data Fig. 7**).

Collectively, direct analysis of in vivo-activated T cells and target-agnostic cloning of memory T cells converge on the same immunodominance hierarchy. In every donor and by both approaches, two or three presented peptides account for the vast majority of responding CD8^+^ T cells, while deeper sampling uncovers minor specificities without altering the dominant targets.

### Diversity in the polyclonal responses to dominant peptides

Focusing of the CD8^+^ T cell response onto two or three epitopes per donor could in principle render immunity vulnerable to viral escape if a single point mutation abrogated recognition across the responding repertoire^40–42^. However, this vulnerability depends on whether distinct clonotypes recognizing the same peptide share identical residue requirements. We therefore mapped the fine specificity of 25 IPIGAGICA-specific clonotypes from D1 and 4 YLQPRTFLL-specific clonotypes from D2 using alanine-substituted peptide panels. Clonotypes targeting the same peptide-HLA complex displayed diverse patterns of residue dependence, such that substitutions abolishing recognition by some clonotypes left others unaffected (**Extended Data Fig. 8**). The same principle held for three KIADYNYKL-specific clonotypes in D3 evaluated by alanine scanning, conservative substitutions, and naturally occurring SARS-CoV-2 variant peptides carrying the K417N (Beta, Omicron and Delta AY.1) or K417T (Gamma) mutations^40^ (**Supplementary Table 5**): one clonotype lost recognition of both variants, whereas the other two recognized the wild-type and variant peptides equally (**Extended Data Fig. 9**). These findings illustrate how, in the face of extreme focusing at the peptide level, a polyclonal T cell response can accommodate different peptide variants, ensuring that viral escape from individual clonotypes does not equate to escape from the response.

## Discussion

Several experimental strategies have been developed to determine the extent and mechanism of CD8^+^ T cell immunodominance. In a foundational study of vaccinia virus infection in HLA-transgenic mice, Assarsson et al.^12^ screened predicted synthetic peptides for in vitro MHC binding and T cell recognition, concluding that only a small fraction of binders is recognized by T cells on infected targets. In humans, Tenzer et al.^13^ used a biochemical approach to link HIV-1 Gag CTL immunodominance to intracellular processing, concluding that the efficiency of proteolytic cleavage correlates with epitope dominance. More recently, mass spectrometry-based immunopeptidomics has been used to identify viral peptides eluted from HLA class I molecules on SARS-CoV-2-infected cell lines^23–25^ or on moDCs pulsed with AAV9 viral capsids^43^. While these studies improved epitope discovery and identified non-canonical ligands missed by in silico predictions, they assessed T cell reactivity only by bulk PBMC restimulation with synthetic peptides or peptide–MHC multimer staining, approaches that neither verify recognition of endogenously processed antigen on autologous targets nor resolve the clonal hierarchy of the response. Conversely, unbiased T cell discovery platforms, such as T cell cloning against infected autologous cells^44^ or genome-wide minigene screens^45,46^, map the targets of responding CD8^+^ T cells without prior peptide assumptions, but because they do not define the presented ligandome, they cannot distinguish whether unrecognized candidate binders fail to be generated by antigen processing or are presented on the cell surface and ignored by the T cell repertoire. Here we applied an experimental approach that combines mass spectrometry-based immunopeptidomics of autologous antigen-presenting cells with target-agnostic saturation cloning of responding CD8^+^ T cells both in vitro and ex vivo within the same individuals. By applying this analysis to five SARS-CoV-2-vaccinated donors, we resolve CD8^+^ T cell immunodominance into two successive checkpoints: a drastic attrition at antigen processing that eliminates more than 80% of predicted strong HLA class I binders, followed by a narrow, donor-specific selection by the host T cell repertoire that focuses the vast majority of the clonal response onto just two or three of the presented peptides.

At the first checkpoint, over 80% of Spike peptides predicted by NetMHCpan-4.1^3^ to be strong binders (%Rank < 0.5), including peptides carrying optimal residues at both primary anchors, were absent from the autologous immunopeptidome. We refer to these unpresented strong binders as cryptic peptides, in the classical sense of determinants that bind MHC molecules as synthetic peptides but are not generated during intracellular processing of the native antigen^47^. To overcome the limitations of binding predictions alone, computational algorithms have been developed to incorporate proteasomal cleavage specificity, TAP transport efficiency, and flanking-sequence processing rules^8,9,48,49^. However, evaluating the Spike sequence across our donors’ HLA genotypes with MHCflurry 2.0^8^ did not overall improve prediction of the physically eluted repertoire (**Supplementary Table 6**), reflecting the complex, context-dependent nature of intracellular proteolysis and trimming. Crucially, when we stimulated donor PBMCs with pools of cryptic strong binders, no bulk memory proliferation was observed, and the rare single-cell clones isolated responded strongly to synthetic peptide but failed to recognize autologous cells expressing endogenous Spike, demonstrating that including unpresented predicted binders in subunit or peptide vaccines generates only futile T cell responses. These findings also caution against interpreting previous studies that stimulated PBMCs with large panels of predicted peptides or stained with predicted peptide-MHC multimers without validating recognition of endogenously processed antigen^50,51^.

Conversely, roughly a third to a half of the peptides recovered in the autologous immunopeptidome were missed by strong-binder thresholds because of weak predicted affinity, non-canonical length, or post-translational modification. These included the unpredicted HLA-A*02:05 10-mer FTVEKGIYQT (eluted in all five donors and immunodominant in D5) as well as extended 11-mer and 12-mer peptides (KSWMESEFRVY in D2 and EVFDATRFASVY in D3 and D5) that co-eluted with shorter nested truncations. Testing individual T cell clones against graded N- and C-terminal length variants showed at the clonal level that dominant TCRs strictly require the intact 11-mer KSWMESEFRVY or 12-mer EVFDATRFASVY and fail to recognize the co-eluted 9-mer and 10-mer forms, explaining why canonical 9-mer predictions and overlapping 15-mer pools miss these specificities^43^. Equally striking was the identification of deamidated Spike peptides carrying an aspartate in place of asparagine at N122, N165, N343, and N616, corresponding to N-glycosylated sequons on native Spike. Early biochemical studies on melanoma tyrosinase^29,52,53^ and experimental viral glycoproteins^54,55^ demonstrated that N-glycosylated proteins are retrotranslocated from the ER to the cytosol, where peptide N-glycanase (PNGase) cleaves the glycan and converts glycosylated asparagine into aspartate, a modification also shown to reshape the tumor immunopeptidome^32^. Our work extends these findings by demonstrating that deglycosylation generates top immunodominant CD8^+^ T cell epitopes in a human antiviral vaccine response through two distinct mechanisms: in the HLA-B*51:01-restricted 9-mer DATNVVIKV (dominant in D4), the aspartate at P1 acts as an auxiliary HLA anchor, whereas in the HLA-A*26:01-restricted 12-mer EVFDATRFASVY (the top dominant epitope in both D3 and D5), the aspartate at P4 faces the TCR and creates a neo-epitope that dominant clonotypes strictly distinguish from the unmodified Spike sequence. Notably, an accompanying study shows that the same deamidated Spike peptides identified here are widely recognized by CD8⁺ T cells across a large cohort of vaccinated donors (Aoki et al., accompanying manuscript).

In the five donors analyzed, out of 26 to 46 Spike peptides physically presented per donor (including 14 to 32 predicted strong binders), only two or three dominate the CD8^+^ T cell response, while a few of the remainder elicit subdominant responses. Notably, all dominant and subdominant responses were restricted by HLA-A or HLA-B, and the identified peptides displayed anchor residues consistent with the canonical binding motifs of their respective HLA class I alleles, with a few exceptions (**Extended Data Fig. 10**). In contrast, HLA-C yielded very few eluted peptides and no detectable T cell clones, consistent with its roughly tenfold lower surface expression^56–58^. In mice, a study of CD8^+^ T cell responses to eight vaccinia virus epitopes found no correlation between surface peptide abundance and immunodominance^59^, whereas a study in influenza A virus identified epitope abundance, cross-priming efficiency, and peptide–MHC affinity and stability as correlates of response magnitude^60^, in agreement with human studies showing that peptide–MHC class I stability correlates better with CTL immunogenicity than equilibrium affinity^14–16^. A further mouse study showed that >80% of naturally presented vaccinia virus MHC class I ligands are immunogenic in at least some animals, suggesting that immunogenicity is broader at the population level than within individuals^61^. Our target-agnostic T cell cloning and peptide-pool restimulations reconcile these observations in humans: while targeted stimulation with the remaining presented ligands (the subdominant pool) confirms that additional presented peptides are recognized by low-frequency memory and ex vivo T cell clones reactive to endogenous Spike, unbiased cloning demonstrates that the response in every donor is overwhelmingly focused on just two or three epitopes.

Intrinsic features of a peptide–HLA complex, whether surface abundance or stability, cannot explain why the very same presented ligand is immunodominant in one individual, subdominant in a second, and completely ignored in a third. This second checkpoint, determined by the host T cell repertoire, is directly demonstrated both by comparing the HLA-identical brothers D3 and D5 and by tracking the recognition of shared HLA-A*02:01- and HLA-A*02:05-presented peptides across all five donors. Earlier studies comparing CD8^+^ T cell responses in HLA-identical siblings or monozygotic twins during chronic HIV-1 infection^62,63^ or after yellow fever vaccination^64^ observed both shared and divergent T cell expansions but could not exclude differences in viral mutational escape or directly verify that the presented peptide repertoire was identical between siblings. By profiling Spike-transduced autologous B-LCLs from the HLA-identical brothers D3 and D5 in parallel, we show that an identical HLA class I genotype specifies a virtually identical presented ligandome (r = 0.93), yet the two brothers establish partially divergent immunodominance hierarchies. Moreover, across all five donors, the same HLA-A*02:01 and HLA-A*02:05 ligands were repeatedly recovered, with KIADYNYKL and FTVEKGIYQT eluted in all five donors, YLQPRTFLL in four (D1–D4), and SIIAYTMSL and RLQSLQTYV in both D1 and D2, yet were differentially recognized across individuals. In the HLA-A*02:05-positive brothers, both responded dominantly to HLA-A*26:01 EVFDATRFASVY, but KIADYNYKL was dominant in D3 and unrecognized in D5, whereas FTVEKGIYQT (together with HLA-B*15:17 QTYVTQQLI) was dominant in D5 and subdominant in D3. Marked divergence was likewise observed among the three HLA-A*02:01-positive donors: YLQPRTFLL was dominant in D2 (where KIADYNYKL and RLQSLQTYV were recognized only by minor ex vivo clonotypes, and SIIAYTMSL and FTVEKGIYQT were ignored), subdominant in D1 (alongside SIIAYTMSL, while KIADYNYKL, RLQSLQTYV, and FTVEKGIYQT were ignored and the dominant response focused on HLA-A*01:01 LTDEMIAQY and HLA-B*56:01 IPIGAGICA), and unrecognized in D4, where none of the six eluted HLA-A*02:01 peptides elicited a detectable T cell response. Several mechanisms can account for this repertoire-driven selection: stochastic V(D)J recombination and thymic selection, which generate largely private naive TCR repertoires even in monozygotic twins^65,66^ and shape naive precursor frequencies^17–20^; competition among T cell clones for access to antigen on APCs^67–69^; and heterologous immunity from pre-existing cross-reactive memory T cells^21,22,70–72^. Together with our demonstration of divergent T cell selection from identical immunopeptidomes, these mechanisms explain why population-wide screens in SARS-CoV-2 cohorts find that most naturally presented epitopes are recognized in only a fraction of individuals carrying the restricting HLA allele^25,73^.

Finally, we complemented the cloning of in vitro-restimulated memory T cells with direct ex vivo isolation of recently activated CD38⁺HLA-DR⁺CD8⁺ T cells six days after booster vaccination, combining single-cell TCR sequencing with orthotopic TCR replacement. This established that the strict focusing onto two or three epitopes per donor, as well as the clonal size distribution and polyclonality of the response, is an intrinsic property of the in vivo recall response rather than an artifact of in vitro restimulation. Furthermore, mapping the fine specificity of multiple clonotypes targeting IPIGAGICA, YLQPRTFLL, or KIADYNYKL with alanine-substituted and variant peptides revealed that each dominant response comprises a polyclonal set of TCRs with distinct residue requirements. While point mutations within immunodominant epitopes can abrogate recognition by individual TCRs^41,42^, bulk CD8^+^ T cell reactivity to Spike in vaccinated individuals remains largely preserved across variants^74,75^; our clonal analysis reconciles these findings by showing that substitutions such as K417N and K417T in KIADYNYKL abolish recognition by one clonotype while leaving other clonotypes specific for the same peptide–HLA complex fully reactive. Some limitations of our approach should be noted: because we examined five donors at a single time point of their immunization history, we have not addressed longitudinal changes in clonal hierarchies within the same individual due to selective clonal expansion or contraction over time, and steady-state Spike expression in B-LCLs does not capture antigen expression kinetics or peptide–HLA dissociation rates at the cell surface. Finally, mass spectrometry-based immunopeptidomics does not sample the presented repertoire exhaustively: peptides with unfavorable physicochemical properties, or those presented at low copy number, may fall below the limit of detection.

Collectively, our findings demonstrate that CD8^+^ T cell immunodominance is governed by stringent intracellular processing followed by individualized selection by the host T cell repertoire, indicating that rational epitope discovery and T cell vaccine design cannot rely on in silico binding predictions alone but must be grounded in the physically presented and post-translationally modified immunopeptidome.

**Extended Data Figure 1.**
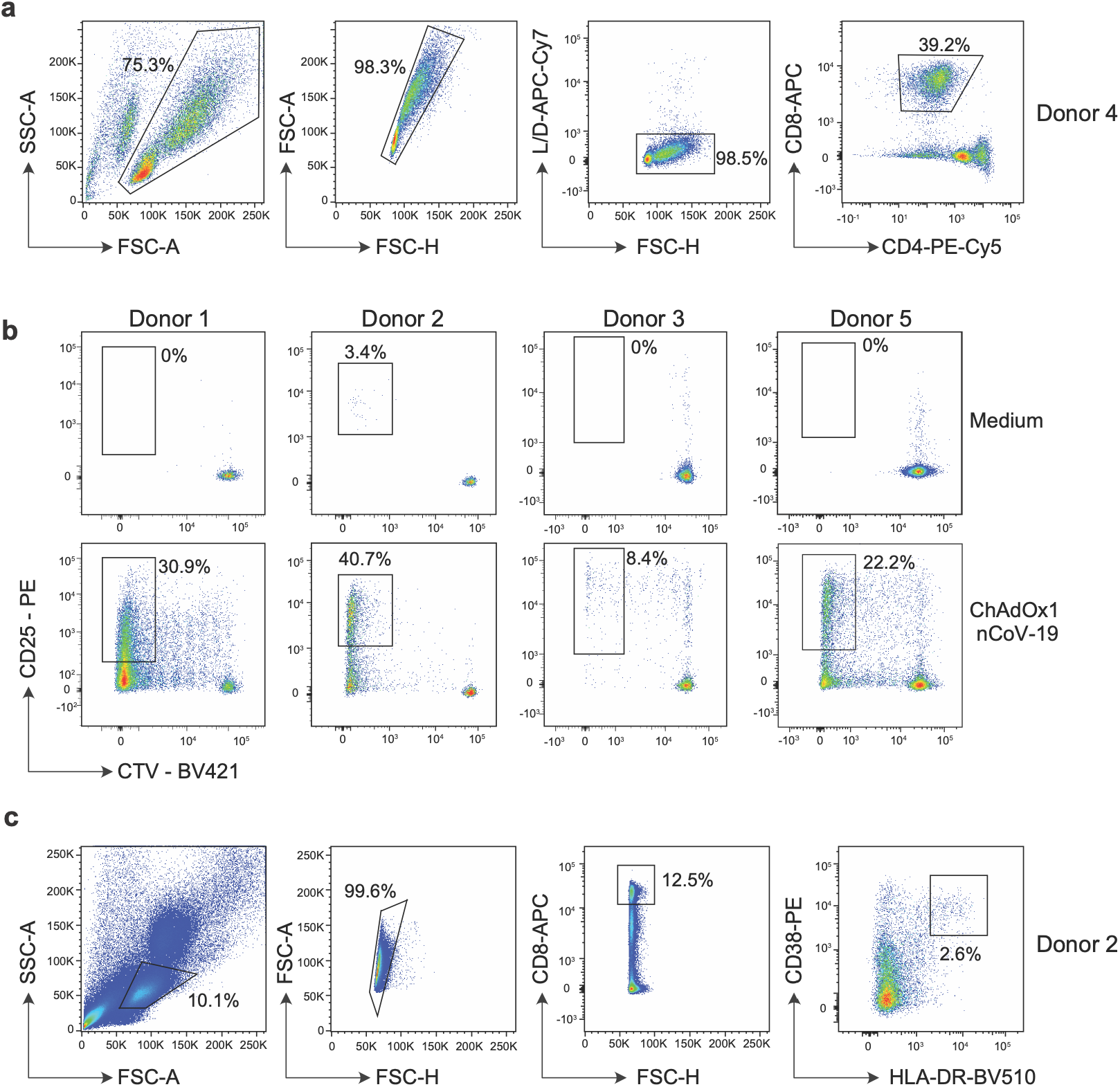
Sorting strategies. **a**, Representative flow cytometry plots of the CD8^+^ T cell sorting strategy applied to CTV-labeled PBMCs left untreated or stimulated for 7 days with ChAdOx1 nCoV-19 (shown for Donor 4). **b**, Percentage of proliferating CTV^lo^CD25^+^CD8^+^ T cells in Donors 1, 2, 3, and 5. **c**, Representative flow cytometry plots of the sorting strategy for recently activated HLA-DR^+^CD38^+^CD8^+^ T cells (shown for Donor 2).

**Extended Data Figure 2.**
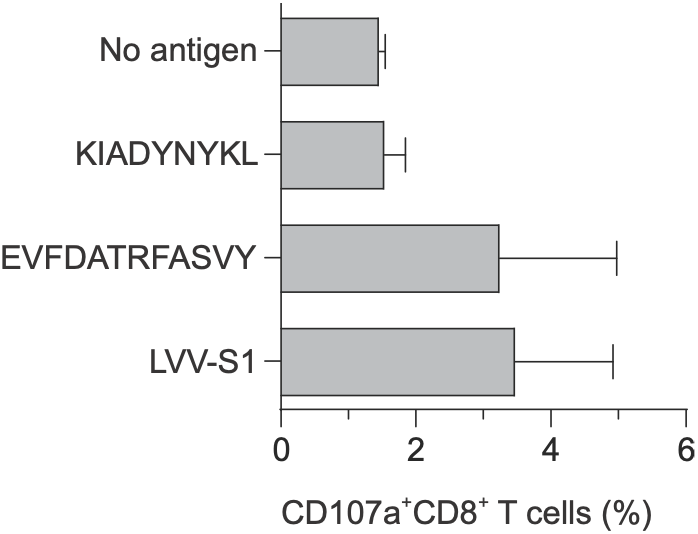
Polyclonal vaccine-reactive CD8^+^ T cells of Donor 5 fail to respond to KIADYNYKL. Polyclonal ChAdOx1 nCoV-19-reactive CD8^+^ T cells from three independent samples of Donor 5 were stimulated with peptide-pulsed autologous B-LCLs (KIADYNYKL or EVFDATRFASVY) or S1-transduced autologous B-LCLs (LVV-S1). CD107a^+^ expression on CD8^+^ T cells was measured; bars show mean ± s.d.

**Extended Data Figure 3.**
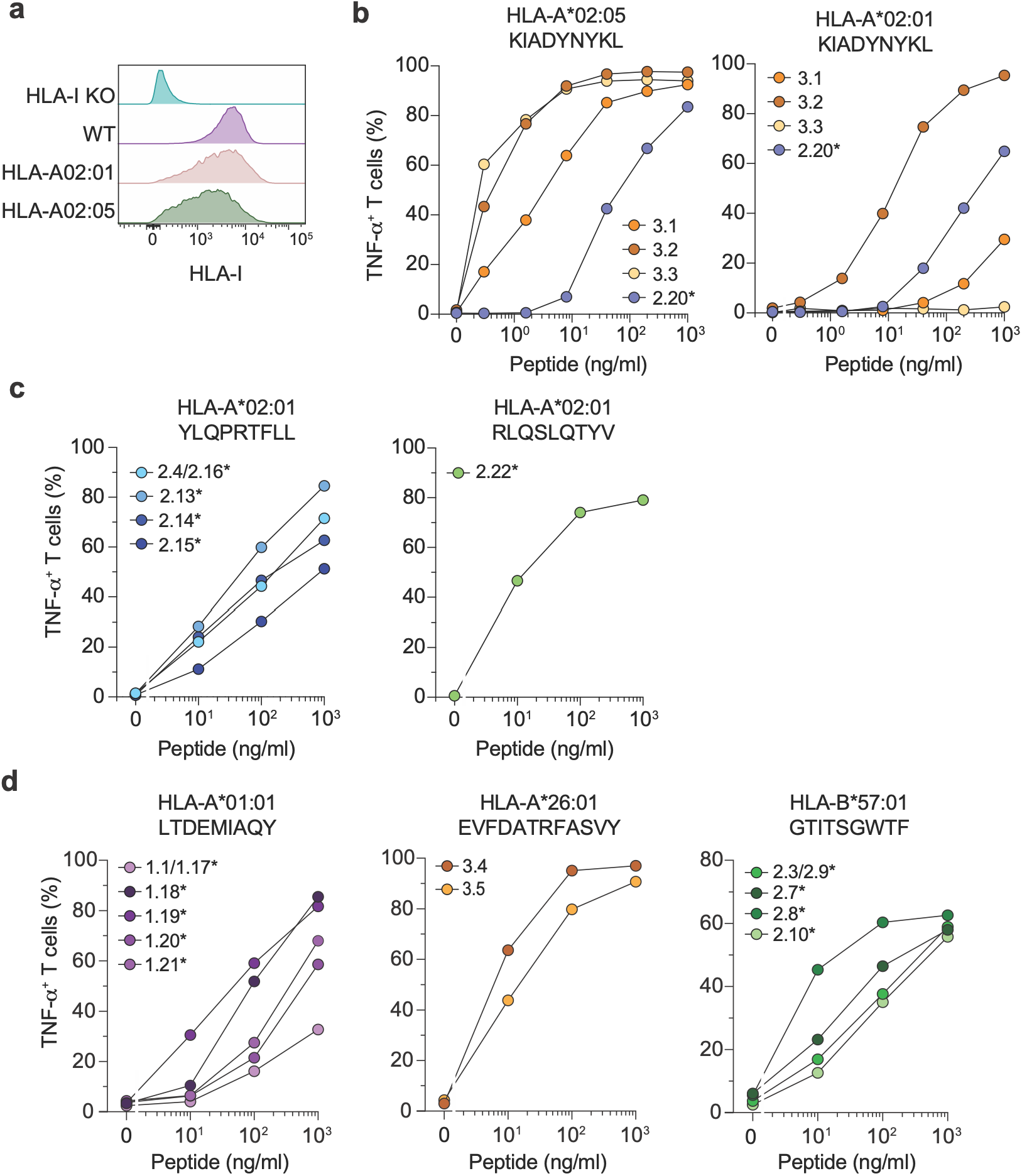
HLA class I restriction of Spike-specific CD8^+^ T cell clonotypes. **a**, HLA class I surface expression on wild-type (WT) and MHC class I knockout (HLA-I KO) B-LCLs untransduced or transduced with HLA-A*02:01 or HLA-A*02:05. **b**, TNF-α^+^ production by Donor 2 and Donor 3 KIADYNYKL-specific clonotypes stimulated with monoallelic HLA-A*02:05 or HLA-A*02:01 B-LCLs pulsed with titrated concentrations of KIADYNYKL. **c**, TNF-α^+^ response of Donor 2 clonotypes to monoallelic HLA-A*02:01 B-LCLs pulsed with titrated concentrations of YLQPRTFLL or RLQSLQTYV. **d**, TNF-α^+^ production by Donor 1, 2, and 3 clonotypes stimulated with allogeneic B-LCLs sharing a single restricting allele (HLA-A*01:01, HLA-A*26:01, or HLA-B*57:01) pulsed with titrated concentrations of LTDEMIAQY, EVFDATRFASVY, or GTITSGWTF. Asterisks denote clonotypes recovered among the ex vivo-isolated CD38⁺HLA-DR⁺ cells shown in Figure 4 and Extended Data Figure 7.

**Extended Data Figure 4.**
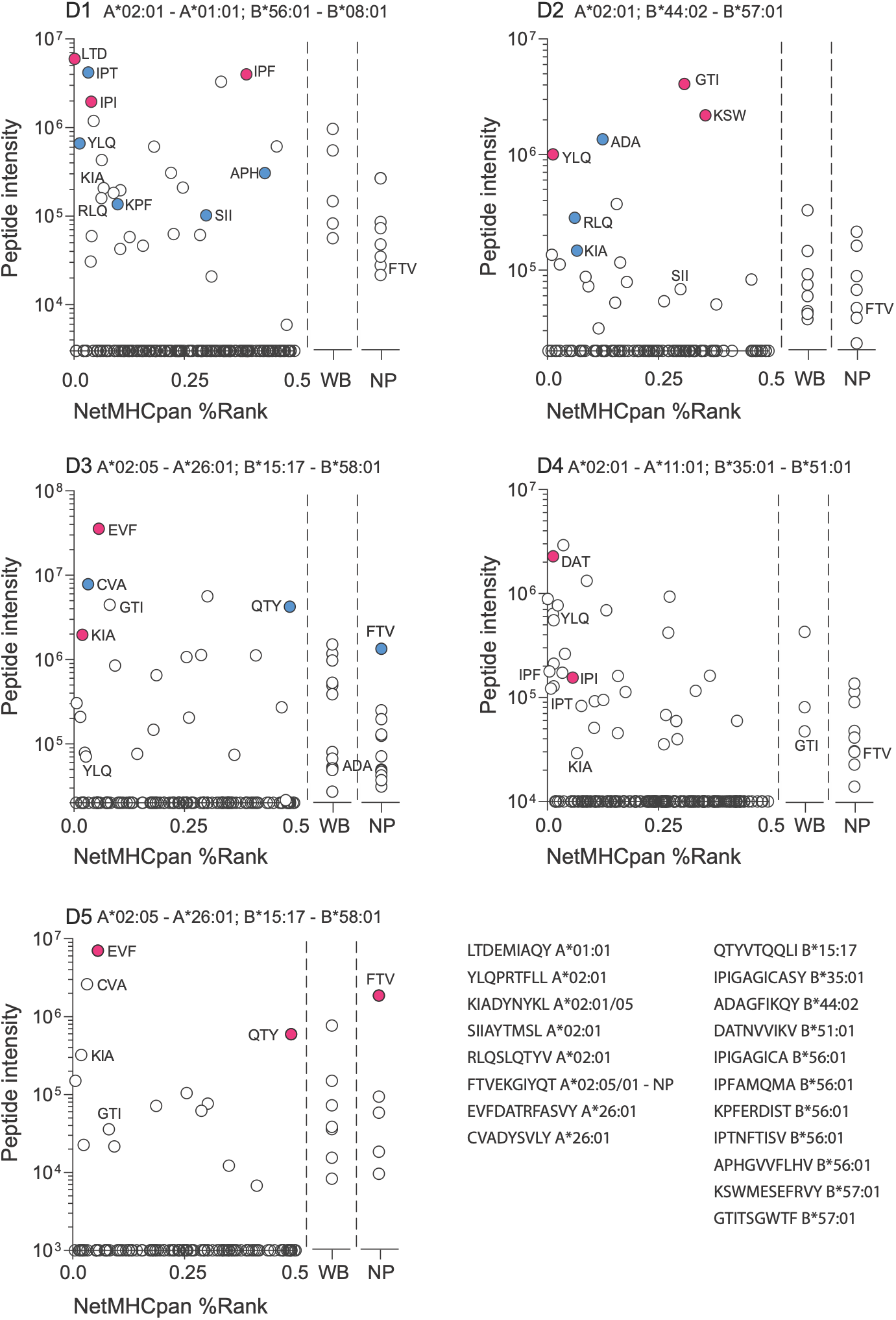
Distribution of immunodominant and subdominant peptides across the Spike immunopeptidome. LC-MS/MS-identified peptides from S1- and S2-transduced B-LCLs of the 5 donors, plotted by NetMHCpan-4.1 %Rank (x-axis) against peptide intensity (y-axis). Orange and blue filled symbols represent immunodominant and subdominant peptides recognized by T cells, respectively; open symbols indicate unrecognized eluted peptides and undetected predicted strong binders (%Rank < 0.5). Peptides are labeled by their three N-terminal residues (full sequences and restricting HLA alleles are listed at bottom right). WB, weak binders (%Rank 0.5–2); NP, non-predicted (%Rank > 2).

**Extended Data Figure 5.**
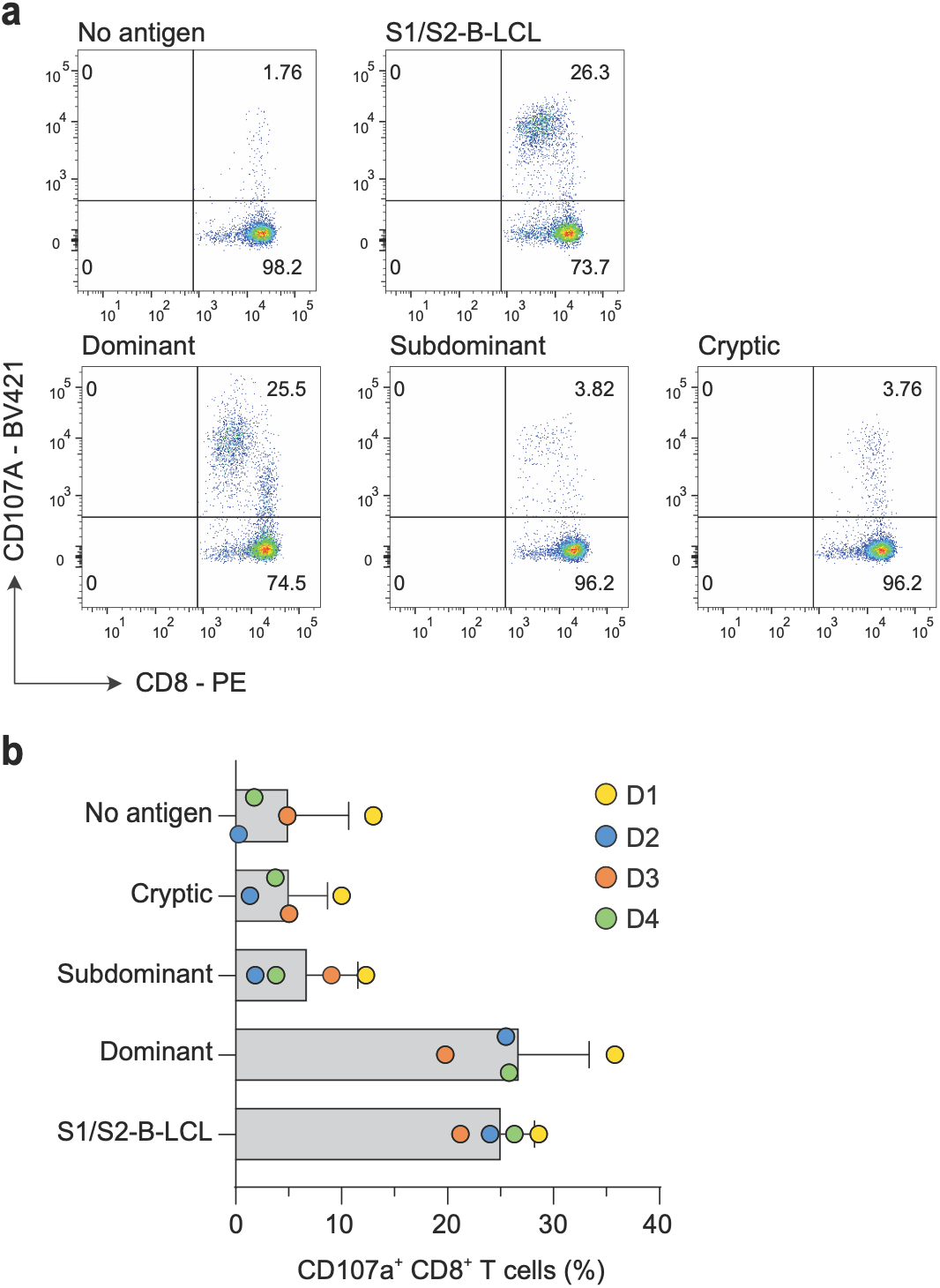
Secondary stimulation of polyclonal vaccine-reactive CD8^+^ T cells with dominant, subdominant, and cryptic peptide pools. **a**, Representative flow cytometry plots of CD107a^+^ expression on polyclonal ChAdOx1 nCoV-19-reactive CD8^+^ T cells from Donor 4 restimulated with S1/S2-transduced autologous B-LCLs (S1/S2-B-LCL) or autologous B-LCLs pulsed with dominant, subdominant, or cryptic peptide pools, or no antigen. **b**, Percentage of CD107a^+^CD8^+^ T cells across Donors 1 to 4; bars show mean ± s.d.

**Extended Data Figure 6.**
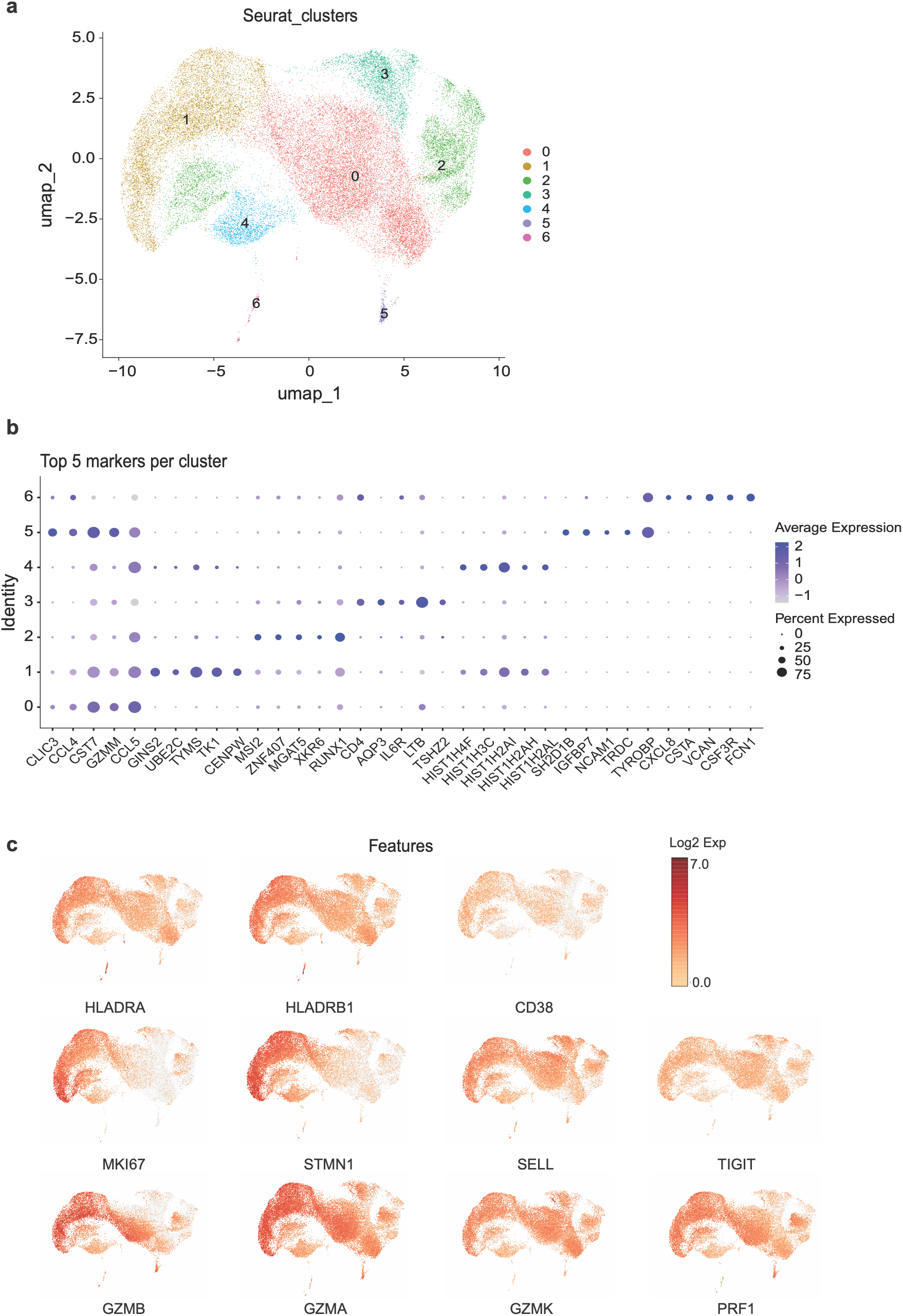
Gene expression of in vivo-activated CD8^+^ T cells of Donor 1. a, UMAP of single-cell RNA-sequencing data of in vivo-activated CD8^+^ T cells of Donor 1 showing seven clusters (0–6) identified using Seurat. Each dot represents an individual cell, colored according to its cluster assignment. **b**, Dot plot showing the top five marker genes for each of the seven clusters identified by Seurat. Dot size represents the percentage of cells expressing each gene within a cluster, while color indicates the scaled average gene expression. **c**, UMAP feature plots showing the expression of selected genes associated with antigen presentation (HLA-DRA and HLA-DRB1), activation (CD38), proliferation (MKI67 and STMN1), differentiation (SELL and TIGIT), and cytotoxicity (GZMB, GZMA, GZMK and PRF1). Color intensity represents log2 gene expression levels.

**Extended Data Figure 7.**
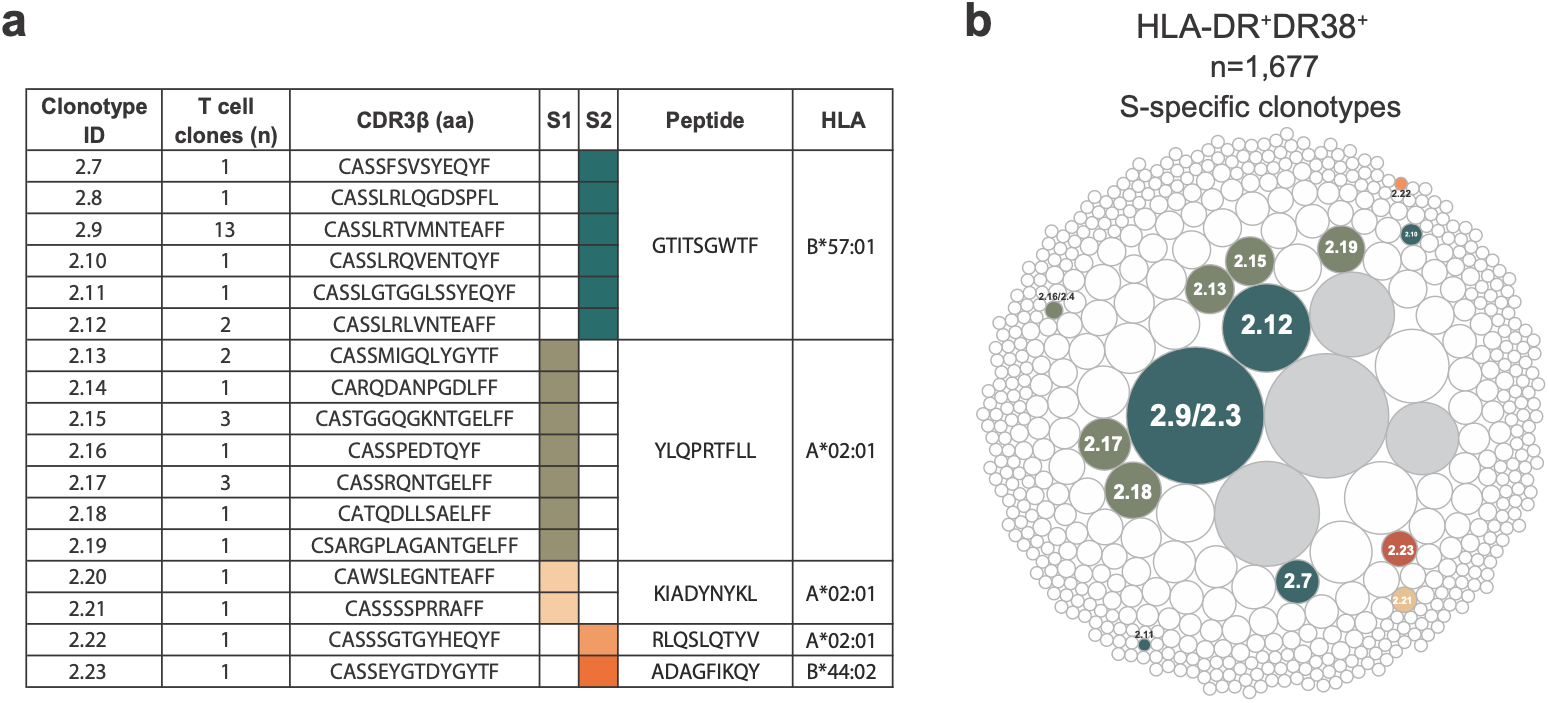
Immunodominance analyzed on in vivo-activated CD8^+^ T cells of Donor 2. **a**, Clonotypes and sister clones (*n*) recovered by limiting-dilution cloning of sorted HLA-DR^+^CD38^+^CD8^+^ T cells from Donor 2 on day 6 after vaccination, showing TCRβ CDR3 amino acid sequence, S1 and S2 Spike subdomain recognition (colored boxes), peptide specificity, and restricting HLA class I allele. Clonotypes 2.9 and 2.16 correspond to clonotypes 2.3 and 2.4 in Fig. 2e, respectively. **b**, Bubble plot depicting the clonal composition of the sorted HLA-DR^+^CD38^+^CD8^+^ population (n = 1,677 cells) obtained from single-cell sequencing. Each bubble represents one clonotype and its area the size of the clonal family; colored bubbles denote Spike-specific clonotypes colored by peptide specificity as in **a** (clonotype 2.9/2.3 is labeled). Gray bubbles indicate clonotypes that were not Spike-specific, two of which were tested by re-expressing paired TCRα and TCRβ sequences from the single-cell data via OTR.

**Extended Data Figure 8.**
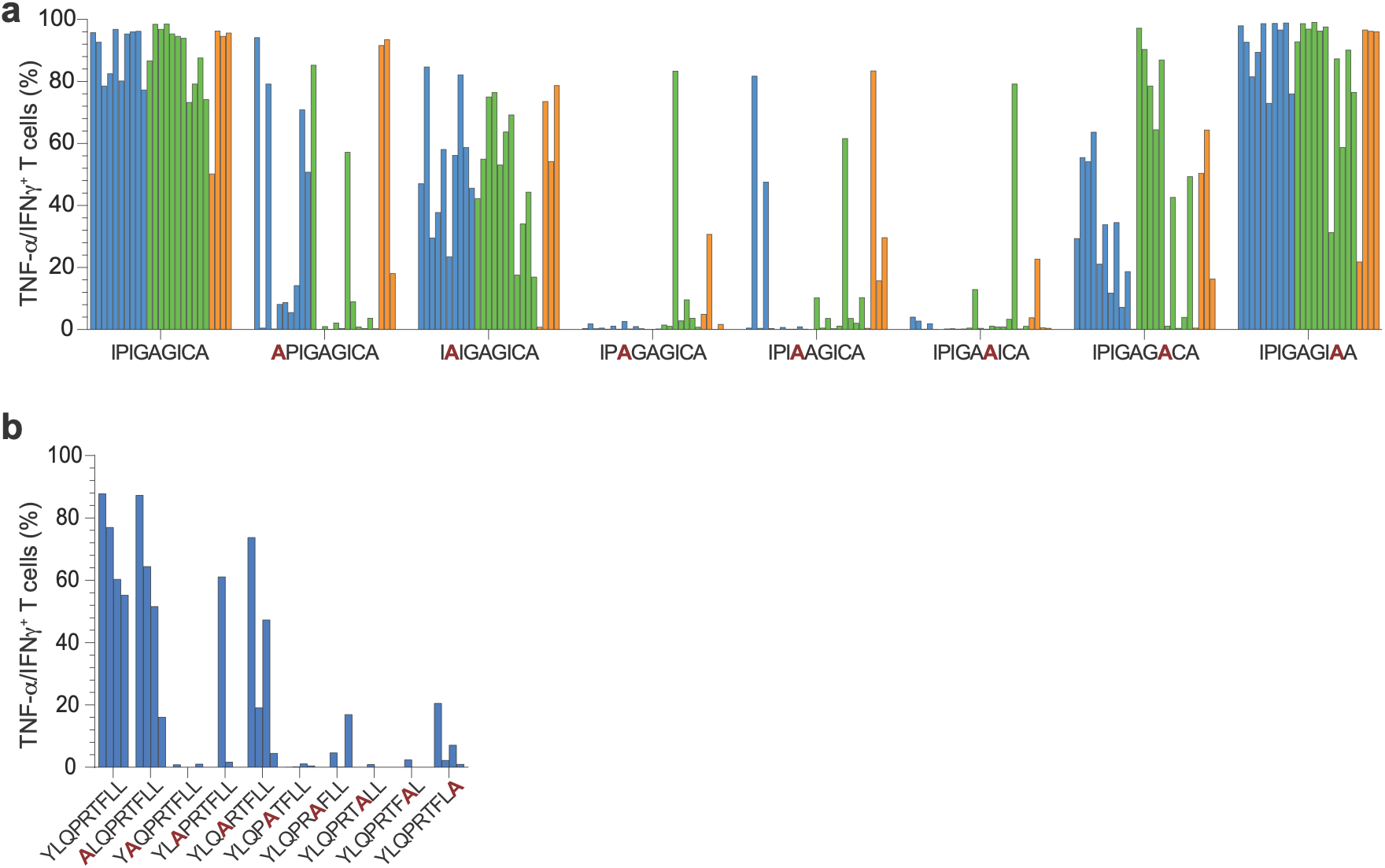
Fine specificity of IPIGAGICA- and YLQPRTFLL-specific clonotypes. Each residue of IPIGAGICA (except native alanine at positions 6 and 9) and YLQPRTFLL was sequentially substituted with an alanine (red). **a**, TNF-α^+^/IFN-γ^+^ response of 25 clonotypes from Donor 1 stimulated with autologous B-LCLs pulsed with alanine-substituted IPIGAGICA peptides. **b**, TNF-α^+^/IFN-γ^+^ response of 4 clonotypes from Donor 2 stimulated with autologous B-LCLs pulsed with alanine-substituted YLQPRTFLL peptides.

**Extended Data Figure 9.**
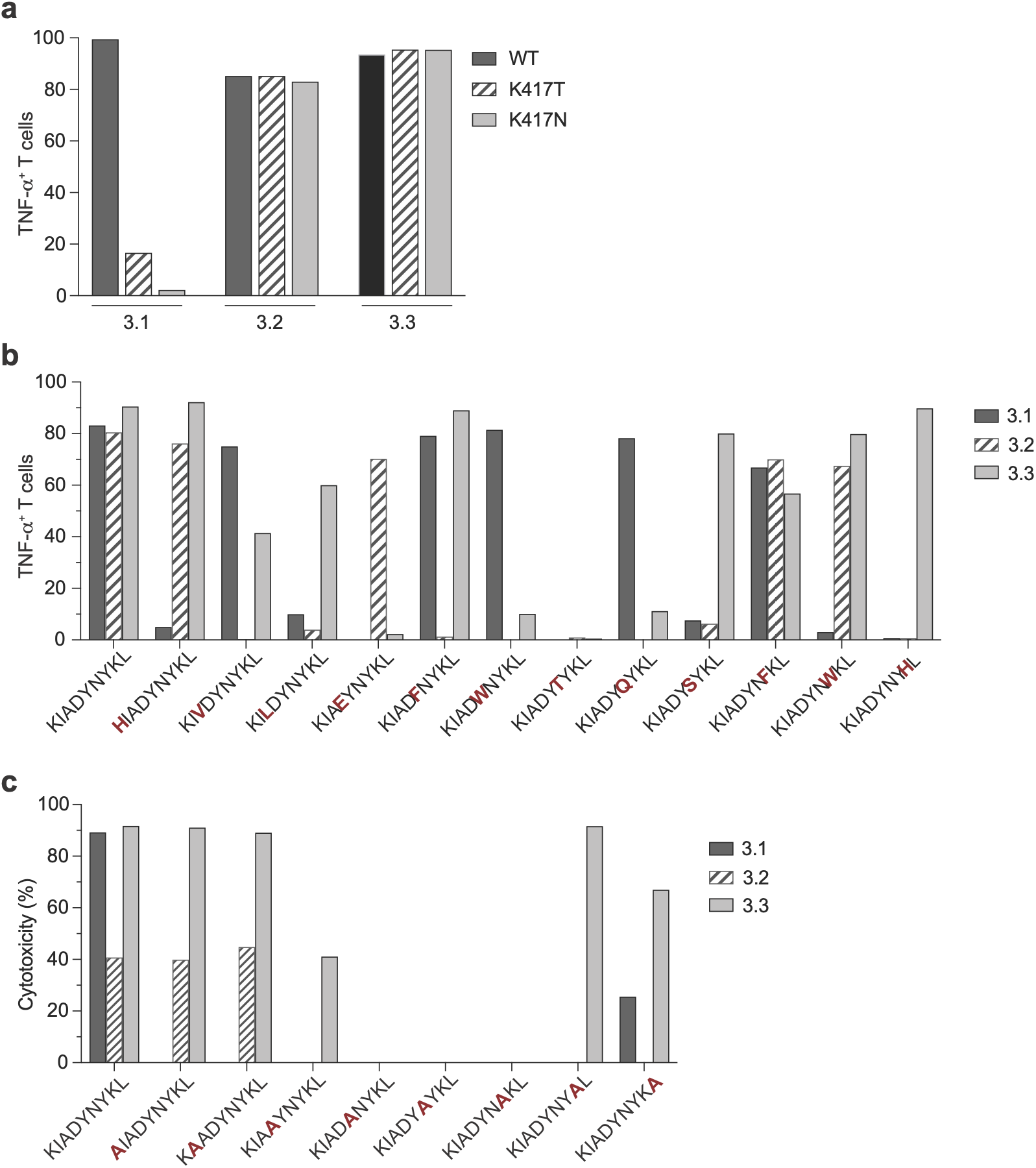
Fine specificity and variant recognition of Donor 3 KIADYNYKL-specific clonotypes. **a**, TNF-α^+^ response of Donor 3 KIADYNYKL-specific clonotypes (3.1, 3.2, and 3.3) to autologous B-LCLs pulsed with wild-type (WT) KIADYNYKL or the SARS-CoV-2 variant peptides carrying K417T or K417N substitutions. **b**, Each residue of the KIADYNYKL peptide was substituted with a conservative amino acid (red), and TNF-α^+^ production by clonotypes 3.1, 3.2, and 3.3 stimulated with autologous B-LCLs pulsed with the substituted peptides was assessed. **c**, Each residue of the KIADYNYKL peptide was sequentially substituted with alanine (red), except for the native alanine at position 3, and specific killing of peptide-pulsed autologous B-LCLs by clonotypes 3.1, 3.2, and 3.3 was measured.

**Extended Data Figure 10.**
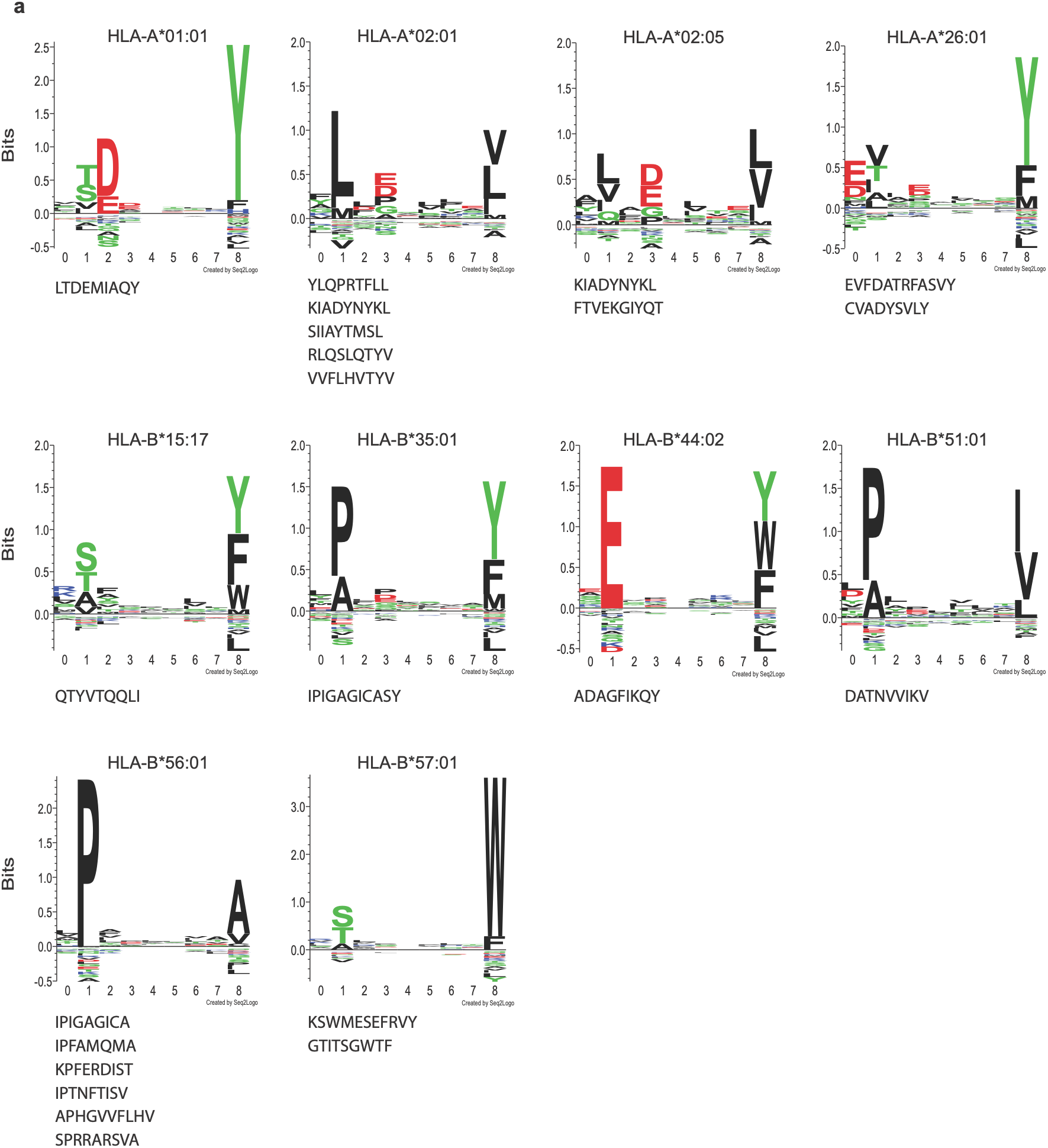
HLA class I binding motifs and mapped Spike peptides. **a**, Sequence logos of the binding motifs for HLA-A*01:01, A*02:01, A*02:05, A*26:01, B*15:17, B*35:01, B*44:02, B*51:01, B*56:01, and B*57:01, together with the immunodominant, subdominant, and cryptic Spike peptides identified across the 5 donors for each restricting allele.

## Supplementary Table Legends

**Supplementary Table 1. HLA class I genotypes of the five vaccinated donors.** High-resolution HLA-A, -B, and -C typing. Donors 3 and 5 are brothers and carry identical genotypes at all six loci; identity was confirmed by high-resolution typing and a negative mixed lymphocyte reaction. Donor 2 is homozygous at HLA-A and therefore carries five distinct HLA class I alleles; all other donors carry six.

**Supplementary Table 2. Peptides of SARS-CoV-2 Spike predicted to bind the donors’ HLA class I molecules.** Predicted binders were generated for the Wuhan-Hu-1 Spike sequence with NetMHCpan-4.1 over peptide lengths 8–12 and a threshold of %Rank < 0.5 (eluted-ligand mode), separately for each donor’s alleles. One sheet is given per genotype: Donors 3 and 5 share a genotype and therefore a single predicted set. Values are %Rank for each allele predicted to bind the peptide; blank cells indicate %Rank ≥ 0.5 for that allele. The sets comprise 173 (Donor 1), 115 (Donor 2), 121 (Donors 3 and 5), and 181 (Donor 4) unique peptides. C*07:01 and C*07:18 in Donors 3 and 5 return identical scores for all shared entries and are counted once. Peptides longer than 12 residues were outside the prediction window and are not represented. Provided as a separate spreadsheet.

**Supplementary Table 3. Spike-derived peptides identified by LC-MS/MS immunopeptidomics.** For each donor, peptides recovered from W6/32 immunoprecipitates of Spike-transduced B-LCLs, with start position, length, peptide intensity, NetMHCpan-4.1 %Rank, and assigned HLA restriction. Deamidated residues are indicated in the sequence. D3 was analyzed twice; both analyses are given. Provided as a separate spreadsheet.

**Supplementary Table 4. Cryptic peptides of SARS-CoV-2 Spike predicted to bind the donors’ HLA class I molecules**. Predicted strong or weak binding 9mer peptides were generated for the Wuhan-Hu-1 Spike sequence with NetMHCpan-4.1 and a set of peptides, non-presented in the immunopeptidomics data in Supplementary Table 3, were selected for each donor. For Donors 3 and 5 the same peptides were selected. The sets comprise 39 (Donor 1), 41 (Donor 2), 30 (Donors 3 and 5), and 41 (Donor 4) unique peptides. Provided as a separate spreadsheet.

**Supplementary Table 5. Conservation of identified Spike epitopes across SARS-CoV-2 variants.** Sequence alignment and amino acid substitutions within the identified Spike peptides across major SARS-CoV-2 lineages. Provided as a separate spreadsheet.

**Supplementary Table 6. Peptides of SARS-CoV-2 Spike predicted to bind the donors’ HLA class I molecules by MHCflurry 2.0.** Prediction of strong HLA class I binders among SARS-CoV-2 Spike-derived peptides including experimentally eluted peptides (red bold - dominant, black bold - subdominant) and cryptic peptides (orange bold), across donors’ HLA class I genotypes using the IEDB prediction tool incorporating antigen processing (MHCflurry 2.0). Provided as a separate spreadsheet.

## Methods

### Human blood sample processing and cell purification

Peripheral blood mononuclear cells (PBMCs) were isolated with Ficoll-Paque Plus (GE Healthcare) from the blood of 5 healthy donors vaccinated with at least three doses of the SARS-CoV-2 BNT162b2 (Pfizer-BioNTech) mRNA vaccine. B cells were isolated by positive selection using anti-CD19 magnetic microbeads (Miltenyi Biotec). The donors provided written informed consent for the use of blood samples, following approval by the Cantonal Ethical Committee of Canton Ticino, Switzerland (CE-TI-3428, 2018-02166).

### EBV-immortalized B cell line (B-LCL) generation and culture

B cells were seeded at 50 cells/well in a 384-well plate and immortalized with Epstein-Barr Virus (EBV)-containing supernatant in the presence of CpG 2006 (Eurofins Genomics) and irradiated allogeneic PBMCs, as previously described^76^. Established B-LCLs were cultured in RPMI 1640 medium supplemented with 2 mM glutamine, 1% (vol/vol) non-essential amino acids, 1% (vol/vol) sodium pyruvate, penicillin (50 U/ml), streptomycin (50 μg/ml) (all from Invitrogen) and 10% fetal bovine serum (FBS; Gibco).

### B-LCL transduction with SARS-CoV-2 Spike domains

B-LCLs from each donor were seeded at 5 × 10^5^ cells/well in a 24-well plate in complete RPMI medium (10% FBS) and transduced with lentiviral vectors (LVV) provided by VectorBuilder (Neu-Isenburg, Germany) encoding the S1 (RBD included) or S2 domains of the Spike protein. All LVV transductions were performed at a multiplicity of infection (MOI) of 5. The day after, the culture medium containing the viral particles was carefully removed and fresh medium was added. On day 4, LVV-transduced B-LCLs were washed 3 times with fresh medium. On days 5–7, LVV-transduced B-LCLs were sorted on a FACSAria III SORP (BD Biosciences) gating on the reporter gene Blue Fluorescent Protein (BV421) within the LVV.

### Knockout of MHC class I locus and LVV-transduction of HLA genes in B-LCLs

Knockout (KO) of the MHC class I locus was performed on Donor 1 B-LCLs using the CRISPR–Cas9 genome editing system. Three guide sequences (single guide RNA 1 (sgRNA1), 5′-AGCAGGAGGGGCCGGAGTAT-3′; sgRNA2, 5′-GGAGTGGCTCCGCAGATACC-3′; and sgRNA3, 5′-TCCGCAGATACCTGGAGAAC-3′) were designed with the online Synthego CRISPR design tool and synthesized by Synthego (Milan, Italy). MHC class I KO B-LCLs were stained with anti-HLA-ABC-FITC (clone W6/32, ImmunoTools, 21159033) and sorted as HLA-ABC negative. MHC class I KO B-LCLs were transduced with LVVs provided by VectorBuilder (Neu-Isenburg, Germany) encoding individual HLA class I alleles: HLA-A*02:01, HLA-A*02:05, HLA-B*35:01, and HLA-B*57:01. LVV transductions were performed as described above, and transduced cells were sorted by FACS as HLA-ABC^+^.

### Antigens and peptides

SARS-CoV-2 ChAdOx1 nCoV-19 (Oxford-AstraZeneca) was kindly provided by Prof. Andrea Gori (Unit of Infectious Diseases, Foundation IRCCS Ca’ Granda Ospedale Maggiore Policlinico, Milan). Synthetic 8–13-mer peptides spanning the SARS-CoV-2 Spike protein were produced as crude material on a small scale (2 mg) by Biosynth (Lelystad, The Netherlands) and reconstituted following manufacturer’s instructions.

### Cell culture, PBMC stimulation and T cell sorting

T cells were cultured in RPMI 1640 medium supplemented with 2 mM glutamine, 1% (vol/vol) non-essential amino acids, 1% (vol/vol) sodium pyruvate, penicillin (50 U/ml), streptomycin (50 µg/ml) (all from Invitrogen), and 5% human serum (HS; Swiss Red Cross) with the addition of IL-2 when indicated (500 IU/ml). Total PBMCs were labeled with CellTrace™ Violet (CTV; Thermo Fisher Scientific, C34557) in PBS for 10 min at 37 °C at a cell density of 5 × 10^6^ cells/ml. After 3 washing steps with complete RPMI medium (5% HS), CTV-labeled PBMCs were seeded at 2 × 10^5^ cells/well in a 96-well U-bottom plate in complete RPMI medium (5% HS) with SARS-CoV-2 ChAdOx1 nCoV-19 (Oxford-AstraZeneca) at MOI 10. At day 6, IL-2 was added at a final concentration of 50 IU/ml. At day 7, cells were stained at room temperature (RT) for 15 min with anti-CD4-FITC (clone OKT4, BD Biosciences, 566802) or anti-CD4-APC (clone 13B8.2, Beckman Coulter, IM2468), anti-CD8-APC (clone B9.11, Beckman Coulter, IM2469) or anti-CD8-FITC (clone B9.11, Beckman Coulter, A07756), anti-CD25-PE (clone M-A251, BD Biosciences, 555432) and LIVE/DEAD™ Fixable Near-IR (Thermo Fisher, L34980) in MACS buffer (MB; PBS, 5% FBS, 2 mM EDTA). Proliferating and activated CD8^+^ T cells were isolated by FACS as CTV^lo^CD25^+^CD8^+^, expanded in vitro in the presence of IL-2 (500 IU/ml), and cloned by limiting dilution. Recently activated CD8^+^ T cells were sorted from Donors 1 and 2 six days after SARS-CoV-2 BNT162b2 (Pfizer-BioNTech) booster vaccination: total PBMCs were stained at 4°C for 20 min with anti-CD8-APC (clone B9.11, Beckman Coulter, IM2469) or anti-CD8-FITC (clone B9.11, Beckman Coulter, A07756), anti-CD38-PE (clone T16, Beckman Coulter, IM1832U) and anti-HLA-DR-V500 (clone G46-6, BD Biosciences, 561224; acquired in the BV510 channel). CD8^+^CD38^+^HLA-DR^+^ T cells were isolated by FACS and cloned by limiting dilution.

### Degranulation CD107a assay

Polyclonal ChAdOx1 nCoV-19-reactive CD8^+^ T cells were restimulated with S1/S2-transduced autologous B-LCLs (S1/S2-B-LCL) or autologous B-LCLs pulsed with dominant, subdominant, cryptic peptide pools or single peptides, or no antigen, at a 1:1 ratio for 5 h at 37°C in complete RPMI medium (5% HS), in the presence of anti-CD107a-BV421 (clone H4A3; BD Biosciences, 562623) and GolgiStop containing monensin (BD Biosciences, 51-2092KZ). Cells were then washed once in PBS 1X and stained at 4°C for 20 min with LIVE/DEAD Fixable Near-IR (Thermo Fisher Scientific, L34980), and anti-CD8-PE (clone B9.11, Beckman Coulter, A07757) in MACS buffer (MB; PBS, 5% FBS, 2 mM EDTA). After two washes, cells were resuspended in MB buffer and acquired at FACS Canto II. The percentage of CD107a⁺ cells was determined among live CD8⁺ singlets.

### Orthotopic TCR replacement (OTR)

(1) *TCR DNA template design:* DNA templates were designed in silico following the template provided by Schober et al.^39^ and Moosmann et al.^77^ and synthesized by Twist Bioscience (Europe). (2) *Double-stranded DNA production:* Double-stranded DNA PCR products were used for electroporation and homology-directed repair. Plasmids containing the TCR DNA templates were amplified by PCR following the protocol provided by Moosmann et al.^77^ and PCR products were purified following manufacturer’s instructions (MinElute PCR Purification Kit, Qiagen, 28004). (3) *CRISPR–Cas9-mediated KO and knock-in (KI):* Enriched CD8^+^ T cells from buffy coats were activated for two days on a previously coated 24-well plate, 1 × 10^6^ cells/well, with anti-CD3 (3 µg/ml; BioLegend, 317302) and anti-CD28 (1 µg/ml; BioLegend, 302902), in complete RPMI medium supplemented with IL-2 (500 IU/ml), IL-7 (5 ng/ml; R&D Systems, BT-007.010) and IL-15 (5 ng/ml; R&D Systems, BT-015-010). After 48 h, activated CD8^+^ T cells were washed once in complete RPMI medium (5% HS). Washed CD8^+^ T cells were seeded in a 24-well plate and the DNA-sensing inhibitor RU.521 (4.82 µM; InvivoGen, inh-ru521) was added for 6 h until electroporation. After 6 h, CD8^+^ T cells were washed twice in PBS and electroporated (pulse code EH100) with TrueCut Cas9 Protein v2 (Thermo Scientific, A36498), 2 gRNAs (for α- and β-chains) and DNA templates in Nucleofector Solution (20 μl per 10^6^ T cells; Lonza, V4SP-3096) with a 4D-Nucleofector X unit (Lonza), following the protocol provided by Moosmann et al.^77^. After electroporation, T cells were cultured in complete RPMI without antibiotics supplemented with IL-2 (500 IU/ml). After 15 min, TSA (50 nM; AbMole, M1753) and M3814 (1 µM; Selleck Chemicals, S8586) inhibitors were added. After 19 h, electroporated T cells were washed and plated with complete RPMI medium supplemented with IL-2 (500 IU/ml). (4) *Sorting of hTCR KO mTCR^+^ CD8^+^ T cells:* Five days after electroporation, CD8^+^ T cells were stained for 15 min at RT with anti-human TCRαβ-APC (BioLegend, 306717, clone IP26), anti-mouse TCRβ-BV421 (BioLegend, 109229, clone H57-597), anti-CD8-BV786 (BD, 563823, clone RPA-T8), anti-CD4-BUV395 (BD, 563550, clone SK3) and LIVE/DEAD™ Fixable Near-IR (Thermo Fisher, L34976). CD8^+^hTCR^−^mTCR^+^ T cells were sorted.

### Isolation and characterization of CD8^+^ T cell clones

CD8^+^ T cell clones were isolated from CTV^lo^ or recently activated T cells by limiting dilution in a 384-well plate, 1 cell/well, using 1 μg/ml phytohemagglutinin (PHA; 2 mg/vial, R30852801, Thermo Fisher Diagnostics AG) and a mix of allogeneic irradiated PBMCs from 4 donors (2.5 × 10^4^ cells/well) in complete RPMI medium (5% HS) with IL-2 (500 IU/ml). Two weeks later, CD8^+^ T cell clones were picked and expanded. CD8^+^ T cell clone specificity and OTR CD8^+^ T cell specificity were determined by co-culture with S1- and S2-transduced autologous B-LCLs and autologous B-LCLs pre-pulsed for 3 h at 37 °C with 8–13-mer Spike peptides at a final concentration of 1 µg/ml in complete RPMI medium (5% HS) without IL-2. To determine HLA restriction, CD8^+^ T cell clones were co-cultured with MHC class I KO B-LCLs transduced with the HLA of interest or allogeneic B-LCLs matching a single donor’s HLA class I allele pre-pulsed for 3 h at 37°C with titrated synthetic peptides (starting at 1 µg/ml) in complete RPMI medium (5% HS) without IL-2. After 1 h of co-culture, Brefeldin A (B7651-5MG, Sigma-Aldrich) was added at a final concentration of 10 µg/ml. After overnight incubation, cells were stained for 15 min at 4°C in MB with anti-CD8-APC (clone B9.11, Beckman Coulter, IM2469) and LIVE/DEAD™ Fixable Near-IR (Thermo Fisher, L34980), followed by intracellular staining using the BD Cytofix/Cytoperm™ Fixation/Permeabilization Kit (554714) and anti-IFN-γ-FITC (clone B27, BioLegend, 506504) and anti-TNF-α-PE (clone MAb11, BD Biosciences, 554513). Stained cells were analyzed on a FACSCanto I/II to identify Spike-specific CD8^+^ T cells (IFN-γ^+^, TNF-α^+^ or IFN-γ^+^TNF-α^+^).

### Killing assay

Target autologous B-LCLs were stained with CFSE (Invitrogen™, C34570) at 0.5 µM in PBS for 10 min at 37°C at a cell density of 5 × 10^6^ cells/ml. After 3 washing steps with complete RPMI medium (5% HS), target cells were plated in co-culture with effector CD8^+^ T cell clones in 96-well U-bottom plates at a 1:1 effector-to-target ratio in the presence of titrated concentrations of KIADYNYKL peptide (starting concentration 1 µg/ml). After overnight incubation, cells were stained with LIVE/DEAD™ Fixable Near-IR (Invitrogen™, L10119) and acquired on a FACSCanto I/II at a fixed acquisition time. B-LCLs plated without effector cells were used as a control for 0% killing. Specific killing was calculated as:

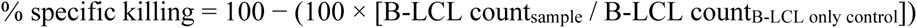

### Enzyme-linked immunosorbent assay (ELISA)

Supernatant from overnight co-culture of T cell clones and autologous B-LCLs pre-pulsed with synthetic peptides was recovered and IFN-γ release was quantified by ELISA using the BD OptEIA™ Human IFN-γ ELISA Set (BD Biosciences, 555142) following manufacturer instructions.

### Sequence analysis of TCR Vβ genes

Sequence analysis of rearranged TCR Vβ genes of T cell clones was performed as previously described^78^. Briefly, cDNA from individual T cell clones was obtained by reverse transcription of total RNA from 10^4^ cells per reaction. Rearranged TCR Vβ genes were PCR-amplified using a forward primer pool targeting Vβ genes and a reverse primer pairing to the C1–C2 β-chain constant region. Sequence amplification was assessed through agarose gel electrophoresis. Successfully amplified fragments were sequenced by the Sanger method, and TCR sequence annotation was carried out using the IMGT/V-QUEST algorithm (http://www.imgt.org/IMGT_vquest/).

### HLA typing and peptide–MHC-I binding predictions

HLA genotyping of the donors was performed at the Transplant Immunology Unit of the Foundation IRCCS Ca’ Granda Ospedale Maggiore Policlinico, Milan, Italy. Predicted binding values (%Rank, eluted-ligand mode) of all theoretical Spike-derived peptides (from 8-mer to 12-mer) to HLA class I alleles carried by each healthy donor were calculated using the NetMHCpan-4.1 server^3^ (https://services.healthtech.dtu.dk/services/NetMHCpan-4.1/).

### Purification of MHC-I-presented peptides

MHC-I complexes were purified from ∼10^8^ S1- and S2-transduced B-LCLs of each donor with a protocol adapted from Bassani-Sternberg et al.^33^ and Purcell et al.^34^. Briefly, B-LCLs were lysed with 0.25% sodium deoxycholate, 1% octyl-β-D-glucopyranoside (Sigma-Aldrich), 0.2 mM iodoacetamide, 1 mM EDTA, and Complete Protease Inhibitor Cocktail (Roche) in PBS at 4°C for 1 h. The lysates were cleared by 20-min centrifugation at 18,000*g* at 4°C, and MHC-I complexes were purified by immunoaffinity chromatography with the anti-MHC class I (HLA-A, HLA-B, HLA-C) W6/32 monoclonal antibody (BioXCell, BE0079) covalently bound to Protein A Sepharose beads (Thermo Fisher Scientific). The cleared lysates were loaded three times into the affinity columns at 4°C and subsequently washed twice at 4°C with 150 mM NaCl, 20 mM Tris-HCl, pH 8.0 (buffer A); washed twice with 400 mM NaCl, 20 mM Tris-HCl, pH 8.0; washed twice with buffer A; and finally washed twice with 20 mM Tris-HCl, pH 8.0. The MHC-I complexes were eluted at room temperature by addition of 300 µl of 0.1 M acetic acid, followed by five sequential elutions with 500 µl of 0.1 M acetic acid for each sample. Small aliquots of each eluted fraction were analyzed by 12% SDS-PAGE to evaluate yield and purity of MHC-I complexes. Sep-Pak tC18 (Waters) cartridges were used for further separation of peptides from MHC-I subunits. The cartridges were prewashed with 80% acetonitrile (AcN) in 0.5% formic acid, followed by 0.2% trifluoroacetic acid (TFA), and subsequently loaded three times with each fraction eluted from the immunoaffinity column. After loading, the cartridges were washed with 0.2% TFA, and the peptides were separated from the more hydrophobic MHC-I chains by elution with 30% AcN in 0.2% TFA.

### LC-MS/MS analysis

MHC-I peptides were resolved in 2% ACN, 0.5% acetic acid, 0.1% TFA and separated on a nanoElute2 HPLC system (Bruker) coupled via a nanoelectrospray source (Captive spray source, Bruker) to a timsTOF HT mass spectrometer (Bruker). To increase the depth of analysis, each sample was divided into three separate injections. Peptides were loaded in water/0.1% formic acid into a 75 µm inner diameter, 25 cm long column in-house packed with ReproSil-Pur C18-AQ 1.9 µm resin (Dr. Maisch HPLC GmbH) kept at 50°C in a column oven and eluted over a 90-min linear gradient of 2 to 35% ACN/0.1% formic acid at a 300 nL/min flow rate. Two data-dependent (DDA)-PASEF acquisition methods were used across the sample cohorts. Samples of Donor 2 and Donor 4, acquired before 09.2024, were analyzed using a previously adapted Thunder-DDA-PASEF method^79^. Three PASEF ramps with an accumulation and ramp time of 300 ms were employed to cover a m/z range from 100 to 1700 m/z and a mobility range from 0.65 to 1.72 Vs/cm2, for an estimated cycle time of 1.22 s. Collision energy was ramped linearly from 20 eV at 0.65 Vs/cm2 to 59 eV at 1.60 Vs/cm2. Signal intensity threshold was set at 1,000, while precursors were actively excluded for 0.4 min after reaching a target intensity of 20,000. Precursors up to charge 3 were selected for fragmentation and the Thunder polygon was employed to include single-charged precursors based on their position in the m/z-IM space. The high sensitivity detection mode for low sample amount was enabled. The remaining samples, acquired after 09.2024, were analyzed using an updated acquisition method released by Bruker, with five PASEF ramps with accumulation and ramp time of 166 ms covering a m/z range from 100 to 1700 m/z and a mobility range from 0.64 to 1.70 Vs/cm2, for an estimated cycle time of 1.03 s. Collision energy was set to 20 eV at 0.70 Vs/cm2, 30 eV at 1.06 Vs/cm2, 40 eV at 1.10 Vs/cm2, 40 eV at 1.34 Vs/cm2 and 70 eV at 1.68 Vs/cm2. Signal intensity threshold was set at 2,000, while precursors were actively excluded for 0.4 min after reaching a target intensity of 20,000. Precursors up to charge 3 were selected for fragmentation and an additional active precursor region filter was employed to include single-charged precursors based on their position in the m/z-IM space. The high sensitivity detection mode for low sample amount was enabled.

### LC-MS/MS data analysis

Raw data were analyzed using FragPipe 24.0 with a customized nonspecific-HLA workflow^80–81^. MSFragger 4.4.1 was employed to search MS/MS spectra against the Human, Bovine, SARS-CoV-2 and Epstein-Barr Virus (EBV) Uniprot databases (May 2024). Enzyme specificity was set to “nonspecific” with a minimum peptide length of 8 amino acids and a maximum of 17. N-terminal protein acetylation, methionine oxidation, cysteine cysteinylation and carbamidomethylation, N-terminal pyroglutamate from glutamine or glutamic acid, and asparagine deamidation were set as variable modifications, while no fixed modifications were selected. Precursor and fragment mass tolerance were kept at 20 ppm, and a false discovery rate (FDR) of 1% was required at the peptide level, while protein FDR was disabled. Peptide spectrum matches (PSMs) were rescored with MSBooster using deep learning prediction and validated with Percolator with a minimum probability threshold of 0.5. Label-free quantification was carried on with IonQuant 1.11.20.

### Single-cell sequencing and TCR repertoire analysis

Raw sequencing data were processed with the 10x Genomics Cell Ranger pipeline (version 7.2.0)^82^. cellranger mkfastq was used to demultiplex the libraries into FASTQ files, and cellranger multi was used to align reads to the human GRCh38 reference (refdata-cellranger-GRCh38-3.1.0) and to generate gene expression count matrices and paired TCR contig annotations. V(D)J contigs were assembled against the human V(D)J reference refdata-cellranger-vdj-GRCh38-alts-ensembl-4.0.0. Filtered feature–barcode matrices were analyzed in R with Seurat (v5)^83^. Cells were retained if they expressed more than 200 and fewer than 6,500 genes, had more than 1,000 UMIs and showed less than 20% mitochondrial content. Paired α/β TCR data were taken from the filtered_contig_annotations.csv files produced by cellranger multi (Donor 1: the two libraries aggregated; Donor 2: single library). Contigs were retained only if they were called as cells, flagged as high-confidence, full-length and productive, were assigned to the TRA or TRB chain and carried a valid CDR3 amino acid sequence. For each cell, the set of CDR3 sequences recovered per chain was retained, so that cells carrying two productive α or two productive β chains were kept rather than discarded. Clonotypes were defined within each sample by the β-chain CDR3 amino acid set, with the α chains observed in each clonotype carried along as annotation, and clonotype size was expressed as the number of cells and the corresponding frequency within the sample repertoire. Clonotypes were then matched to the experimentally characterized clones described above, using the β-chain sequence and, where an α chain was available for the reference clone, the α chain as well; only clonotypes matching on all available chains were considered validated. Repertoires were visualized as packed-circle plots, in which each circle represents one clonotype with an area proportional to its number of cells. Circle positions were computed once per sample with a progressive packing layout (packcircles^84^) (v0.3.6) and reused across all panels, so that the gate-specific panels of a sample are directly comparable. In each panel, only the clonotypes matching that gate were filled with their reference color and labeled with their cell count; all others were left unfilled. Three panels were produced for Donor 1 and one for Donor 2.

### Statistical analysis

Flow cytometric data were acquired using BD FACSDiva (v9.0) software and analyzed using FlowJo (v10.10.1). GraphPad Prism (v11) software was used to perform graphing and statistical analyses. Correlations between peptide intensities in Fig. 1c in D3 and D5 were assessed using Pearson’s correlation coefficient, with two-sided *P* values < 0.0001. Comparisons in Fig. 3a were made separately for each donor using ordinary one-way ANOVA followed by Tukey’s multiple-comparisons test (n = 2–3 independent biological replicates for D1, D3, and D4; n = 1 for D2 and D5; error bars show s.d.). Adjusted *P* values are indicated in the figure (\**P* < 0.05, \*\**P* < 0.01, \*\*\**P* < 0.001). Non-significant statistical results are not shown. No statistical methods were used to predetermine sample size.

## Data availability

All single cell GEX and TCR VDJ data generated in this study are available under ArrayExpress accession E-MTAB-17951. The authors declare that all data supporting the findings of this study are available within the article and its supplemental files or can be obtained from the corresponding authors upon reasonable request.

## Acknowledgements

We would like to thank Sandra Jovic and Federico Mele for technical assistance, Daria Manganaro and Silvia Mulazzani from the Genomic Unit of IEO for the sequencing of single cell data. This work was partially supported by grants from the European Research Council (no. 885539 ENGRAB to A.L.) and the Fondation Louis-Jeantet (to A.L.). F.S. and the Institute for Research in Biomedicine are supported by the Horten Health Foundation.

## Author contributions

C.A., A.L., F.S. designed the study and interpreted the data; C.A., C.T., C.D.G., T.B., M.C., D.J., B.M.F., L.B. performed experiments; E.M., M.P. provided computational analyses; A.L., F.S., L.B. provided overall supervision; A.L., F.S. acquired project funding; C.A., A.L., F.S., C.T. wrote the manuscript, with all authors contributing to the revision of the manuscript. The authors used AI models to assist with english language editing. All changes were reviewed and approved by the authors, who take full responsibility for the final manuscript.

