## Supplementary Tables 1-6 for "Autologous immunopeptidomics and target-agnostic T cell cloning resolve two checkpoints of CD8^+^ T cell immunodominance"

**Table S1. HLA class I genotypes of the five vaccinated donors.**

| Donor | HLA-A | HLA-B | HLA-C |
| --- | --- | --- | --- |
| **1** | A*02:01<br>A*01:01 | B*08:01<br>B*56:01 | C*07:01<br>C*01:02 |
| **2** | A*02:01<br>A*02:01 | B*44:02<br>B*57:01 | C*05:01<br>C*06:02 |
| **3 - 5** | A*02:05<br>A*26:01 | B*15:17<br>B*58:01 | C*07:01<br>C*07:18 |
| **4** | A*02:01<br>A*11:01 | B*35:01<br>B*51:01 | C*04:01<br>C*14:02 |

**Table S2-1. Peptides of SARS-CoV-2 Spike predicted to bind the donors’ HLA class I molecules (Donor 1).**

| Start | Peptide | Peptide length | HLA-A*01:01 | HLA-A*02:01 | HLA-B*08:01 | HLA-B*56:01 | HLA-C*01:02 | HLA-C*07:01 |
|---|---|---|---|---|---|---|---|---|
| 866 | TDEMIAQY | 8 | 0.1263 | | | | | |
| 362 | VADYSVLY | 8 | 0.1636 | | | | | |
| 506 | QPYRVVVL | 8 | | | 0.0662 | | | |
| 269 | YLQPRTFL | 8 | | | 0.0726 | | | |
| 821 | LLFNKVTL | 8 | | | 0.1236 | | | |
| 234 | NITRFQTL | 8 | | | 0.1485 | | | |
| 17 | NLTTRTQL | 8 | | | 0.2131 | | | |
| 526 | GPKKSTNL | 8 | | | 0.3471 | | | |
| 680 | SPRRARSV | 8 | | | 0.4236 | | | |
| 896 | IPFAMQMA | 8 | | | | 0.3908 | | |
| 1089 | FPREGVFV | 8 | | | | 0.421 | | |
| 1055 | SAPHGVVF | 8 | | | | | 0.1131 | |
| 216 | LPQGFSAL | 8 | | | | | 0.2923 | |
| 328 | RFPNITNL | 8 | | | | | 0.3657 | |
| 713 | AIPTNFTI | 8 | | | | | 0.3663 | |
| 77 | KRFDNPVL | 8 | | | | | | 0.1561 |
| 508 | YRVVVLSF | 8 | | | | | | 0.2046 |
| 865 | LTDEMIAQY | 9 | 0.0014 | | | | | |
| 604 | TSNQVAVLY | 9 | 0.0437 | | | | | 0.4173 |
| 258 | WTAGAAAYY | 9 | 0.0913 | | | | | |
| 652 | GAEHVNNSY | 9 | 0.1552 | | | | | |
| 361 | CVADYSVLY | 9 | 0.184 | | | | | |
| 733 | KTSVDCTMY | 9 | 0.1864 | | | | | |
| 196 | NIDGYFKIY | 9 | 0.2062 | | | | | |
| 30 | NSFTRGVYY | 9 | 0.218 | | | | | 0.2161 |
| 162 | SANNCTFEY | 9 | 0.2349 | | | | | |
| 1039 | RVDFCGKGY | 9 | 0.2687 | | | | | |
| 687 | VASQSIIAY | 9 | 0.3658 | | | | | 0.3113 |
| 152 | WMESEFRVY | 9 | 0.3821 | | | | | |
| 136 | CNDPFLGVY | 9 | 0.3936 | | | | | |
| 748 | ECSNLLLQY | 9 | 0.4823 | | | | | |
| 269 | YLQPRTFLL | 9 | | 0.0129 | 0.0193 | | 0.1247 | 0.1679 |
| 976 | VLNDILSRL | 9 | | 0.028 | | | 0.4747 | |
| 109 | TLDSKTQSL | 9 | | 0.0414 | 0.0379 | | 0.0961 | |
| 1000 | RLQSLQTYV | 9 | | 0.0622 | | | | |
| 417 | KIADYNYKL | 9 | | 0.0671 | | | | |
| 983 | RLDKVEAEV | 9 | | 0.0899 | | | | |
| 821 | LLFNKVTLA | 9 | | 0.1053 | | | | |
| 1048 | HLMSFPQSA | 9 | | 0.1085 | | | | |
| 1060 | VVFLHVTYV | 9 | | 0.1528 | | | | |
| 958 | ALNTLVKQL | 9 | | 0.2258 | | | | |
| 1185 | RLNEVAKNL | 9 | | 0.2303 | | | | |
| 1220 | FIAGLIAIV | 9 | | 0.2409 | | | | |
| 857 | GLTVLPPLL | 9 | | 0.2593 | | | | |
| 1192 | NLNESLIDL | 9 | | 0.2624 | | | | |
| 691 | SIIAYTMSL | 9 | | 0.2998 | 0.4478 | | 0.4163 | |
| 915 | VLYENQKLI | 9 | | 0.3975 | | | | |
| 233 | INITRFQTL | 9 | | | 0.0751 | | | |
| 1262 | EPVLKGVKL | 9 | | | 0.0751 | | | |
| 996 | LITGRLQSL | 9 | | | 0.1217 | | | |
| 505 | YQPYRVVVL | 9 | | | 0.1613 | | 0.0219 | 0.338 |
| 820 | DLLFNKVTL | 9 | | | 0.1864 | | | |
| 241 | LLALHRSYL | 9 | | | 0.2189 | | | |
| 1137 | VYDPLQPEL | 9 | | | 0.2421 | | 0.1832 | 0.0528 |
| 342 | FNATRFASV | 9 | | | 0.28 | | | |
| 554 | ESNKKFLPF | 9 | | | 0.2869 | | | |
| 453 | YRLFRKSNL | 9 | | | 0.3727 | | | 0.1331 |
| 533 | LVKNKCVNF | 9 | | | 0.4294 | | | |

| | | | | | | | | |
|---|---|---|---|---|---|---|---|---|
| 869 | MIAQYTSAL | 9 | | | 0.4438 | | 0.3334 | |
| 202 | KIYSKHTPI | 9 | | | 0.4579 | | | |
| 833 | FIKQYGDCL | 9 | | | 0.4595 | | | |
| 40 | DKVFRSSVL | 9 | | | 0.4908 | | | |
| 714 | IPTNFTISV | 9 | | | | 0.0325 | | |
| 664 | IPIGAGICA | 9 | | | | 0.0391 | | |
| 1089 | FPREGVFVS | 9 | | | | 0.0398 | | |
| 1052 | FPQSAPHGV | 9 | | | | 0.0608 | | |
| 680 | SPRRARSVA | 9 | | | | 0.0923 | | |
| 462 | KPFERDIST | 9 | | | | 0.0991 | | |
| 336 | CPFGEVFNA | 9 | | | | 0.1435 | | |
| 38 | YPDKVFRSS | 9 | | | | 0.1693 | | |
| 506 | QPYRVVVLS | 9 | | | | 0.1985 | | |
| 1014 | RAAEIRASA | 9 | | | | 0.2876 | | |
| 630 | TPTWRVYST | 9 | | | | 0.3158 | | |
| 727 | LPVSMTKTS | 9 | | | | 0.3424 | | |
| 8 | LPLVSSQCV | 9 | | | | 0.3518 | | |
| 411 | APGQTGKIA | 9 | | | | 0.4286 | | |
| 896 | IPFAMQMAY | 9 | | | | 0.4429 | | |
| 1055 | SAPHGVVFL | 9 | | | | | 0.0052 | |
| 382 | VSPTKLNDL | 9 | | | | | 0.0274 | |
| 215 | DLPQGFSAL | 9 | | | | | 0.0629 | |
| 525 | CGPKKSTNL | 9 | | | | | 0.1141 | |
| 410 | IAPGQTGKI | 9 | | | | | 0.1264 | |
| 951 | VVNQNAQAL | 9 | | | | | 0.2201 | |
| 679 | NSPRRARSV | 9 | | | | | 0.2382 | |
| 1067 | YVPAQEKNF | 9 | | | | | 0.2492 | |
| 937 | SLSSTASAL | 9 | | | | | 0.3508 | |
| 204 | YSKHTPINL | 9 | | | | | 0.3895 | 0.4061 |
| 433 | VIAWNSNNL | 9 | | | | | 0.4393 | |
| 24 | LPPAYTNSF | 9 | | | | | 0.4783 | |
| 870 | IAQYTSALL | 9 | | | | | 0.488 | |
| 327 | VRFPNITNL | 9 | | | | | | 0.0049 |
| 236 | TRFQTLLAL | 9 | | | | | | 0.0225 |
| 20 | TRTQLPPAY | 9 | | | | | | 0.0523 |
| 576 | VRDPQTLEI | 9 | | | | | | 0.0526 |
| 999 | GRLQSLQTY | 9 | | | | | | 0.0593 |
| 318 | FRVQPTESI | 9 | | | | | | 0.0993 |
| 402 | IRGDEVRQI | 9 | | | | | | 0.1257 |
| 456 | FRKSNLKPF | 9 | | | | | | 0.1726 |
| 345 | TRFASVYAW | 9 | | | | | | 0.1854 |
| 789 | YKTPPIKDF | 9 | | | | | | 0.1954 |
| 557 | KKFLPFQQF | 9 | | | | | | 0.2366 |
| 1054 | QSAPHGVVF | 9 | | | | | | 0.338 |
| 448 | NYNYLYRLF | 9 | | | | | | 0.3892 |
| 814 | KRSFIEDLL | 9 | | | | | | 0.3935 |
| 635 | VYSTGSNVF | 9 | | | | | | 0.4135 |
| 684 | ARSVASQSI | 9 | | | | | | 0.4414 |
| 781 | VFAQVKQIY | 9 | | | | | | 0.4508 |
| 1087 | AHFPREGVF | 9 | | | | | | 0.4695 |
| 1208 | QYIKWPWYI | 9 | | | | | | 0.4866 |
| 864 | LLTDEMIAQY | 10 | 0.0225 | | | | | |
| 828 | LADAGFIKQY | 10 | 0.0798 | | | | | |
| 1197 | LIDLQELGKY | 10 | 0.1049 | | | | | |
| 603 | NTSNQVAVLY | 10 | 0.1315 | | | | | |
| 440 | NLDSKVGGNY | 10 | 0.1564 | | | | | |
| 161 | SSANNCTFEY | 10 | 0.1587 | | | | | |
| 28 | YTNSFTRGVY | 10 | 0.173 | | | | | |
| 865 | LTDEMIAQYT | 10 | 0.2392 | | | | | |
| 651 | IGAEHVNNSY | 10 | 0.3075 | | | | | |
| 1146 | DSFKEELDKY | 10 | 0.3117 | | | | | |

| | | | | | | | | |
|---|---|---|---|---|---|---|---|---|
| 414 | QTGKIADYNY | 10 | 0.3544 | | | | | |
| 135 | FCNDPFLGVY | 10 | 0.3813 | | | | | |
| 136 | CNDPFLGVYY | 10 | 0.3849 | | | | | |
| 732 | TKTSVDCTMY | 10 | 0.3917 | | | | | |
| 257 | GWTAGAAAYY | 10 | 0.4374 | | | | | |
| 499 | PTNGVGYQPY | 10 | 0.4575 | | | | | |
| 360 | NCVADYSVLY | 10 | 0.4683 | | | | | |
| 424 | KLPDDFTGCV | 10 | | 0.3198 | | | | |
| 386 | KLNDLCFTNV | 10 | | 0.3539 | | | | |
| 515 | FELLHAPATV | 10 | | 0.3775 | | | | |
| 1047 | YHLMSFPQSA | 10 | | 0.4737 | | | | |
| 84 | LPFNDGVYFA | 10 | | | | 0.1116 | | |
| 1052 | FPQSAPHGVV | 10 | | | | 0.1708 | | |
| 727 | LPVSMTKTSV | 10 | | | | 0.2653 | | |
| 38 | YPDKVFRSSV | 10 | | | | 0.3223 | | |
| 335 | LCPFGEVFNA | 10 | | | | 0.3954 | | |
| 1056 | APHGVVFLHV | 10 | | | | 0.4329 | | |
| 588 | TPCSFGGVSV | 10 | | | | 0.4672 | | |
| 214 | RDLPQGFSAL | 10 | | | | | 0.1238 | |
| 860 | VLPPLLTDEM | 10 | | | | | 0.2206 | |
| 23 | QLPPAYTNSF | 10 | | | | | 0.2885 | |
| 1054 | QSAPHGVVFL | 10 | | | | | 0.3777 | |
| 524 | VCGPKKSTNL | 10 | | | | | 0.4999 | |
| 77 | KRFDNPVLPF | 10 | | | | | | 0.0534 |
| 576 | VRDPQTLEIL | 10 | | | | | | 0.3445 |
| 326 | IVRFPNITNL | 10 | | | | | | 0.3553 |
| 746 | STECSNLLLQY | 11 | 0.0444 | | | | | |
| 28 | YTNSFTRGVYY | 11 | 0.1159 | | | | | |
| 863 | PLLTDEMIAQY | 11 | 0.1423 | | | | | |
| 160 | YSSANNCTFEY | 11 | 0.178 | | | | | |
| 256 | SGWTAGAAAYY | 11 | 0.3001 | | | | | |
| 697 | MSLGAENSVAY | 11 | 0.3308 | | | | | |
| 269 | YLQPRTFLLKY | 11 | 0.3398 | | | | | |
| 370 | NSASFSTFKCY | 11 | 0.3401 | | | | | |
| 602 | TNTSNQVAVLY | 11 | 0.4325 | | | | | |
| 650 | LIGAEHVNNSY | 11 | 0.4488 | | | | | |
| 359 | SNCVADYSVLY | 11 | 0.4655 | | | | | |
| 827 | TLADAGFIKQY | 11 | 0.4854 | | | | | |
| 610 | VLYQDVNCTEV | 11 | | 0.2899 | | | | |
| 38 | YPDKVFRSSVL | 11 | | | 0.4446 | | | |
| 1068 | VPAQEKNFTTA | 11 | | | | 0.1815 | | |
| 560 | LPFQQFGRDIA | 11 | | | | 0.3227 | | |
| 250 | TPGDSSSGWTA | 11 | | | | 0.4764 | | |
| 213 | VRDLPQGFSAL | 11 | | | | | 0.1845 | |
| 523 | TVCGPKKSTNL | 11 | | | | | 0.4915 | |
| 325 | SIVRFPNITNL | 11 | | | | | | 0.3024 |
| 440 | NLDSKVGGNYNY | 12 | 0.2313 | | | | | |
| 1144 | ELDSFKEELDKY | 12 | 0.2337 | | | | | |
| 862 | PPLLTDEMIAQY | 12 | 0.2435 | | | | | |
| 358 | ISNCVADYSVLY | 12 | 0.2826 | | | | | |
| 601 | GTNTSNQVAVLY | 12 | 0.2907 | | | | | |
| 625 | HADQLTPTWRVY | 12 | 0.3108 | | | | | |
| 255 | SSGWTAGAAAYY | 12 | 0.4036 | | | | | |
| 56 | LPFFSNVTWFHA | 12 | | | | 0.3943 | | |

**Table S2-2. Peptides of SARS-CoV-2 Spike predicted to bind the donors’ HLA class I molecules (Donor 2).**

| Start | Peptide | Peptide length | HLA-A*02:01 | HLA-B*44:02 | HLA-B*57:01 | HLA-C*05:01 | HLA-C*06:02 |
| --- | --- | --- | --- | --- | --- | --- | --- |
| 653 | AEHVNNSY | 8 | | 0.2479 | | | |
| 153 | MESEFRVY | 8 | | 0.3806 | | | |
| 626 | ADQLTPTW | 8 | | 0.4926 | | | |
| 97 | KSNIIRGW | 8 | | | 0.1292 | | |
| 418 | IADYNYKL | 8 | | | | 0.0548 | |
| 1138 | YDPLQPEL | 8 | | | | 0.1828 | |
| 569 | IADTTDAV | 8 | | | | 0.2962 | |
| 362 | VADYSVLY | 8 | | | | 0.4988 | |
| 77 | KRFDNPVL | 8 | | | | | 0.2037 |
| 508 | YRVVVLSF | 8 | | | | | 0.3292 |
| 904 | YRFNGIGV | 8 | | | | | 0.4841 |
| 269 | YLQPRTFLL | 9 | 0.0129 | | | 0.1818 | 0.1985 |
| 976 | VLNDILSRL | 9 | 0.028 | | | 0.3212 | |
| 109 | TLDSKTQSL | 9 | 0.0414 | | | 0.0092 | |
| 1000 | RLQSLQTYV | 9 | 0.0622 | | | | |
| 417 | KIADYNYKL | 9 | 0.0671 | | | 0.4184 | |
| 983 | RLDKVEAEV | 9 | 0.0899 | | | 0.0866 | |
| 821 | LLFNKVTLA | 9 | 0.1053 | | | | |
| 1048 | HLMSFPQSA | 9 | 0.1085 | | | | |
| 1060 | VVFLHVTYV | 9 | 0.1528 | | | | 0.4487 |
| 958 | ALNTLVKQL | 9 | 0.2258 | | | | |
| 1185 | RLNEVAKNL | 9 | 0.2303 | | | | |
| 1220 | FIAGLIAIV | 9 | 0.2409 | | | | |
| 857 | GLTVLPPLL | 9 | 0.2593 | | | | |
| 1192 | NLNESLIDL | 9 | 0.2624 | | | | |
| 691 | SIIAYTMSL | 9 | 0.2998 | | | | |
| 915 | VLYENQKLI | 9 | 0.3975 | | | | |
| 1201 | QELGKYEQY | 9 | | 0.0104 | | | |
| 989 | AEVQIDRLI | 9 | | 0.0745 | | | |
| 1206 | YEQYIKWPW | 9 | | 0.1104 | | | |
| 829 | ADAGFIKQY | 9 | | 0.1249 | | | |
| 339 | GEVFNATRF | 9 | | 0.129 | | | |
| 1016 | AEIRASANL | 9 | | 0.1568 | | | |
| 1181 | KEIDRLNEV | 9 | | 0.3461 | | | |
| 625 | HADQLTPTW | 9 | | | 0.0564 | 0.212 | |
| 815 | RSFIEDLLF | 9 | | | 0.1321 | | |
| 878 | LAGTITSGW | 9 | | | 0.1646 | | |
| 880 | GTITSGWTF | 9 | | | 0.3086 | | |
| 1054 | QSAPHGVVF | 9 | | | 0.3186 | | |
| 584 | ILDITPCSF | 9 | | | | 0.0739 | |
| 1137 | VYDPLQPEL | 9 | | | | 0.1113 | 0.3291 |
| 285 | ITDAVDCAL | 9 | | | | 0.1238 | |
| 612 | YQDVNCTEV | 9 | | | | 0.164 | |
| 1144 | ELDSFKEEL | 9 | | | | 0.2296 | |
| 865 | LTDEMIAQY | 9 | | | | 0.286 | |
| 51 | TQDLFLPFF | 9 | | | | 0.2917 | |
| 773 | EQDKNTQEV | 9 | | | | 0.331 | |
| 78 | RFDNPVLPF | 9 | | | | 0.3817 | |
| 841 | LGDIAARDL | 9 | | | | 0.4161 | |
| 576 | VRDPQTLEI | 9 | | | | 0.44 | 0.0772 |
| 723 | TTEILPVSM | 9 | | | | 0.4705 | |
| 327 | VRFPNITNL | 9 | | | | | 0.0023 |
| 402 | IRGDEVRQI | 9 | | | | | 0.0216 |
| 236 | TRFQTLLAL | 9 | | | | | 0.028 |
| 318 | FRVQPTESI | 9 | | | | | 0.0502 |
| 453 | YRLFRKSNL | 9 | | | | | 0.0803 |
| 456 | FRKSNLKPF | 9 | | | | | 0.1478 |
| 505 | YQPYRVVVL | 9 | | | | | 0.1487 |

| | | | | | | | |
|---|---|---|---|---|---|---|---|
| 789 | YKTPPIKDF | 9 | | | | | 0.16 |
| 20 | TRTQLPPAY | 9 | | | | | 0.1679 |
| 28 | YTNSFTRGV | 9 | | | | | 0.1955 |
| 684 | ARSVASQSI | 9 | | | | | 0.2056 |
| 205 | SKHTPINLV | 9 | | | | | 0.222 |
| 204 | YSKHTPINL | 9 | | | | | 0.2456 |
| 43 | FRSSVLHST | 9 | | | | | 0.2736 |
| 999 | GRLQSLQTY | 9 | | | | | 0.2831 |
| 1106 | QRNFYEPQI | 9 | | | | | 0.3042 |
| 894 | LQIPFAMQM | 9 | | | | | 0.3192 |
| 1055 | SAPHGVVFL | 9 | | | | | 0.3195 |
| 718 | FTISVTTEI | 9 | | | | | 0.321 |
| 345 | TRFASVYAW | 9 | | | | | 0.3269 |
| 557 | KKFLPFQQF | 9 | | | | | 0.3481 |
| 267 | VGYLQPRTF | 9 | | | | | 0.3693 |
| 30 | NSFTRGVYY | 9 | | | | | 0.3751 |
| 503 | VGYQPYRVV | 9 | | | | | 0.4602 |
| 1208 | QYIKWPWYI | 9 | | | | | 0.4618 |
| 424 | KLPDDFTGCV | 10 | 0.3198 | | | | |
| 386 | KLNDLCFTNV | 10 | 0.3539 | | | | |
| 515 | FELLHAPATV | 10 | 0.3775 | | | | |
| 1047 | YHLMSFPQSA | 10 | 0.4737 | | | | |
| 95 | TEKSNIIRGW | 10 | | 0.0183 | | | |
| 297 | SETKCTLKSF | 10 | | 0.0856 | | | |
| 747 | TECSNLLLQY | 10 | | 0.1798 | | | |
| 464 | FERDISTEIY | 10 | | 0.3325 | | | |
| 553 | TESNKKFLPF | 10 | | 0.3494 | | | |
| 779 | QEVFAQVKQI | 10 | | 0.4649 | | | |
| 344 | ATRFASVYAW | 10 | | | 0.093 | | |
| 624 | IHADQLTPTW | 10 | | | 0.2507 | | |
| 814 | KRSFIEDLLF | 10 | | | 0.3123 | | |
| 1093 | GVFVSNGTHW | 10 | | | 0.3968 | | |
| 97 | KSNIIRGWIF | 10 | | | 0.4601 | | |
| 1203 | LGKYEQYIKW | 10 | | | 0.4802 | | |
| 879 | AGTITSGWTF | 10 | | | 0.4925 | | |
| 108 | TTLDSKTQSL | 10 | | | | 0.2051 | |
| 1136 | TVYDPLQPEL | 10 | | | | 0.2099 | |
| 109 | TLDSKTQSLL | 10 | | | | 0.2177 | |
| 575 | AVRDPQTLEI | 10 | | | | 0.2315 | |
| 77 | KRFDNPVLPF | 10 | | | | | 0.1466 |
| 326 | IVRFPNITNL | 10 | | | | | 0.1746 |
| 610 | VLYQDVNCTEV | 11 | 0.2899 | | | | |
| 779 | QEVFAQVKQIY | 11 | | 0.0431 | | | |
| 917 | YENQKLIANQF | 11 | | 0.237 | | | |
| 772 | VEQDKNTQEVF | 11 | | 0.3113 | | | |
| 94 | STEKSNIIRGW | 11 | | | 0.1161 | | |
| 623 | AIHADQLTPTW | 11 | | | 0.3115 | | |
| 150 | KSWMESEFRVY | 11 | | | 0.3561 | | |
| 997 | ITGRLQSLQTY | 11 | | | 0.3736 | | |
| 572 | TTDAVRDPQTL | 11 | | | | 0.3102 | |
| 325 | SIVRFPNITNL | 11 | | | | | 0.2995 |
| 1201 | QELGKYEQYIKW | 12 | | 0.1268 | | | |
| 1091 | REGVFVSNGTHW | 12 | | 0.1533 | | | |
| 1261 | SEPVLKGVKLHY | 12 | | 0.3331 | | | |
| 622 | VAIHADQLTPTW | 12 | | | 0.1632 | | |
| 93 | ASTEKSNIIRGW | 12 | | | 0.2723 | | |
| 106 | FGTTLDSKTQSL | 12 | | | | 0.4693 | |

**Table S2-3. Peptides of SARS-CoV-2 Spike predicted to bind the donors’ HLA class I molecules (Donors 3, 5).**

| Start | Peptide | Peptide length | HLA-A*02:05 | HLA-A*26:01 | HLA-B*15:17 | HLA-B*58:01 | HLA-C*07:01 | HLA-C*07:18 |
|---|---|---|---|---|---|---|---|---|
| 340 | EVFNATRF | 8 | | 0.4654 | | | | |
| 97 | KSNIIRGW | 8 | | | | 0.2218 | | |
| 77 | KRFDNPVL | 8 | | | | | 0.1561 | 0.1561 |
| 508 | YRVVVLSF | 8 | | | | | 0.2046 | 0.2046 |
| 976 | VLNDILSRL | 9 | 0.0145 | | | | | |
| 417 | KIADYNYKL | 9 | 0.0191 | | | | | |
| 269 | YLQPRTFLL | 9 | 0.027 | | | | 0.1679 | 0.1679 |
| 1060 | VVFLHVTYV | 9 | 0.0765 | | | | | |
| 718 | FTISVTTEI | 9 | 0.0823 | 0.3092 | | | | |
| 1220 | FIAGLIAIV | 9 | 0.1191 | | | | | |
| 109 | TLDSKTQSL | 9 | 0.1255 | | | | | |
| 691 | SIIAYTMSL | 9 | 0.1539 | | | | | |
| 1004 | LQTYVTQQL | 9 | 0.1863 | | | | | |
| 777 | NTQEVFAQV | 9 | 0.2034 | | | | | |
| 958 | ALNTLVKQL | 9 | 0.2356 | | | | | |
| 1185 | RLNEVAKNL | 9 | 0.2472 | | | | | |
| 1048 | HLMSFPQSA | 9 | 0.2866 | | | | | |
| 869 | MIAQYTSAL | 9 | 0.2877 | | | | | |
| 821 | LLFNKVTLA | 9 | 0.2924 | | | | | |
| 505 | YQPYRVVVL | 9 | 0.3225 | | | | 0.338 | 0.338 |
| 894 | LQIPFAMQM | 9 | 0.3282 | | | | | |
| 1000 | RLQSLQTYV | 9 | 0.3492 | | | | | |
| 133 | FQFCNDPFL | 9 | 0.3495 | | | | | |
| 28 | YTNSFTRGV | 9 | 0.4163 | | | | | |
| 1181 | KEIDRLNEV | 9 | 0.4787 | | | | | |
| 612 | YQDVNCTEV | 9 | 0.4845 | | | | | |
| 634 | RVYSTGSNV | 9 | 0.4879 | | | | | |
| 192 | FVFKNIDGY | 9 | | 0.0192 | | | | |
| 258 | WTAGAAAYY | 9 | | 0.0246 | 0.3414 | | | |
| 361 | CVADYSVLY | 9 | | 0.0321 | | | | |
| 298 | ETKCTLKSF | 9 | | 0.1066 | | | | |
| 30 | NSFTRGVYY | 9 | | 0.1743 | 0.2718 | | 0.2161 | 0.2161 |
| 604 | TSNQVAVLY | 9 | | 0.2075 | 0.0456 | 0.2803 | 0.4173 | 0.4173 |
| 1095 | FVSNGTHWF | 9 | | 0.2159 | | | | |
| 865 | LTDEMIAQY | 9 | | 0.2251 | 0.2412 | | | |
| 780 | EVFAQVKQI | 9 | | 0.2379 | | | | |
| 748 | ECSNLLLQY | 9 | | 0.2601 | | | | |
| 710 | NSIAIPTNF | 9 | | 0.2925 | 0.3114 | 0.3846 | | |
| 50 | STQDLFLPF | 9 | | 0.2947 | 0.1797 | | | |
| 487 | NCYFPLQSY | 9 | | 0.3348 | | | | |
| 554 | ESNKKFLPF | 9 | | 0.3348 | | | | |
| 125 | NVVIKVCEF | 9 | | 0.349 | | | | |
| 687 | VASQSIIAY | 9 | | 0.3557 | 0.0739 | | 0.3113 | 0.3113 |
| 212 | LVRDLPQGF | 9 | | 0.3637 | 0.3599 | | | |
| 1054 | QSAPHGVVF | 9 | | 0.3891 | 0.0226 | 0.1616 | 0.338 | 0.338 |
| 366 | SVLYNSASF | 9 | | 0.4044 | | | | |
| 1059 | GVVFLHVTY | 9 | | 0.4711 | | | | |
| 962 | LVKQLSSNF | 9 | | 0.4982 | | | | |
| 815 | RSFIEDLLF | 9 | | | 0.0329 | 0.0643 | | |
| 880 | GTITSGWTF | 9 | | | 0.0808 | 0.2236 | | |
| 372 | ASFSTFKCY | 9 | | | 0.1312 | | | |
| 625 | HADQLTPTW | 9 | | | 0.1805 | 0.0062 | | |
| 733 | KTSVDCTMY | 9 | | | 0.3356 | | | |
| 204 | YSKHTPINL | 9 | | | 0.3669 | | 0.4061 | 0.4061 |
| 712 | IAIPTNFTI | 9 | | | 0.3687 | 0.3018 | | |
| 160 | YSSANNCTF | 9 | | | 0.376 | | | |
| 878 | LAGTITSGW | 9 | | | 0.4438 | 0.0928 | | |
| 1005 | QTYVTQQLI | 9 | | | 0.4883 | | | |
| 898 | FAMQMAYRF | 9 | | | | 0.4361 | | |
| 327 | VRFPNITNL | 9 | | | | | 0.0049 | 0.0049 |
| 236 | TRFQTLLAL | 9 | | | | | 0.0225 | 0.0225 |
| 20 | TRTQLPPAY | 9 | | | | | 0.0523 | 0.0523 |
| 576 | VRDPQTLEI | 9 | | | | | 0.0526 | 0.0526 |
| 1137 | VYDPLQPEL | 9 | | | | | 0.0528 | 0.0528 |
| 999 | GRLQSLQTY | 9 | | | | | 0.0593 | 0.0593 |

| | | | | | | | | |
|---|---|---|---|---|---|---|---|---|
| 318 | FRVQPTESI | 9 | | | | | 0.0993 | 0.0993 |
| 402 | IRGDEVRQI | 9 | | | | | 0.1257 | 0.1257 |
| 453 | YRLFRKSNL | 9 | | | | | 0.1331 | 0.1331 |
| 456 | FRKSNLKPF | 9 | | | | | 0.1726 | 0.1726 |
| 345 | TRFASVYAW | 9 | | | | | 0.1854 | 0.1854 |
| 789 | YKTPPIKDF | 9 | | | | | 0.1954 | 0.1954 |
| 557 | KKFLPFQQF | 9 | | | | | 0.2366 | 0.2366 |
| 448 | NYNYLYRLF | 9 | | | | | 0.3892 | 0.3892 |
| 814 | KRSFIEDLL | 9 | | | | | 0.3935 | 0.3935 |
| 635 | VYSTGSNVF | 9 | | | | | 0.4135 | 0.4135 |
| 684 | ARSVASQSI | 9 | | | | | 0.4414 | 0.4414 |
| 781 | VFAQVKQIY | 9 | | | | | 0.4508 | 0.4508 |
| 1087 | AHFPREGVF | 9 | | | | | 0.4695 | 0.4695 |
| 1208 | QYIKWPWYI | 9 | | | | | 0.4866 | 0.4866 |
| 1136 | TVYDPLQPEL | 10 | 0.1116 | | | | | |
| 975 | SVLNDILSRL | 10 | 0.2676 | | | | | |
| 424 | KLPDDFTGCV | 10 | 0.2948 | | | | | |
| 780 | EVFAQVKQIY | 10 | | 0.016 | | | | |
| 191 | EFVFKNIDGY | 10 | | 0.0541 | | | | |
| 686 | SVASQSIIAY | 10 | | 0.072 | | | | |
| 360 | NCVADYSVLY | 10 | | 0.0766 | | | | |
| 583 | EILDITPCSF | 10 | | 0.1799 | | | | |
| 603 | NTSNQVAVLY | 10 | | 0.1847 | | | | |
| 28 | YTNSFTRGVY | 10 | | 0.2472 | | | | |
| 442 | DSKVGGNYNY | 10 | | 0.3019 | | | | |
| 1146 | DSFKEELDKY | 10 | | 0.3396 | | | | |
| 634 | RVYSTGSNVF | 10 | | | 0.3121 | | | |
| 304 | KSFTVEKGIY | 10 | | | 0.4004 | | | |
| 1093 | GVFVSNGTHW | 10 | | | 0.4454 | 0.3887 | | |
| 814 | KRSFIEDLLF | 10 | | | 0.4459 | 0.2545 | | |
| 879 | AGTITSGWTF | 10 | | | 0.4817 | | | |
| 624 | IHADQLTPTW | 10 | | | | 0.1029 | | |
| 344 | ATRFASVYAW | 10 | | | | 0.2392 | | |
| 49 | HSTQDLFLPF | 10 | | | | 0.4091 | | |
| 249 | LTPGDSSSGW | 10 | | | | 0.4697 | | |
| 77 | KRFDNPVLPF | 10 | | | | | 0.0534 | 0.0534 |
| 576 | VRDPQTLEIL | 10 | | | | | 0.3445 | 0.3445 |
| 326 | IVRFPNITNL | 10 | | | | | 0.3553 | 0.3553 |
| 133 | FQFCNDPFLGV | 11 | 0.271 | | | | | |
| 1179 | IQKEIDRLNEV | 11 | 0.4841 | | | | | |
| 359 | SNCVADYSVLY | 11 | | 0.1782 | | | | |
| 256 | SGWTAGAAAYY | 11 | | 0.2645 | | | | |
| 28 | YTNSFTRGVYY | 11 | | 0.3562 | 0.348 | | | |
| 1196 | SLIDLQELGKY | 11 | | 0.4111 | | | | |
| 1128 | VVIGIVNNTVY | 11 | | 0.4888 | | | | |
| 997 | ITGRLQSLQTY | 11 | | | 0.2531 | | | |
| 685 | RSVASQSIIAY | 11 | | | 0.2561 | | | |
| 1065 | VTYVPAQEKNF | 11 | | | 0.3554 | | | |
| 158 | RVYSSANNCTF | 11 | | | 0.3629 | | | |
| 1052 | FPQSAPHGVVF | 11 | | | 0.487 | | | |
| 319 | RVQPTESIVRF | 11 | | | 0.4951 | | | |
| 623 | AIHADQLTPTW | 11 | | | | 0.1896 | | |
| 94 | STEKSNIIRGW | 11 | | | | 0.2272 | | |
| 325 | SIVRFPNITNL | 11 | | | | | 0.3024 | 0.3024 |
| 340 | EVFNATRFASVY | 12 | | 0.0563 | | | | |
| 622 | VAIHADQLTPTW | 12 | | | | 0.1431 | | |

**Table S2-4. Peptides of SARS-CoV-2 Spike predicted to bind the donors’ HLA class I molecules (Donor 4).**

| Start | Peptide | Peptide length | HLA-A*02:01 | HLA-A*11:01 | HLA-B*35:01 | HLA-B*51:01 | HLA-C*04:01 | HLA-C*14:02 |
|---|---|---|---|---|---|---|---|---|
| 84 | LPFNDGVY | 8 | | | 0.1713 | | | |
| 138 | DPFLGVYY | 8 | | | 0.327 | | | |
| 490 | FPLQSYGF | 8 | | | 0.3341 | | | |
| 1089 | FPREGVFV | 8 | | | | 0.0776 | | |
| 506 | QPYRVVVL | 8 | | | | 0.1185 | | |
| 1225 | IAIVMVTI | 8 | | | | 0.1336 | | |
| 705 | VAYSNNSI | 8 | | | | 0.175 | | |
| 902 | MAYRFNGI | 8 | | | | 0.2581 | | |
| 1138 | YDPLQPEL | 8 | | | | | 0.055 | |
| 418 | IADYNYKL | 8 | | | | | 0.1977 | |
| 79 | FDNPVLPF | 8 | | | | | 0.3851 | |
| 1137 | VYDPLQPE | 8 | | | | | 0.454 | |
| 36 | VYYPDKVF | 8 | | | | | | 0.0845 |
| 328 | RFPNITNL | 8 | | | | | | 0.2293 |
| 31 | SFTRGVYY | 8 | | | | | | 0.2334 |
| 185 | NFKNLREF | 8 | | | | | | 0.242 |
| 488 | CYFPLQSY | 8 | | | | | | 0.2438 |
| 558 | KFLPFQQF | 8 | | | | | | 0.2656 |
| 268 | GYLQPRTF | 8 | | | | | | 0.2894 |
| 854 | KFNGLTVL | 8 | | | | | | 0.3538 |
| 1088 | HFPREGVF | 8 | | | | | | 0.3602 |
| 237 | RFQTLLAL | 8 | | | | | | 0.3801 |
| 58 | FFSNVTWF | 8 | | | | | | 0.4213 |
| 887 | TFGAGAAL | 8 | | | | | | 0.4615 |
| 269 | YLQPRTFLL | 9 | 0.0129 | | | | 0.121 | |
| 976 | VLNDILSRL | 9 | 0.028 | | | | 0.2949 | |
| 109 | TLDSKTQSL | 9 | 0.0414 | | | | 0.0198 | |
| 1000 | RLQSLQTYV | 9 | 0.0622 | | | | | |
| 417 | KIADYNYKL | 9 | 0.0671 | | | | 0.5 | |
| 983 | RLDKVEAEV | 9 | 0.0899 | | | | 0.4702 | |
| 821 | LLFNKVTLA | 9 | 0.1053 | | | | | |
| 1048 | HLMSFPQSA | 9 | 0.1085 | | | | | |
| 1060 | VVFLHVTYV | 9 | 0.1528 | | | | | |
| 958 | ALNTLVKQL | 9 | 0.2258 | | | | | |
| 1185 | RLNEVAKNL | 9 | 0.2303 | | | | | |
| 1220 | FIAGLIAIV | 9 | 0.2409 | | | | | |
| 857 | GLTVLPPLL | 9 | 0.2593 | | | | | |
| 1192 | NLNESLIDL | 9 | 0.2624 | | | | | |
| 691 | SIIAYTMSL | 9 | 0.2998 | | | | | |
| 915 | VLYENQKLI | 9 | 0.3975 | | | | | |
| 1065 | VTYVPAQEK | 9 | | 0.0145 | | | | |
| 89 | GVYFASTEK | 9 | | 0.0242 | | | | |
| 1020 | ASANLAATK | 9 | | 0.034 | | | | |
| 975 | SVLNDILSR | 9 | | 0.0769 | | | | |
| 787 | QIYKTPPIK | 9 | | 0.0801 | | | | |
| 302 | TLKSFTVEK | 9 | | 0.0811 | | | | |
| 1099 | GTHWFVTQR | 9 | | 0.0892 | | | | |
| 370 | NSASFSTFK | 9 | | 0.1059 | | | | |
| 725 | EILPVSMTK | 9 | | 0.1106 | | | | |
| 939 | SSTASALGK | 9 | | 0.1373 | | | | |
| 409 | QIAPGQTGK | 9 | | 0.1374 | | | | |
| 142 | GVYYHKNNK | 9 | | 0.1564 | | | | |
| 550 | GVLTESNKK | 9 | | 0.1592 | | | | |
| 454 | RLFRKSNLK | 9 | | 0.1843 | | | | |
| 827 | TLADAGFIK | 9 | | 0.2118 | | | | |
| 349 | SVYAWNRKR | 9 | | 0.2634 | | | | |
| 348 | ASVYAWNRK | 9 | | 0.2661 | | | | |
| 529 | KSTNLVKNK | 9 | | 0.2706 | | | | |
| 292 | ALDPLSETK | 9 | | 0.2707 | | | | |

| | | | | | | | | |
|---|---|---|---|---|---|---|---|---|
| 803 | SQILPDPSK | 9 | | 0.3058 | | | | |
| 311 | GIYQTSNFR | 9 | | 0.3163 | | | | |
| 956 | AQALNTLVK | 9 | | 0.366 | | | | |
| 41 | KVFRSSVLH | 9 | | 0.3872 | | | | |
| 757 | GSFCTQLNR | 9 | | 0.4172 | | | | |
| 896 | IPFAMQMAY | 9 | | | 0.005 | | | |
| 84 | LPFNDGVYF | 9 | | | 0.0145 | 0.199 | | |
| 687 | VASQSIIAY | 9 | | | 0.018 | | | |
| 321 | QPTESIVRF | 9 | | | 0.0399 | 0.2962 | 0.4465 | |
| 24 | LPPAYTNSF | 9 | | | 0.0912 | 0.2718 | | |
| 343 | NATRFASVY | 9 | | | 0.0965 | | | |
| 56 | LPFFSNVTW | 9 | | | 0.1247 | 0.3041 | | |
| 699 | LGAENSVAY | 9 | | | 0.1266 | | | |
| 162 | SANNCTFEY | 9 | | | 0.1598 | | | |
| 271 | QPRTFLLKY | 9 | | | 0.1727 | | | |
| 192 | FVFKNIDGY | 9 | | | 0.2004 | | | |
| 898 | FAMQMAYRF | 9 | | | 0.2087 | | | |
| 625 | HADQLTPTW | 9 | | | 0.2494 | | 0.3201 | |
| 478 | TPCNGVEGF | 9 | | | 0.2576 | | | |
| 604 | TSNQVAVLY | 9 | | | 0.2621 | | | |
| 861 | LPPLLTDEM | 9 | | | 0.2723 | | | |
| 487 | NCYFPLQSY | 9 | | | 0.2749 | | | |
| 1054 | QSAPHGVVF | 9 | | | 0.2751 | | | |
| 865 | LTDEMIAQY | 9 | | | 0.3419 | | 0.4664 | |
| 361 | CVADYSVLY | 9 | | | 0.3506 | | | |
| 30 | NSFTRGVYY | 9 | | | 0.3509 | | | |
| 892 | AALQIPFAM | 9 | | | 0.4257 | | | |
| 714 | IPTNFTISV | 9 | | | 0.4354 | 0.0082 | | |
| 1052 | FPQSAPHGV | 9 | | | 0.4545 | 0.0369 | 0.484 | |
| 574 | DAVRDPQTL | 9 | | | 0.4936 | 0.1727 | | |
| 712 | IAIPTNFTI | 9 | | | | 0.0237 | | |
| 122 | NATNVVIKV | 9 | | | | 0.0984 | | |
| 8 | LPLVSSQCV | 9 | | | | 0.1447 | | |
| 923 | IANQFNSAI | 9 | | | | 0.2665 | | |
| 111 | DSKTQSLLI | 9 | | | | 0.3318 | | |
| 1137 | VYDPLQPEL | 9 | | | | | 0.0011 | 0.0311 |
| 78 | RFDNPVLPF | 9 | | | | | 0.0176 | 0.183 |
| 584 | ILDITPCSF | 9 | | | | | 0.0711 | |
| 576 | VRDPQTLEI | 9 | | | | | 0.1157 | |
| 1144 | ELDSFKEEL | 9 | | | | | 0.2445 | |
| 1109 | FYEPQIITT | 9 | | | | | 0.2845 | |
| 167 | TFEYVSQPF | 9 | | | | | 0.2938 | 0.2367 |
| 612 | YQDVNCTEV | 9 | | | | | 0.3083 | |
| 489 | YFPLQSYGF | 9 | | | | | 0.3616 | 0.1101 |
| 635 | VYSTGSNVF | 9 | | | | | 0.3798 | 0.0145 |
| 51 | TQDLFLPFF | 9 | | | | | 0.4315 | |
| 781 | VFAQVKQIY | 9 | | | | | | 0.06 |
| 268 | GYLQPRTFL | 9 | | | | | | 0.1425 |
| 144 | YYHKNNKSW | 9 | | | | | | 0.2 |
| 706 | AYSNNSIAI | 9 | | | | | | 0.2236 |
| 969 | NFGAISSVL | 9 | | | | | | 0.24 |
| 1101 | HWFVTQRNF | 9 | | | | | | 0.2439 |
| 448 | NYNYLYRLF | 9 | | | | | | 0.2555 |
| 193 | VFKNIDGYF | 9 | | | | | | 0.2596 |
| 1102 | WFVTQRNFY | 9 | | | | | | 0.2654 |
| 504 | GYQPYRVVV | 9 | | | | | | 0.3362 |
| 755 | QYGSFCTQL | 9 | | | | | | 0.35 |
| 1147 | SFKEELDKY | 9 | | | | | | 0.3531 |
| 1094 | VFVSNGTHW | 9 | | | | | | 0.3743 |
| 379 | CYGVSPTKL | 9 | | | | | | 0.4092 |
| 505 | YQPYRVVVL | 9 | | | | | | 0.4112 |
| 169 | EYVSQPFLM | 9 | | | | | | 0.4133 |

| | | | | | | | | |
|---|---|---|---|---|---|---|---|---|
| 642 | VFQTRAGCL | 9 | | | | | | 0.4335 |
| 424 | KLPDDFTGCV | 10 | 0.3198 | | | | | |
| 386 | KLNDLCFTNV | 10 | 0.3539 | | | | | |
| 515 | FELLHAPATV | 10 | 0.3775 | | | | | |
| 1047 | YHLMSFPQSA | 10 | 0.4737 | | | | | |
| 724 | TEILPVSMTK | 10 | | 0.0875 | | | | |
| 408 | RQIAPGQTGK | 10 | | 0.1507 | | | | |
| 1064 | HVTYVPAQEK | 10 | | 0.1572 | | | | |
| 826 | VTLADAGFIK | 10 | | 0.2855 | | | | |
| 35 | GVYYPDKVFR | 10 | | 0.2928 | | | | |
| 1196 | SLIDLQELGK | 10 | | 0.3726 | | | | |
| 369 | YNSASFSTFK | 10 | | 0.4214 | | | | |
| 1019 | RASANLAATK | 10 | | 0.4259 | | | | |
| 924 | ANQFNSAIGK | 10 | | 0.4378 | | | | |
| 229 | LPIGINITRF | 10 | | | 0.1072 | | | |
| 895 | QIPFAMQMAY | 10 | | | 0.1983 | | | |
| 56 | LPFFSNVTWF | 10 | | | 0.2366 | | | |
| 83 | VLPFNDGVYF | 10 | | | 0.267 | | | |
| 329 | FPNITNLCPF | 10 | | | 0.3011 | | | |
| 686 | SVASQSIIAY | 10 | | | 0.3538 | | | |
| 1139 | DPLQPELDSF | 10 | | | 0.425 | | | |
| 55 | FLPFFSNVTW | 10 | | | 0.4977 | | | |
| 1052 | FPQSAPHGVV | 10 | | | | 0.1628 | | |
| 38 | YPDKVFRSSV | 10 | | | | 0.3769 | | |
| 727 | LPVSMTKTSV | 10 | | | | 0.4852 | | |
| 1136 | TVYDPLQPEL | 10 | | | | | 0.0543 | |
| 1137 | VYDPLQPELD | 10 | | | | | 0.2284 | |
| 77 | KRFDNPVLPF | 10 | | | | | 0.4024 | |
| 144 | YYHKNNKSWM | 10 | | | | | | 0.2442 |
| 368 | LYNSASFSTF | 10 | | | | | | 0.2842 |
| 159 | VYSSANNCTF | 10 | | | | | | 0.2862 |
| 788 | IYKTPPIKDF | 10 | | | | | | 0.4269 |
| 634 | RVYSTGSNVF | 10 | | | | | | 0.4348 |
| 610 | VLYQDVNCTEV | 11 | 0.2899 | | | | | |
| 723 | TTEILPVSMTK | 11 | | 0.0689 | | | | |
| 825 | KVTLADAGFIK | 11 | | 0.1886 | | | | |
| 815 | RSFIEDLLFNK | 11 | | 0.2673 | | | | |
| 1076 | TTAPAICHDGK | 11 | | 0.3309 | | | | |
| 911 | VTQNVLYENQK | 11 | | 0.443 | | | | |
| 1171 | GINASVVNIQK | 11 | | 0.4443 | | | | |
| 1052 | FPQSAPHGVVF | 11 | | | 0.036 | 0.3927 | | |
| 664 | IPIGAGICASY | 11 | | | 0.0576 | | | |
| 81 | NPVLPFNDGVY | 11 | | | 0.3215 | | | |
| 894 | LQIPFAMQMAY | 11 | | | 0.3269 | | | |
| 697 | MSLGAENSVAY | 11 | | | 0.4276 | | | |
| 1111 | EPQIITTDNTF | 11 | | | 0.483 | | | |
| 588 | TPCSFGGVSVI | 11 | | | | 0.3497 | | |
| 1255 | KFDEDDSEPVL | 11 | | | | | 0.1438 | |
| 1135 | NTVYDPLQPEL | 11 | | | | | 0.1538 | |
| 38 | YPDKVFRSSVL | 11 | | | | | 0.4052 | |
| 265 | YYVGYLQPRTF | 11 | | | | | | 0.2013 |
| 375 | STFKCYGVSPTK | 12 | | 0.1345 | | | | |
| 975 | SVLNDILSRLDK | 12 | | 0.3399 | | | | |
| 722 | VTTEILPVSMTK | 12 | | 0.3823 | | | | |
| 1056 | APHGVVFLHVTY | 12 | | | 0.4249 | | | |
| 462 | KPFERDISTEIY | 12 | | | 0.4341 | | | |
| 1137 | VYDPLQPELDSF | 12 | | | | | 0.177 | |
| 1134 | NNTVYDPLQPEL | 12 | | | | | 0.3919 | |
| 1051 | SFPQSAPHGVVF | 12 | | | | | | 0.3235 |
| 37 | YYPDKVFRSSVL | 12 | | | | | | 0.3642 |

**Table S3-1. Spike-derived peptides identified by LC-MS/MS (Donor 1)**

| Donor | Peptide sequence | Start | Peptide length | MHC Intensity | Prediction score | HLA |
|---|---|---|---|---|---|---|
| **1** | TLDSKTQSL | 109 | 9 | 30659.53 | 0.0379 | B*08:01 |
| | DLPQGFSAL | 215 | 9 | 428719.56 | 0.0629 | C*01:02 |
| | **YLQPRTFLL** | 269 | 9 | 660870.44 | 0.0129 | A*02:01 |
| | FTVEKGIYQT | 306 | 10 | 27839.92 | 8.8282 | A*02:01 |
| | KIADYNYKL | 417 | 9 | 206462.56 | 0.0671 | A*02:01 |
| | IADYNYKL | 418 | 8 | 56311.06 | 0.9433 | C*01:02 |
| | NLDSKVGGNY | 440 | 10 | 46160.18 | 0.1564 | A*01:01 |
| | **KPFERDIST** | 462 | 9 | 136223.17 | 0.099 | B*56:01 |
| | ELLHAPATV | 516 | 9 | 552761.50 | 0.6636 | A*02:01 |
| | **IPIGAGICA** | 664 | 9 | 1951575.00 | 0.0391 | B*56:01 |
| | PIGAGICA | 665 | 8 | 85754.40 | 2.5322 | B*56:01 |
| | **SIIAYTMSL** | 691 | 9 | 102029.88 | 0.2998 | A*02:01 |
| | YTMSLGAENSVAY | 695 | 13 | 61053.16 | 0.2859 | A*01:01 |
| | SLGAENSVAY | 698 | 10 | 962784.44 | 0.7044 | A*01:01 |
| | **IPTNFTISV** | 714 | 9 | 4176372.50 | 0.0325 | B*56:01 |
| | IPTNFTIS | 714 | 8 | 267423.60 | 5.1696 | B*56:01 |
| | VSMTKTSV | 729 | 8 | 21582.00 | 2.676 | B*08:01 |
| | STECSNLLLQY | 746 | 11 | 1187963.10 | 0.0444 | A*01:01 |
| | ECSNLLLQY | 748 | 9 | 5928.12 | 0.4823 | A*01:01 |
| | CSNLLLQY | 749 | 8 | 82520.55 | 1.1278 | A*01:01 |
| | LLFNKVTL | 821 | 8 | 195985.58 | 0.1236 | B*08:01 |
| | FIKQYGDCL | 833 | 9 | 612742.25 | 0.4595 | B*08:01 |
| | FIKQYGDCLG | 833 | 10 | 47489.50 | 28.7049 | B*08:01 |
| | IKQYGDCL | 834 | 8 | 34764.66 | 16.8349 | B*08:01 |
| | **LTDEMIAQY** | 865 | 9 | 5951030.00 | 0.0014 | A*01:01 |
| | TDEMIAQY | 866 | 8 | 58019.52 | 0.1263 | A*01:01 |
| | MIAQYTSAL | 869 | 9 | 3298633.50 | 0.3334 | C*01:02 |
| | **IPFAMQMA** | 896 | 8 | 3981665.50 | 0.3908 | B*56:01 |
| | VVNQNAQAL | 951 | 9 | 306912.47 | 0.2201 | C*01:02 |
| | ALNTLVKQL | 958 | 9 | 62776.07 | 0.2258 | A*02:01 |
| | RLDKVEAEV | 983 | 9 | 182506.90 | 0.0899 | A*02:01 |
| | RLITGRLQSL | 995 | 10 | 147041.00 | 0.5166 | A*02:01 |
| | RLQSLQTYV | 1000 | 9 | 159463.40 | 0.0622 | A*02:01 |
| | **APHGVVFLHV** | 1056 | 10 | 305389.30 | 0.4329 | B*56:01 |
| | PHGVVFLHV | 1057 | 9 | 73116.16 | 31.25 | C*07:01 |
| | HGVVFLHV | 1058 | 8 | 47870.84 | 15.1243 | B*56:01 |
| | VPAQEKNFTTA | 1068 | 11 | 608429.30 | 0.1815 | B*56:01 |
| | FPREGVFVS | 1089 | 9 | 59510.32 | 0.0398 | B*56:01 |
| | DSFKEELDKY | 1146 | 10 | 20827.58 | 0.3117 | A*01:01 |
| | LIDLQELGKY | 1197 | 10 | 42461.35 | 0.1049 | A*01:01 |
| | DSEPVLKGVKLHY | 1260 | 13 | 209923.56 | 0.2467 | A*01:01 |
| | EPVLKGVKLHY | 1262 | 11 | 267240.00 | 3.029 | A*01:01 |
| | PVLKGVKLHY | 1263 | 10 | 85244.13 | 2.4179 | A*01:01 |

**Table S3-2. Spike-derived peptides identified by LC-MS/MS (Donor 2)**

| Donor | Peptide sequence | Start | Peptide length | MHC Intensity | Prediction score | HLA |
|---|---|---|---|---|---|---|
| **2** | STEKSNIIRGW | 94 | 11 | 31355.96 | 0.1161 | B*57:01 |
| | KSNIIRGWIF | 97 | 10 | 83125.67 | 0.4601 | B*57:01 |
| | FQFCNDPFL | 133 | 9 | 37663.99 | 0.5866 | A*02:01 |
| | **KSWMESEFRVY** | 150 | 11 | 2186171.00 | 0.3561 | B*57:01 |
| | KSWMESEFRV | 150 | 10 | 23280.64 | 2.27 | B*57:01 |
| | SWMESEFRVY | 151 | 10 | 88719.72 | 6.0447 | B*44:02 |
| | WMESEFRVY | 152 | 9 | 67437.47 | 6.9391 | C*05:01 |
| | MESEFRVY | 153 | 8 | 50559.09 | 0.3806 | B*44:02 |
| | DLEGKQGNF | 178 | 9 | 38655.38 | 7.1497 | C*05:01 |
| | LTPGDSSSGW | 249 | 10 | 59646.50 | 0.5662 | B*57:01 |
| | TPGDSSSGW | 250 | 9 | 74927.23 | 1.9427 | B*44:02 |
| | PGDSSSGW | 251 | 8 | 162785.75 | 13.4681 | B*44:02 |
| | **YLQPRTFLL** | 269 | 9 | 1004265.25 | 0.0129 | A*02:01 |
| | FTVEKGIYQT | 306 | 10 | 46966.64 | 6.7032 | A*02:01 |
| | ATRFASVYAW | 344 | 10 | 72514.76 | 0.093 | B*57:01 |
| | **KIADYNYKL** | 417 | 9 | 147472.02 | 0.0671 | A*02:01 |
| | ELLHAPATV | 516 | 9 | 329937.25 | 0.6636 | A*02:01 |
| | SIIAYTMSL | 691 | 9 | 68492.65 | 0.2998 | A*02:01 |
| | IAIPTNFTI | 712 | 9 | 92335.45 | 0.6563 | B*57:01 |
| | TECSNLLLQY | 747 | 10 | 78911.19 | 0.1798 | B*44:02 |
| | **ADAGFIKQY** | 829 | 9 | 1355404.00 | 0.1249 | B*44:02 |
| | DAGFIKQY | 830 | 8 | 214520.12 | 4.9449 | B*44:02 |
| | LAGTITSGW | 878 | 9 | 116315.26 | 0.1646 | B*57:01 |
| | **GTITSGWTF** | 880 | 9 | 4073709.00 | 0.3086 | B*57:01 |
| | VLNDILSRL | 976 | 9 | 112223.13 | 0.028 | A*02:01 |
| | RLDKVEAEV | 983 | 9 | 87553.32 | 0.0866 | C*05:01 |
| | RLITGRLQSL | 995 | 10 | 146598.39 | 0.5166 | A*02:01 |
| | **RLQSLQTYV** | 1000 | 9 | 283390.10 | 0.0622 | A*02:01 |
| | LQTYVTQQL | 1004 | 9 | 41886.59 | 1.0741 | C*06:02 |
| | AEIRASANL | 1016 | 9 | 373750.20 | 0.1568 | B*44:02 |
| | MSFPQSAPHGVVF | 1050 | 13 | 44128.07 | 0.7293 | B*57:01 |
| | REGVFVSNGTHW | 1091 | 12 | 52359.43 | 0.1533 | B*44:02 |
| | NLNESLIDL | 1192 | 9 | 53771.14 | 0.2624 | A*02:01 |
| | QELGKYEQY | 1201 | 9 | 135643.45 | 0.0104 | B*44:02 |

**Table S3-3. Spike-derived peptides identified by LC-MS/MS (Donor 3, sample 1)**

| Donor | Peptide sequence | Start | Peptide length | MHC Intensity | Prediction score | HLA |
|---|---|---|---|---|---|---|
| **3** | GVYYPDKVF | 35 | 9 | 53343.72 | 0.5176 | B*15:17 |
| | NATNVVIKV | 122 | 9 | 494168.90 | 0.9854 | A*02:05 |
| | RVYSSAND(N)CTF | 158 | 11 | 74132.63 | 0.3629 | B*15:17 |
| | RSYLTPGDSSSGW | 246 | 13 | 1069287.00 | 0.2544 | B*58:01 |
| | LTPGDSSSGW | 249 | 10 | 271557.20 | 0.4697 | B*58:01 |
| | TPGDSSSGW | 250 | 9 | 48504.52 | 2.2133 | B*58:01 |
| | WTAGAAAYY | 258 | 9 | 78751.84 | 0.0246 | A*26:01 |
| | YLQPRTFLL | 269 | 9 | 70852.89 | 0.027 | A*02:05 |
| | **FTVEKGIYQT** | 306 | 10 | 1343159.50 | 2.9585 | A*02:05 |
| | TVEKGIYQT | 307 | 9 | 71293.89 | 6.1284 | A*02:05 |
| | **EVFD(N)ATRFASVY** | 340 | 12 | 35576056.00 | 0.0563 | A*26:01 |
| | FD(N)ATRFASVY | 342 | 10 | 31209.60 | 2.325 | A*26:01 |
| | D(N)ATRFASVY | 343 | 9 | 1173498.10 | 0.6906 | A*26:01 |
| | **CVADYSVLY** | 361 | 9 | 7817082.00 | 0.0321 | A*26:01 |
| | CVADYSVL | 361 | 8 | 124883.27 | 15 | A*02:05 |
| | **KIADYNYKL** | 417 | 9 | 1967466.60 | 0.0191 | A*02:05 |
| | IADYNYKL | 418 | 8 | 49697.70 | 6.4218 | B*58:01 |
| | EILDITPCSF | 583 | 10 | 147518.11 | 0.1799 | A*26:01 |
| | VAIHADQLTPTW | 622 | 12 | 76073.01 | 0.1431 | B*58:01 |
| | HADQLTPTW | 625 | 9 | 304685.90 | 0.0062 | B*58:01 |
| | YSTGSNVF | 636 | 8 | 46740.20 | 2.901 | B*15:17 |
| | SQSIIAYTM | 689 | 9 | 1508700.20 | 0.7987 | A*02:05 |
| | MSLGAENSVAY | 697 | 11 | 51232.77 | 0.543 | B*15:17 |
| | IAIPTNFTI | 712 | 9 | 5620452.00 | 0.3018 | B*58:01 |
| | ECSNLLLQY | 748 | 9 | 204764.34 | 0.2601 | A*26:01 |
| | TLADAGFIKQY | 827 | 11 | 976698.20 | 0.5101 | A*26:01 |
| | ADAGFIKQY | 829 | 9 | 53404.14 | 0.8782 | A*26:01 |
| | MIAQYTSAL | 869 | 9 | 1134050.40 | 0.2877 | A*02:05 |
| | LAGTITSGW | 878 | 9 | 847244.80 | 0.0928 | B*58:01 |
| | AGTITSGW | 879 | 8 | 249969.89 | 2.7583 | B*58:01 |
| | GTITSGWTF | 880 | 9 | 4467849.00 | 0.0808 | B*15:17 |
| | LQIPFAMQMA | 894 | 10 | 37141.52 | 2.0216 | A*02:05 |
| | QIPFAMQMA | 895 | 9 | 196707.16 | 5.2371 | A*02:05 |
| | NGIGVTQNV | 907 | 9 | 42266.86 | 2.1282 | A*02:05 |
| | VVNQNAQAL | 951 | 9 | 531556.60 | 0.8953 | A*02:05 |
| | VLNDILSRL | 976 | 9 | 208723.86 | 0.0145 | A*02:05 |
| | LQTYVTQQL | 1004 | 9 | 653389.94 | 0.1863 | A*02:05 |
| | **QTYVTQQLI** | 1005 | 9 | 4231126.50 | 0.4883 | B*15:17 |
| | YVTQQLIRA | 1007 | 9 | 387562.50 | 0.7347 | A*02:05 |
| | MSFPQSAPHGVVF | 1050 | 13 | 80124.91 | 0.5932 | B*15:17 |
| | YVPAQEKNFTTA | 1067 | 12 | 129224.34 | 6.9308 | A*02:05 |
| | VFVSNGTHW | 1094 | 9 | 49261.13 | 0.6111 | B*58:01 |
| | FVSGNCDVV | 1121 | 9 | 66875.10 | 1.0949 | A*02:05 |
| | VVIGIVNNT | 1128 | 9 | 27222.65 | 1.0312 | A*02:05 |
| | KEIDRLNEV | 1181 | 9 | 21533.13 | 0.4787 | A*02:05 |
| | SLIDLQELGKY | 1196 | 11 | 1119798.50 | 0.4111 | A*26:01 |

**Table S3-4. Spike-derived peptides identified by LC-MS/MS (Donor 4)**

| Donor | Peptide sequence | Start | Peptide length | MHC Intensity | Prediction score | HLA |
|---|---|---|---|---|---|---|
| | GVYYPDKVFR | 35 | 10 | 39851.16 | 0.2928 | A*11:01 |
| | LPFNDGVYF | 84 | 9 | 554284.40 | 0.0145 | B*35:01 |
| | **D(N)ATNVVIKV** | 122 | 9 | 2279506.00 | 0.0984 | B*51:01 |
| | SANNCTFEY | 162 | 9 | 161110.16 | 0.1598 | B*35:01 |
| | FLMDLEGKQGNF | 175 | 12 | 28582.01 | 13.0858 | A*02:01 |
| | LPIGINITRF | 229 | 10 | 92365.51 | 0.1072 | B*35:01 |
| | YLQPRTFLL | 269 | 9 | 637827.50 | 0.0129 | A*02:01 |
| | FTVEKGIYQT | 306 | 10 | 29068.62 | 6.7032 | A*02:01 |
| | QPTESIVRF | 321 | 9 | 263585.44 | 0.0399 | B*35:01 |
| | GEVFD(N)ATRFASVY | 339 | 13 | 107865.71 | 24.1739 | B*35:01 |
| | NSASFSTFK | 370 | 9 | 51218.23 | 0.1059 | A*11:01 |
| | KIADYNYKL | 417 | 9 | 29184.10 | 0.0671 | A*02:01 |
| | FPLQSYGF | 490 | 8 | 115904.56 | 0.3341 | B*35:01 |
| | ELLHAPATV | 516 | 9 | 76939.08 | 0.6636 | A*02:01 |
| | GVLTESNKK | 550 | 9 | 45476.18 | 0.1592 | A*11:01 |
| | TSNQVAVLY | 604 | 9 | 35583.07 | 0.2621 | B*35:01 |
| | VLYQDVD(N)CTEV | 610 | 11 | 59492.96 | 0.2899 | A*02:01 |
| | LYQDVD(N)CTEV | 611 | 10 | 13259.88 | 2.0919 | C*04:01 |
| | VYSTGSNVF | 635 | 9 | 212002.06 | 0.0145 | C*14:02 |
| | **IPIGAGICASY** | 664 | 11 | 155113.16 | 0.0576 | B*35:01 |
| | MSLGAENSVAY | 697 | 11 | 59734.00 | 0.4276 | B*35:01 |
| | LGAENSVAY | 699 | 9 | 94789.13 | 0.1266 | B*35:01 |
| | IAIPTNFTI | 712 | 9 | 769199.94 | 0.0237 | B*51:01 |
| **4** | IPTNFTISV | 714 | 9 | 121907.70 | 0.0082 | B*51:01 |
| | LPPLLTDEM | 861 | 9 | 420619.56 | 0.2723 | B*35:01 |
| | GTITSGWTF | 880 | 9 | 45129.23 | 1.6253 | B*35:01 |
| | IPFAMQMAY | 896 | 9 | 178237.42 | 0.005 | B*35:01 |
| | IANQFNSAI | 923 | 9 | 67952.92 | 0.2665 | B*51:01 |
| | AQALNTLVK | 956 | 9 | 161848.00 | 0.366 | A*11:01 |
| | QALNTLVK | 957 | 8 | 45464.19 | 6.0004 | A*11:01 |
| | SVLNDILSR | 975 | 9 | 83017.84 | 0.0769 | A*11:01 |
| | ASANLAATK | 1020 | 9 | 173481.47 | 0.034 | A*11:01 |
| | SANLAATK | 1021 | 8 | 39232.89 | 4.2303 | A*11:01 |
| | FPQSAPHGVVF | 1052 | 11 | 2916491.00 | 0.036 | B*35:01 |
| | PQSAPHGVVF | 1053 | 10 | 128807.95 | 10.664 | B*35:01 |
| | QSAPHGVVF | 1054 | 9 | 932575.00 | 0.2751 | B*35:01 |
| | SAPHGVVF | 1055 | 8 | 407743.94 | 0.9162 | C*14:02 |
| | VTYVPAQEK | 1065 | 9 | 128353.47 | 0.0145 | A*11:01 |
| | TYVPAQEK | 1066 | 8 | 86201.09 | 3.3112 | A*11:01 |
| | GTHWFVTQR | 1099 | 9 | 1325562.80 | 0.0892 | A*11:01 |
| | THWFVTQR | 1100 | 8 | 21624.00 | 9.854 | A*11:01 |
| | NFYEPQIITTDNTF | 1108 | 14 | 129913.12 | 2.3378 | C*14:02 |
| | VYDPLQPEL | 1137 | 9 | 888339.10 | 0.0011 | C*04:01 |
| | VYDPLQPELDSF | 1137 | 12 | 113165.50 | 0.177 | C*04:01 |
| | IAIVMVTI | 1225 | 8 | 691392.50 | 0.1336 | B*51:01 |

**Table S3-5. Spike-derived peptides identified by LC-MS/MS (Donor 5)**

| Donor | Peptide sequence | Start | Peptide length | MHC Intensity | Prediction score | HLA |
|---|---|---|---|---|---|---|
| **5** | NATNVVIKV | 122 | 9 | 766794.4 | 0.9854 | A*02:05 |
| | D(N)VVIKVCEF | 125 | 9 | 12230.281 | 0.349 | A*26:01 |
| | RSYLTPGDSSSGW | 246 | 13 | 104496.195 | 0.2544 | B*58:01 |
| | WTAGAAAYY | 258 | 9 | 22546.1 | 0.0246 | A*26:01 |
| | **FTVEKGIYQT** | 306 | 10 | 1866062.1 | 2.9585 | A*02:05 |
| | **EVFD(N)ATRFASVY** | 340 | 12 | 7003645.5 | 0.0563 | A*26:01 |
| | CVADYSVLY | 361 | 9 | 2599644.8 | 0.0321 | A*26:01 |
| | YSVLYNSASF | 365 | 10 | 15485.839 | 1.004 | B*15:17 |
| | KIADYNYKL | 417 | 9 | 322285.97 | 0.0191 | A*02:05 |
| | HADQLTPTW | 625 | 9 | 150418.31 | 0.0062 | B*58:01 |
| | YSTGSNVF | 636 | 8 | 58512.3 | 2.901 | B*15:17 |
| | SQSIIAYTM | 689 | 9 | 72605.05 | 0.7987 | A*02:05 |
| | IAIPTNFTI | 712 | 9 | 76607.19 | 0.3018 | B*58:01 |
| | TLADAGFIKQY | 827 | 11 | 35975.04 | 0.5101 | A*26:01 |
| | MIAQYTSAL | 869 | 9 | 61792.64 | 0.2877 | A*02:05 |
| | LAGTITSGW | 878 | 9 | 21643.1 | 0.0928 | B*58:01 |
| | AGTITSGW | 879 | 8 | 9620.264 | 2.758 | B*58:01 |
| | GTITSGWTF | 880 | 9 | 35936.48 | 0.0808 | B*15:17 |
| | VVNQNAQAL | 951 | 9 | 38517.957 | 0.8953 | A*02:05 |
| | VQIDRLITG | 991 | 9 | 94228.625 | 18.182 | C*07:01 |
| | ITGRLQSL | 997 | 8 | 18461.6 | 5.113 | B*15:17 |
| | LQTYVTQQL | 1004 | 9 | 71560.164 | 0.1863 | A*02:05 |
| | **QTYVTQQLI** | 1005 | 9 | 596093.25 | 0.4883 | B*15:17 |
| | YVTQQLIRA | 1007 | 9 | 150318.7 | 0.7347 | A*02:05 |
| | VFVSNGTHW | 1094 | 9 | 8337.459 | 0.611 | B*58:01 |
| | SLIDLQELGKY | 1196 | 11 | 6768.6807 | 0.4111 | A*26:01 |

**Table S3-6. Spike-derived peptides identified by LC-MS/MS (Donor 3, sample 2)**

| Donor | Peptide sequence | Start | Peptide length | MHC Intensity | Prediction score | HLA |
|---|---|---|---|---|---|---|
| **3** | GVYYPDKVF | 35 | 9 | 32682.775 | 0.5176 | B*15:17 |
| | NATNVVIKV | 122 | 9 | 23172.73 | 0.9854 | A*02:05 |
| | RSYLTPGDSSSGW | 246 | 13 | 81560.414 | 0.2544 | B*58:01 |
| | WTAGAAAYY | 258 | 9 | 9042.652 | 0.0246 | A*26:01 |
| | **FTVEKGIYQT** | 306 | 10 | 1159732.5 | 2.9585 | A*02:05 |
| | **EVFD(N)ATRFASVY** | 340 | 12 | 6289552 | 0.0563 | A*26:01 |
| | NATRFASVY | 343 | 9 | 57109.77 | 0.6906 | A*26:01 |
| | **CVADYSVLY** | 361 | 9 | 1795024.2 | 0.0321 | A*26:01 |
| | YSVLYNSASF | 365 | 10 | 12181.49 | 1.004 | B*15:17 |
| | **KIADYNYKL** | 417 | 9 | 214107.88 | 0.0191 | A*02:05 |
| | TSNQVAVLY | 604 | 9 | 16858.371 | 0.0456 | B*15:17 |
| | HADQLTPTW | 625 | 9 | 310048.12 | 0.0062 | B*58:01 |
| | SQSIIAYTM | 689 | 9 | 216185.19 | 0.7987 | A*02:05 |
| | MSLGAENSVAY | 697 | 11 | 5539.5073 | 0.543 | B*15:17 |
| | IAIPTNFTI | 712 | 9 | 1109344 | 0.3018 | B*58:01 |
| | ECSNLLLQY | 748 | 9 | 12982.626 | 0.2601 | A*26:01 |
| | TLADAGFIKQY | 827 | 11 | 197234.34 | 0.5101 | A*26:01 |
| | MIAQYTSAL | 869 | 9 | 279248.16 | 0.2877 | A*02:05 |
| | LAGTITSGW | 878 | 9 | 24663.06 | 0.0928 | B*58:01 |
| | GTITSGWTF | 880 | 9 | 120037.266 | 0.0808 | B*15:17 |
| | VVNQNAQAL | 951 | 9 | 59953.35 | 0.8953 | A*02:05 |
| | ITGRLQSL | 997 | 8 | 82893.22 | 5.113 | B*15:17 |
| | LQTYVTQQL | 1004 | 9 | 233548.1 | 0.1863 | A*02:05 |
| | **QTYVTQQLI** | 1005 | 9 | 2599495.2 | 0.4883 | B*15:17 |
| | YVTQQLIRA | 1007 | 9 | 287179.5 | 0.7347 | A*02:05 |
| | SLIDLQELGKY | 1196 | 11 | 128172.91 | 0.4111 | A*26:01 |

**Table S4-1. Cryptic peptides of SARS-CoV-2 Spike predicted to bind the donors’ HLA class I molecules (Donor 1).**

| Cryptic peptides | Binding prediction | HLA |
|---|---|---|
| TSNQVAVLY | 0.044 | A*01:01 |
| CVADYSVLY | 0.184 | |
| WTAGAAAYY | 0.091 | |
| NIDGYFKIY | 0.206 | |
| GAEHVNNSY | 0.155 | |
| KTSVDCTMY | 0.1864 | |
| VLNDILSRL | 0.028 | A*02:01 |
| VVFLHVTYV | 0.153 | |
| HLMSFPQSA | 0.108 | |
| LLFNKVTLA | 0.105 | |
| RLNEVAKNL | 0.2303 | |
| FIAGLIAIV | 0.2409 | |
| YQPYRVVVL | 0.161 | B*08:01 |
| INITRFQTL | 0.075 | |
| EPVLKGVKL | 0.075 | |
| LLALHRSYL | 0.2189 | |
| FNATRFASV | 0.28 | |
| ESNKKFLPF | 0.2869 | |
| FPQSAPHGV | 0.061 | B*56:01 |
| KPFERDIST | 0.099 | |
| SPRRARSVA | 0.092 | |
| CPFGEVFNA | 0.143 | |
| YPDKVFRSS | 0.1693 | |
| QPYRVVVLS | 0.1985 | |
| RAAEIRASA | 0.2876 | |
| SAPHGVVFL | 0.005 | C*01:02 |
| LITGRLQSL | 0.631 | |
| VSPTKLNDL | 0.027 | |
| CGPKKSTNL | 0.114 | |
| IAPGQTGKI | 0.1264 | |
| NSPRRARSV | 0.2382 | |
| YVPAQEKNF | 0.2492 | |
| VRFPNITNL | 0.005 | C*07:01 |
| TRFQTLLAL | 0.022 | |
| TRTQLPPAY | 0.052 | |
| VRDPQTLEI | 0.053 | |
| GRLQSLQTY | 0.0593 | |
| FRVQPTESI | 0.0993 | |
| VYDPLQPEL | 0.0528 | |

**Table S4-2. Cryptic peptides of SARS-CoV-2 Spike predicted to bind the donors’ HLA class I molecules (Donor 2).**

| Cryptic peptides | Binding prediction | HLA |
| --- | --- | --- |
| LLFNKVTLA | 0.1053 | A*02:01 |
| HLMSFPQSA | 0.1085 | |
| VVFLHVTYV | 0.1528 | |
| ALNTLVKQL | 0.2258 | |
| RLNEVAKNL | 0.2303 | |
| FIAGLIAIV | 0.2409 | |
| GLTVLPPLL | 0.2593 | |
| VLYENQKLI | 0.3975 | |
| AEVQIDRLI | 0.0745 | B*44:02 |
| YEQYIKWPW | 0.1104 | |
| GEVFNATRF | 0.129 | |
| KEIDRLNEV | 0.3461 | |
| FERDISTEI | 0.6086 | |
| QDKNTQEVF | 0.7296 | |
| HADQLTPTW | 0.0564 | B*57:01 |
| RSFIEDLLF | 0.1321 | |
| TSNQVAVLY | 0.5504 | |
| YIKWPWYIW | 0.6013 | |
| NSIAIPTNF | 0.6798 | |
| ASFSTFKCY | 0.6961 | |
| LPFFSNVTW | 0.8365 | |
| TLDSKTQSL | 0.0092 | C*05:01 |
| ILDITPCSF | 0.0739 | |
| VYDPLQPEL | 0.1113 | |
| ITDAVDCAL | 0.1238 | |
| YQDVNCTEV | 0.164 | |
| ELDSFKEEL | 0.2296 | |
| LTDEMIAQY | 0.286 | |
| TQDLFLPFF | 0.2917 | |
| EQDKNTQEV | 0.331 | |
| RFDNPVLPF | 0.3817 | |
| IRGDEVRQI | 0.0216 | C*06:02 |
| TRFQTLLAL | 0.028 | |
| FRVQPTESI | 0.0502 | |
| VRDPQTLEI | 0.0772 | |
| YRLFRKSNL | 0.0803 | |
| FRKSNLKPF | 0.1478 | |
| YQPYRVVVL | 0.1487 | |
| YKTPPIKDF | 0.16 | |
| TRTQLPPAY | 0.1679 | |
| YTNSFTRGV | 0.1955 | |

**Table S4-3. Cryptic peptides of SARS-CoV-2 Spike predicted to bind the donors’ HLA class I molecules (Donors 3, 5).**

| Cryptic peptides | Binding prediction | HLA |
| --- | --- | --- |
| VVFLHVTYV | 0.0765 | A*02:05 |
| NTQEVFAQV | 0.2034 | |
| FTISVTTEI | 0.0823 | |
| ALNTLVKQL | 0.2356 | |
| FIAGLIAIV | 0.1191 | |
| RLNEVAKNL | 0.2472 | |
| TLDSKTQSL | 0.1255 | |
| FVFKNIDGY | 0.0192 | A*26:01 |
| EVFAQVKQI | 0.2379 | |
| ETKCTLKSF | 0.1066 | |
| NSFTRGVYY | 0.1743 | |
| LTDEMIAQY | 0.2251 | |
| NSIAIPTNF | 0.2925 | |
| TSNQVAVLY | 0.0456 | B*15:17 |
| RSFIEDLLF | 0.0329 | |
| YSKHTPINL | 0.3669 | |
| ASFSTFKCY | 0.1312 | |
| STQDLFLPF | 0.1797 | |
| KTSVDCTMY | 0.3356 | |
| FAMQMAYRF | 0.4361 | B*58:01 |
| VRFPNITNL | 0.0049 | C*07:01/18 |
| GRLQSLQTY | 0.0593 | |
| FRKSNLKPF | 0.1726 | |
| TRFQTLLAL | 0.0225 | |
| FRVQPTESI | 0.0993 | |
| TRTQLPPAY | 0.0523 | |
| IRGDEVRQI | 0.1257 | |
| VRDPQTLEI | 0.0526 | |
| VYDPLQPEL | 0.0528 | |
| YRLFRKSNL | 0.1331 | |

**Table S4-4. Cryptic peptides of SARS-CoV-2 Spike predicted to bind the donors’ HLA class I molecules (Donor 4).**

| Cryptic peptides | Binding prediction | HLA |
|---|---|---|
| VLNDILSRL | 0.028 | A*02:01 |
| TLDSKTQSL | 0.0414 | |
| RLQSLQTYV | 0.0622 | |
| RLDKVEAEV | 0.0899 | |
| LLFNKVTLA | 0.1053 | |
| QIYKTPPIK | 0.0801 | A*11:01 |
| TLKSFTVEK | 0.0811 | |
| EILPVSMTK | 0.1106 | |
| SSTASALGK | 0.1373 | |
| QIAPGQTGK | 0.1374 | |
| LPPAYTNSF | 0.0912 | B*35:01 |
| LPFFSNVTW | 0.1247 | |
| QPRTFLLKY | 0.1727 | |
| FVFKNIDGY | 0.2004 | |
| LPLVSSQCV | 0.1447 | B*51:01 |
| DAVRDPQTL | 0.1727 | |
| DSKTQSLLI | 0.3318 | |
| EVFAQVKQI | 0.5023 | |
| RFDNPVLPF | 0.0176 | C*04:01 |
| ILDITPCSF | 0.0711 | |
| VRDPQTLEI | 0.1157 | |
| ELDSFKEEL | 0.2445 | |
| YQDVNCTEV | 0.3083 | |
| VFAQVKQIY | 0.06 | C*14:02 |
| GYLQPRTFL | 0.1425 | |
| YYHKNNKSW | 0.2 | |
| AYSNNSIAI | 0.2236 | |
| TFEYVSQPF | 0.2367 | |

**Table S5. Conservation of identified Spike epitopes across SARS-CoV-2 variants.**

| Genus | Subgenus | Strain | 122 | 123 | 124 | 125 | 126 | 127 | 128 | 129 | 130 | | 150 | 151 | 152 | 153 | 154 | 155 | 156 | 157 | 158 | 159 | 160 | | 269 | 270 | 271 | 272 | 273 | 274 | 275 | 276 | 277 |
|---|---|---|---|---|---|---|---|---|---|---|---|---|---|---|---|---|---|---|---|---|---|---|---|---|---|---|---|---|---|---|---|---|---|
| β-CoV | Sarbecovirus | SARS-CoV-2 Wuhan-Hu-1/2019 | **N** | **A** | **T** | **N** | **V** | **V** | **I** | **K** | **V** | | **K** | **S** | **W** | **M** | **E** | **S** | **E** | **F** | **R** | **V** | **Y** | | **Y** | **L** | **Q** | **P** | **R** | **T** | **F** | **L** | **L** |
| β-CoV | Sarbecovirus | SARS-CoV-2 B.1.1.7 | . | . | . | . | . | . | . | . | . | | . | . | . | . | . | . | . | . | . | . | . | | . | . | . | . | . | . | . | . | . |
| β-CoV | Sarbecovirus | SARS-CoV-2 B.1.351 | . | . | . | . | . | . | . | . | . | | . | . | . | . | . | . | . | . | . | . | . | | . | . | . | . | . | . | . | . | . |
| β-CoV | Sarbecovirus | SARS-CoV-2 B.1.617.2 | . | . | . | . | . | . | . | . | . | | . | . | . | . | . | . | - | - | G | . | . | | . | . | . | . | . | . | . | . | . |
| β-CoV | Sarbecovirus | SARS-CoV-2 P1 | . | . | . | . | . | . | . | . | . | | . | . | . | . | . | . | . | . | . | . | . | | . | . | . | . | . | . | . | . | . |
| β-CoV | Sarbecovirus | SARS-CoV-2 Omicron BA.1 | . | . | . | . | . | . | . | . | . | | . | . | . | . | . | . | . | . | . | . | . | | . | . | . | . | . | . | . | . | . |
| β-CoV | Sarbecovirus | SARS-CoV-2 LP.8.1 | . | . | . | . | . | F | . | . | . | | . | . | . | . | . | . | . | S | G | . | . | | . | . | . | . | . | . | . | . | . |
| β-CoV | Sarbecovirus | SARS-CoV | . | S | . | . | . | . | . | R | A | | - | - | - | - | Q | T | H | T | M | I | F | | . | . | K | . | T | . | . | M | . |
| β-CoV | Embecovirus | OC43 | L | Q | G | L | L | E | V | S | . | | E | L | . | H | L | - | - | - | - | - | D | | P | . | T | S | . | Q | Y | . | . |
| β-CoV | Embecovirus | HKUI | H | N | G | I | L | E | . | T | A | | E | . | . | H | - | - | - | - | - | I | D | | P | . | S | R | . | Q | Y | . | . |
| α-CoV | Setracovirus | NL63 | L | N | A | S | . | T | L | . | I | | T | F | Y | V | P | A | A | Y | K | L | T | | . | Q | H | N | S | V | **V**D | V | M |
| α-CoV | Duvinacovirus | 22E | T | S | Y | G | . | . | V | F | Y | | T | T | I | G | - | - | - | - | - | - | - | | V | - | - | - | - | - | - | . | V |

| Genus | Subgenus | Strain | 306 | 307 | 308 | 309 | 310 | 311 | 312 | 313 | 314 | 315 | | 340 | 341 | 342 | 343 | 344 | 345 | 346 | 347 | 348 | 349 | 350 | 351 | 361 | 362 | 363 | 364 | 365 | 366 | 367 | 368 | 369 |
|---|---|---|---|---|---|---|---|---|---|---|---|---|---|---|---|---|---|---|---|---|---|---|---|---|---|---|---|---|---|---|---|---|---|---|
| β-CoV | Sarbecovirus | SARS-CoV-2 Wuhan-Hu-1/2019 | **F** | **T** | **V** | **E** | **K** | **G** | **I** | **Y** | **Q** | **T** | | **E** | **V** | **F** | **N** | **A** | **T** | **R** | **F** | **A** | **S** | **V** | **Y** | **C** | **V** | **A** | **D** | **Y** | **S** | **V** | **L** | **Y** |
| β-CoV | Sarbecovirus | SARS-CoV-2 B.1.1.7 | . | . | . | . | . | . | . | . | . | . | | . | . | . | . | . | . | . | . | . | . | . | . | . | . | . | . | . | . | . | . | . |
| β-CoV | Sarbecovirus | SARS-CoV-2 B.1.351 | . | . | . | . | . | . | . | . | . | . | | . | . | . | . | . | . | . | . | . | . | . | . | . | . | . | . | . | . | . | . | . |
| β-CoV | Sarbecovirus | SARS-CoV-2 B.1.617.2 | . | . | . | . | . | . | . | . | . | . | | . | . | . | . | . | . | . | . | . | . | . | . | . | . | . | . | . | . | . | . | . |
| β-CoV | Sarbecovirus | SARS-CoV-2 P1 | . | . | . | . | . | . | . | . | . | . | | . | . | . | . | . | . | . | . | . | . | . | . | . | . | . | . | . | . | . | . | . |
| β-CoV | Sarbecovirus | SARS-CoV-2 Omicron BA.1 | . | . | . | . | . | . | . | . | . | . | | . | . | . | . | . | . | . | . | . | . | . | . | . | . | . | . | . | . | . | . | . |
| β-CoV | Sarbecovirus | SARS-CoV-2 LP.8.1 | . | . | . | . | . | . | . | . | . | . | | . | . | . | . | . | . | T | . | . | . | . | . | . | . | . | . | . | . | . | . | . |
| β-CoV | Sarbecovirus | SARS-CoV | . | E | I | D | . | . | . | . | . | . | | . | . | . | . | . | . | K | . | P | . | . | . | . | . | . | . | . | . | . | . | . |
| β-CoV | Embecovirus | OC43 | I | A | P | P | T | . | V | . | E | L | | A | W | L | . | D | K | S | V | P | . | P | L | . | N | F | N | M | . | S | . | M |
| β-CoV | Embecovirus | HKUI | . | A | P | N | T | . | V | . | D | L | | N | W | L | . | N | V | S | V | P | . | P | L | . | N | F | N | L | . | T | . | L |
| α-CoV | Setracovirus | NL63 | T+21 | V | A | R | T | . | Q | F | Y | I | | V | N | . | . | V | . | T | A | S | A | T | D | A | T | N | I | Q | N | L | . | . |
| α-CoV | Duvinacovirus | 22E | . | D | . | P | D | . | F | . | S | . | | - | - | Y | H | K | H | T | . | I | V | L | . | - | - | - | - | - | - | - | - | P |

| Genus | Subgenus | Strain | 417 | 418 | 419 | 420 | 421 | 422 | 423 | 424 | 425 | | 462 | 463 | 464 | 465 | 466 | 467 | 468 | 469 | 470 | | 664 | 665 | 666 | 667 | 668 | 669 | 670 | 671 | 672 | 673 | 674 |
|---|---|---|---|---|---|---|---|---|---|---|---|---|---|---|---|---|---|---|---|---|---|---|---|---|---|---|---|---|---|---|---|---|---|
| β-CoV | Sarbecovirus | SARS-CoV-2 Wuhan-Hu-1/2019 | **K** | **I** | **A** | **D** | **Y** | **N** | **Y** | **K** | **L** | | **K** | **P** | **F** | **E** | **R** | **D** | **I** | **S** | **T** | | **I** | **P** | **I** | **G** | **A** | **G** | **I** | **C** | **A** | **S** | **Y** |
| β-CoV | Sarbecovirus | SARS-CoV-2 B.1.1.7 | . | . | . | . | . | . | . | . | . | | . | . | . | . | . | . | . | . | . | | . | . | . | . | . | . | . | . | . | . | . |
| β-CoV | Sarbecovirus | SARS-CoV-2 B.1.351 | N | . | . | . | . | . | . | . | . | | . | . | . | . | . | . | . | . | . | | . | . | . | . | . | . | . | . | . | . | . |
| β-CoV | Sarbecovirus | SARS-CoV-2 B.1.617.2 | . | . | . | . | . | . | . | . | . | | . | . | . | . | . | . | . | . | . | | . | . | . | . | . | . | . | . | . | . | . |
| β-CoV | Sarbecovirus | SARS-CoV-2 P1 | T | . | . | . | . | . | . | . | . | | . | . | . | . | . | . | . | . | . | | . | . | . | . | . | . | . | . | . | . | . |
| β-CoV | Sarbecovirus | SARS-CoV-2 Omicron BA.1 | N | . | . | . | . | . | . | . | . | | . | . | . | . | . | . | . | . | . | | . | . | . | . | . | . | . | . | . | . | . |
| β-CoV | Sarbecovirus | SARS-CoV-2 LP.8.1 | N | . | . | . | . | . | . | . | . | | . | . | . | . | . | . | . | . | . | | . | . | . | . | . | . | . | . | . | . | . |
| β-CoV | Sarbecovirus | SARS-CoV | V | . | . | . | . | . | . | . | . | | R | . | . | . | . | . | . | . | N | | . | . | . | . | . | . | . | . | . | . | . |
| β-CoV | Embecovirus | OC43 | Y | L | Q | S | F | . | . | R | I | | . | . | R | P | A | G | V | L | . | | L | T | V | . | S | . | Y | . | V | D | . |
| β-CoV | Embecovirus | HKUI | F | L | Q | S | S | . | . | . | I | | D +15 | . | C +26 | H | C | . | L | D | . | | L | R | M | . | S | . | F | . | I | D | . |
| α-CoV | Setracovirus | NL63 | Q | H | T | . | I | . | F | T | A | | C | . | . | S | F | S | K | L | N | | T | Y | S | N | F | . | . | . | . | D | G |
| α-CoV | Duvinacovirus | 22E | . | V | N +6 | S | V | C | F | S | . | | - | - | - | - | - | - | - | - | - | | D | A +4 | S | S | F | . | V | . | . | D | G |

| Genus | Subgenus | Strain | 690 | 691 | 692 | 693 | 694 | 695 | 696 | 697 | 698 | | 714 | 715 | 716 | 717 | 718 | 719 | 720 | 721 | | 829 | 830 | 831 | 832 | 833 | 834 | 835 | 836 | 837 |
|---|---|---|---|---|---|---|---|---|---|---|---|---|---|---|---|---|---|---|---|---|---|---|---|---|---|---|---|---|---|---|
| β-CoV | Sarbecovirus | SARS-CoV-2 Wuhan-Hu-1/2019 | **S** | **I** | **I** | **A** | **Y** | **T** | **M** | **S** | **L** | | **I** | **P** | **T** | **N** | **F** | **T** | **I** | **S** | | **A** | **D** | **A** | **G** | **F** | **I** | **K** | **Q** | **Y** |
| β-CoV | Sarbecovirus | SARS-CoV-2 B.1.1.7 | . | . | . | . | . | . | . | . | . | | . | . | I | . | . | . | . | . | | . | . | . | . | . | . | . | . | . |
| β-CoV | Sarbecovirus | SARS-CoV-2 B.1.351 | . | . | . | . | . | . | . | . | . | | . | . | . | . | . | . | . | . | | . | . | . | . | . | . | . | . | . |
| β-CoV | Sarbecovirus | SARS-CoV-2 B.1.617.2 | . | . | . | . | . | . | . | . | . | | . | . | . | . | . | . | . | . | | . | . | . | . | . | . | . | . | . |
| β-CoV | Sarbecovirus | SARS-CoV-2 P1 | . | . | . | . | . | . | . | . | . | | . | . | . | . | . | . | . | . | | . | . | . | . | . | . | . | . | . |
| β-CoV | Sarbecovirus | SARS-CoV-2 Omicron BA.1 | . | . | . | . | . | . | . | . | . | | . | . | . | . | . | . | . | . | | . | . | . | . | . | . | . | . | . |
| β-CoV | Sarbecovirus | SARS-CoV-2 LP.8.1 | . | . | . | . | . | . | . | . | . | | . | . | . | . | . | . | . | . | | . | . | . | . | . | . | . | . | . |
| β-CoV | Sarbecovirus | SARS-CoV | . | . | V | . | . | . | . | . | . | | . | . | . | . | . | S | . | . | | . | . | . | . | . | M | . | . | . |
| β-CoV | Embecovirus | OC43 | N | F | E | P | F | . | V | N | **S**V | | . | . | S | E | . | . | . | G | | S | . | V | . | . | V | E | A | . |
| β-CoV | Embecovirus | HKUI | R | F | V | T | F +3 | N | V | . | F | | . | . | . | . | . | . | . | A | | S | . | V | . | . | V | E | A | . |
| α-CoV | Setracovirus | NL63 | - | - | - | - | - | - | - | - | - | | . | . | S | . | W | . | T | . | | S | G | L | . | T | V | **D**V | D | . |
| α-CoV | Duvinacovirus | 22E | - | - | - | - | - | - | - | - | - | | . | . | S | . | W | . | T | . | | S | G | L | . | T | V | **D**A | D | . |

| Genus | Subgenus | Strain | 865 | 866 | 867 | 868 | 869 | 870 | 871 | 872 | 873 | 880 | 881 | 882 | 883 | 884 | 885 | 886 | 887 | 888 | | 896 | 897 | 898 | 899 | 900 | 901 | 902 | 903 |
|---|---|---|---|---|---|---|---|---|---|---|---|---|---|---|---|---|---|---|---|---|---|---|---|---|---|---|---|---|---|
| β-CoV | Sarbecovirus | SARS-CoV-2 Wuhan-Hu-1/2019 | **L** | **T** | **D** | **E** | **M** | **I** | **A** | **Q** | **Y** | **G** | **T** | **I** | **T** | **S** | **G** | **W** | **T** | **F** | | **I** | **P** | **F** | **A** | **M** | **Q** | **M** | **A** |
| β-CoV | Sarbecovirus | SARS-CoV-2 B.1.1.7 | . | . | . | . | . | . | . | . | . | . | . | . | . | . | . | . | . | . | | . | . | . | . | . | . | . | . |
| β-CoV | Sarbecovirus | SARS-CoV-2 B.1.351 | . | . | . | . | . | . | . | . | . | . | . | . | . | . | . | . | . | . | | . | . | . | . | . | . | . | . |
| β-CoV | Sarbecovirus | SARS-CoV-2 B.1.617.2 | . | . | . | . | . | . | . | . | . | . | . | . | . | . | . | . | . | . | | . | . | . | . | . | . | . | . |
| β-CoV | Sarbecovirus | SARS-CoV-2 P1 | . | . | . | . | . | . | . | . | . | . | . | . | . | . | . | . | . | . | | . | . | . | . | . | . | . | . |
| β-CoV | Sarbecovirus | SARS-CoV-2 Omicron BA.1 | . | . | . | . | . | . | . | . | . | . | . | . | . | . | . | . | . | . | | . | . | . | . | . | . | . | . |
| β-CoV | Sarbecovirus | SARS-CoV-2 LP.8.1 | . | . | . | . | . | . | . | . | . | . | . | . | . | . | . | . | . | . | | . | . | . | . | . | . | . | . |
| β-CoV | Sarbecovirus | SARS-CoV | . | . | . | D | . | . | . | A | . | . | . | A | . | A | . | . | . | . | | . | . | . | . | . | . | . | . |
| β-CoV | Embecovirus | OC43 | . | S | E | N | Q | . | S | G | . | A | S | L | F | P | P | . | . | A | | V | . | . | Y | L | N | V | Q |
| β-CoV | Embecovirus | HKUI | . | S | E | T | Q | . | S | G | . | A | A | M | F | P | P | . | S | A | | V | . | . | S | L | N | V | Q |
| α-CoV | Setracovirus | NL63 | A | D | A | . | R | M | . | M | . | . | M | V | L | G | . | L | . | S | | . | . | . | S | L | A | L | Q |
| α-CoV | Duvinacovirus | 22E | A | D | A | . | R | M | . | M | . | . | I | A | L | G | . | L | - | - | | . | . | . | S | L | A | I | Q |

| Genus | Subgenus | Strain | 1000 | 1001 | 1002 | 1003 | 1004 | 1005 | 1006 | 1007 | 1008 | | 1005 | 1006 | 1007 | 1008 | 1009 | 1010 | 1011 | 1012 | 1013 | | 1056 | 1057 | 1058 | 1059 | 1060 | 1061 | 1062 | 1063 | 1064 |
|---|---|---|---|---|---|---|---|---|---|---|---|---|---|---|---|---|---|---|---|---|---|---|---|---|---|---|---|---|---|---|---|
| β-CoV | Sarbecovirus | SARS-CoV-2 Wuhan-Hu-1/2019 | **R** | **L** | **Q** | **S** | **L** | **Q** | **T** | **Y** | **V** | | **Q** | **T** | **Y** | **V** | **T** | **Q** | **Q** | **L** | **I** | | **A** | **P** | **H** | **G** | **V** | **V** | **F** | **L** | **H** |
| β-CoV | Sarbecovirus | SARS-CoV-2 B.1.1.7 | . | . | . | . | . | . | . | . | . | | . | . | . | . | . | . | . | . | . | | . | . | . | . | . | . | . | . | . |
| β-CoV | Sarbecovirus | SARS-CoV-2 B.1.351 | . | . | . | . | . | . | . | . | . | | . | . | . | . | . | . | . | . | . | | . | . | . | . | . | . | . | . | . |
| β-CoV | Sarbecovirus | SARS-CoV-2 B.1.617.2 | . | . | . | . | . | . | . | . | . | | . | . | . | . | . | . | . | . | . | | . | . | . | . | . | . | . | . | . |
| β-CoV | Sarbecovirus | SARS-CoV-2 P1 | . | . | . | . | . | . | . | . | . | | . | . | . | . | . | . | . | . | . | | . | . | . | . | . | . | . | . | . |
| β-CoV | Sarbecovirus | SARS-CoV-2 Omicron BA.1 | . | . | . | . | . | . | . | . | . | | . | . | . | . | . | . | . | . | . | | . | . | . | . | . | . | . | . | . |
| β-CoV | Sarbecovirus | SARS-CoV-2 LP.8.1 | . | . | . | . | . | . | . | . | . | | . | . | . | . | . | . | . | . | . | | . | . | . | . | . | . | . | . | . |
| β-CoV | Sarbecovirus | SARS-CoV | . | . | . | . | . | . | . | . | . | | . | . | . | . | . | . | . | . | . | | . | . | . | . | . | . | . | . | . |
| β-CoV | Embecovirus | OC43 | . | . | T | A | . | N | A | . | . | | N | A | . | . | S | . | . | . | S | | . | . | Y | . | L | Y | . | I | . |
| β-CoV | Embecovirus | HKUI | . | . | T | A | . | N | A | . | . | | N | A | . | . | S | . | . | . | . | | . | . | Y | . | L | L | . | I | . |
| α-CoV | Setracovirus | NL63 | . | . | A | A | . | N | A | F | . | | N | A | F | . | S | . | V | . | N | | . | . | D | . | L | L | . | . | . |
| α-CoV | Duvinacovirus | 22E | . | . | A | A | . | N | V | F | . | | N | V | F | . | S | H | T | . | T | | . | . | E | . | L | . | . | . | . |

**Table S6-1. Peptides of SARS-CoV-2 Spike predicted to bind the donors’ HLA class I molecules by MHCflurry 2.0 (Donor 1).**

| Peptide | Start | End | Length | Allele | MHCflurry presentation percentile |
|---|---|---|---|---|---|
| **YLQPRTFLL** | 269 | 277 | 9 | HLA-A*02:01 | 0 |
| KIADYNYKL | 417 | 425 | 9 | HLA-A*02:01 | 0 |
| **IPIGAGICA** | 664 | 672 | 9 | HLA-B*56:01 | 0 |
| **LTDEMIAQY** | 865 | 873 | 9 | HLA-A*01:01 | 0 |
| VRFPNITNL | 327 | 335 | 9 | HLA-C*07:01 | 0.01 |
| VLNDILSRL | 976 | 984 | 9 | HLA-A*02:01 | 0.01 |
| **VVFLHVTYV** | 1060 | 1068 | 9 | HLA-A*02:01 | 0.01 |
| VYDPLQPEL | 1137 | 1145 | 9 | HLA-C*07:01 | 0.02 |
| **IPTNFTISV** | 714 | 722 | 9 | HLA-B*56:01 | 0.03 |
| VADYSVLY | 362 | 369 | 8 | HLA-A*01:01 | 0.04 |
| RLQSLQTYV | 1000 | 1008 | 9 | HLA-A*02:01 | 0.04 |
| SAPHGVVFL | 1055 | 1063 | 9 | HLA-C*01:02 | 0.04 |
| VRDPQTLEI | 576 | 584 | 9 | HLA-C*07:01 | 0.05 |
| VPAQEKNFTTA | 1068 | 1078 | 11 | HLA-B*56:01 | 0.05 |
| TLDSKTQSL | 109 | 117 | 9 | HLA-C*01:02 | 0.06 |
| TRFASVYAW | 345 | 353 | 9 | HLA-C*07:01 | 0.06 |
| YRFNGIGVTQ | 904 | 913 | 10 | HLA-C*07:01 | 0.06 |
| KLNDLCFTNV | 386 | 395 | 10 | HLA-A*02:01 | 0.07 |
| IADYNYKL | 418 | 425 | 8 | HLA-C*01:02 | 0.07 |
| LADAGFIKQY | 828 | 837 | 10 | HLA-A*01:01 | 0.07 |
| KRFDNPVLP | 77 | 85 | 9 | HLA-C*07:01 | 0.08 |
| TRFQTLLAL | 236 | 244 | 9 | HLA-C*07:01 | 0.08 |
| **APHGVVFLHV** | 1056 | 1065 | 10 | HLA-B*56:01 | 0.08 |
| FRVQPTESIVRF | 318 | 329 | 12 | HLA-C*07:01 | 0.09 |
| KKFLPFQQF | 557 | 565 | 9 | HLA-C*07:01 | 0.1 |
| LLFNKVTLA | 821 | 829 | 9 | HLA-A*02:01 | 0.1 |
| FIAGLIAIV | 1220 | 1228 | 9 | HLA-A*02:01 | 0.1 |
| LPFNDGVYFA | 84 | 93 | 10 | HLA-B*56:01 | 0.11 |
| LPFNDGVYF | 84 | 92 | 9 | HLA-B*56:01 | 0.11 |
| NIDGYFKIY | 196 | 204 | 9 | HLA-A*01:01 | 0.11 |
| VGYLQPRTF | 267 | 275 | 9 | HLA-C*07:01 | 0.11 |
| ALNTLVKQL | 958 | 966 | 9 | HLA-C*01:02 | 0.11 |
| RLDKVEAEV | 983 | 991 | 9 | HLA-A*02:01 | 0.11 |
| GRLQSLQTY | 999 | 1007 | 9 | HLA-C*07:01 | 0.11 |
| SAPHGVVF | 1055 | 1062 | 8 | HLA-C*01:02 | 0.11 |
| YTNSFTRGVY | 28 | 37 | 10 | HLA-A*01:01 | 0.12 |
| QPTESIVRF | 321 | 329 | 9 | HLA-B*56:01 | 0.12 |
| STECSNLLLQY | 746 | 756 | 11 | HLA-A*01:01 | 0.12 |
| YRFNGIGVTQNV | 904 | 915 | 12 | HLA-C*07:01 | 0.12 |
| YTNSFTRGVYY | 28 | 38 | 11 | HLA-A*01:01 | 0.13 |
| KRFDNPVLPF | 77 | 86 | 10 | HLA-C*07:01 | 0.13 |
| VTWFHAIHV | 62 | 70 | 9 | HLA-A*02:01 | 0.14 |
| CPFGEVFNA | 336 | 344 | 9 | HLA-B*56:01 | 0.14 |
| ILDITPCSF | 584 | 592 | 9 | HLA-C*01:02 | 0.14 |
| IAIPTNFTI | 712 | 720 | 9 | HLA-C*01:02 | 0.14 |
| KRFDNPVL | 77 | 84 | 8 | HLA-C*07:01 | 0.15 |
| NATNVVIKV | 122 | 130 | 9 | HLA-C*01:02 | 0.15 |
| **SIIAYTMSL** | 691 | 699 | 9 | HLA-A*02:01 | 0.15 |
| RVDFCGKGY | 1039 | 1047 | 9 | HLA-A*01:01 | 0.15 |
| APGQTGKIA | 411 | 419 | 9 | HLA-B*56:01 | 0.16 |
| YQPYRVVVL | 505 | 513 | 9 | HLA-C*01:02 | 0.16 |

| | | | | | |
|---|---|---|---|---|---|
| TSNQVAVLY | 604 | 612 | 9 | HLA-A*01:01 | 0.16 |
| KRVDFCGKGYHL | 1038 | 1049 | 12 | HLA-C*07:01 | 0.16 |
| QSAPHGVVF | 1054 | 1062 | 9 | HLA-C*01:02 | 0.16 |
| IRGDEVRQI | 402 | 410 | 9 | HLA-C*07:01 | 0.17 |
| KPFERDISTEI | 462 | 472 | 11 | HLA-B*56:01 | 0.17 |
| HLMSFPQSA | 1048 | 1056 | 9 | HLA-A*02:01 | 0.17 |
| FPREGVFVS | 1089 | 1097 | 9 | HLA-B*56:01 | 0.17 |
| QRNFYEPQI | 1106 | 1114 | 9 | HLA-C*07:01 | 0.17 |
| LPIGINITR | 229 | 237 | 9 | HLA-B*56:01 | 0.18 |
| NLDSKVGGNYNY | 440 | 451 | 12 | HLA-A*01:01 | 0.18 |
| YRLFRKSNL | 453 | 461 | 9 | HLA-C*07:01 | 0.18 |
| **KPFERDIST** | 462 | 470 | 9 | HLA-B*56:01 | 0.18 |
| FPQSAPHGVVF | 1052 | 1062 | 11 | HLA-B*56:01 | 0.18 |
| DLPQGFSAL | 215 | 223 | 9 | HLA-C*01:02 | 0.19 |
| YKTPPIKDF | 789 | 797 | 9 | HLA-C*07:01 | 0.19 |
| IPFAMQMAY | 896 | 904 | 9 | HLA-B*56:01 | 0.19 |
| FTISVTTEI | 718 | 726 | 9 | HLA-A*02:01 | 0.2 |
| KRVDFCGKGY | 1038 | 1047 | 10 | HLA-C*07:01 | 0.2 |
| FVSNGTHWFV | 1095 | 1104 | 10 | HLA-A*02:01 | 0.2 |
| VSPTKLNDL | 382 | 390 | 9 | HLA-C*01:02 | 0.21 |
| VPVAIHADQL | 620 | 629 | 10 | HLA-B*56:01 | 0.21 |
| LLFNKVTL | 821 | 828 | 8 | HLA-B*08:01 | 0.21 |
| TVYDPLQPEL | 1136 | 1145 | 10 | HLA-C*01:02 | 0.21 |
| TRTQLPPAY | 20 | 28 | 9 | HLA-C*07:01 | 0.22 |
| LPFFSNVTW | 56 | 64 | 9 | HLA-B*56:01 | 0.22 |
| CNDPFLGVYY | 136 | 145 | 10 | HLA-A*01:01 | 0.22 |
| KRSFIEDLL | 814 | 822 | 9 | HLA-C*07:01 | 0.22 |
| FPQSAPHGV | 1052 | 1060 | 9 | HLA-B*56:01 | 0.22 |
| FQFCNDPFL | 133 | 141 | 9 | HLA-A*02:01 | 0.23 |
| SANNCTFEY | 162 | 170 | 9 | HLA-A*01:01 | 0.23 |
| TPCSFGGVSV | 588 | 597 | 10 | HLA-B*56:01 | 0.23 |
| **IPFAMQMA** | 896 | 903 | 8 | HLA-B*56:01 | 0.23 |
| LPVSMTKTSV | 727 | 736 | 10 | HLA-B*56:01 | 0.24 |
| FPREGVFV | 1089 | 1096 | 8 | HLA-B*56:01 | 0.24 |
| LPIGINITRF | 229 | 238 | 10 | HLA-B*56:01 | 0.25 |
| KLQDVVNQNA | 947 | 956 | 10 | HLA-A*02:01 | 0.26 |
| KLPDDFTGCVI | 424 | 434 | 11 | HLA-A*02:01 | 0.27 |
| SKVGGNYNY | 443 | 451 | 9 | HLA-C*07:01 | 0.27 |
| HADQLTPTWRVY | 625 | 636 | 12 | HLA-A*01:01 | 0.27 |
| NLDSKVGGNY | 440 | 449 | 10 | HLA-A*01:01 | 0.28 |
| IPIGAGICASY | 664 | 674 | 11 | HLA-B*56:01 | 0.28 |
| DSKVGGNYNY | 442 | 451 | 10 | HLA-A*01:01 | 0.29 |
| QPYRVVVL | 506 | 513 | 8 | HLA-B*56:01 | 0.29 |
| AVRDPQTLEI | 575 | 584 | 10 | HLA-C*01:02 | 0.29 |
| KTSVDCTMY | 733 | 741 | 9 | HLA-A*01:01 | 0.29 |
| NRALTGIAV | 764 | 772 | 9 | HLA-C*07:01 | 0.29 |
| MIAQYTSAL | 869 | 877 | 9 | HLA-A*02:01 | 0.29 |
| YTNSFTRGV | 28 | 36 | 9 | HLA-A*02:01 | 0.3 |
| FKNLREFVF | 186 | 194 | 9 | HLA-C*07:01 | 0.3 |
| FRVQPTESI | 318 | 326 | 9 | HLA-C*07:01 | 0.3 |
| MTKTSVDCTMY | 731 | 741 | 11 | HLA-A*01:01 | 0.31 |
| KRSFIEDLLF | 814 | 823 | 10 | HLA-C*07:01 | 0.31 |
| FPQSAPHGVVFL | 1052 | 1063 | 12 | HLA-B*56:01 | 0.31 |
| KEIDRLNEV | 1181 | 1189 | 9 | HLA-A*02:01 | 0.31 |
| NLTTRTQL | 17 | 24 | 8 | HLA-B*08:01 | 0.32 |
| YQDVNCTEV | 612 | 620 | 9 | HLA-A*02:01 | 0.32 |

| | | | | | |
|---|---|---|---|---|---|
| VVNQNAQAL | 951 | 959 | 9 | HLA-C*01:02 | 0.32 |
| RLITGRLQSL | 995 | 1004 | 10 | HLA-A*02:01 | 0.32 |
| VAKNLNESL | 1189 | 1197 | 9 | HLA-C*01:02 | 0.32 |
| YSKHTPINL | 204 | 212 | 9 | HLA-C*01:02 | 0.33 |
| FLHVTYVPA | 1062 | 1070 | 9 | HLA-A*02:01 | 0.33 |
| YLQPRTFL | 269 | 276 | 8 | HLA-B*08:01 | 0.34 |
| QQLIRAAEI | 1010 | 1018 | 9 | HLA-B*08:01 | 0.34 |
| RLNEVAKNL | 1185 | 1193 | 9 | HLA-C*01:02 | 0.34 |
| LIDLQELGKY | 1197 | 1206 | 10 | HLA-A*01:01 | 0.34 |
| YPDKVFRSSV | 38 | 47 | 10 | HLA-B*56:01 | 0.35 |
| IAPGQTGKI | 410 | 418 | 9 | HLA-C*01:02 | 0.35 |
| YGFQPTNGVGY | 495 | 505 | 11 | HLA-C*07:01 | 0.35 |
| VYSTGSNVF | 635 | 643 | 9 | HLA-C*07:01 | 0.35 |
| TLADAGFIKQY | 827 | 837 | 11 | HLA-A*01:01 | 0.35 |
| YRFNGIGV | 904 | 911 | 8 | HLA-C*07:01 | 0.35 |
| RGWIFGTTL | 102 | 110 | 9 | HLA-C*07:01 | 0.37 |
| INITRFQTL | 233 | 241 | 9 | HLA-B*08:01 | 0.37 |
| NQKLIANQF | 919 | 927 | 9 | HLA-C*07:01 | 0.37 |
| SLIDLQELGKY | 1196 | 1206 | 11 | HLA-A*01:01 | 0.37 |
| TPINLVRDL | 208 | 216 | 9 | HLA-B*56:01 | 0.38 |
| WTAGAAAYY | 258 | 266 | 9 | HLA-A*01:01 | 0.38 |
| SALEPLVDL | 221 | 229 | 9 | HLA-C*01:02 | 0.39 |
| VLSFELLHA | 512 | 520 | 9 | HLA-A*02:01 | 0.39 |
| FPQSAPHGVV | 1052 | 1061 | 10 | HLA-B*56:01 | 0.39 |
| LPFQQFGRDIA | 560 | 570 | 11 | HLA-B*56:01 | 0.41 |
| GTNTSNQVAVLY | 601 | 612 | 12 | HLA-A*01:01 | 0.41 |
| HADQLTPTW | 625 | 633 | 9 | HLA-C*01:02 | 0.41 |
| LPPAYTNSF | 24 | 32 | 9 | HLA-B*56:01 | 0.42 |
| ARSVASQSI | 684 | 692 | 9 | HLA-C*07:01 | 0.42 |
| VLYENQKLIA | 915 | 924 | 10 | HLA-A*02:01 | 0.42 |
| VLPFNDGVYF | 83 | 92 | 10 | HLA-C*01:02 | 0.43 |
| CPFGEVFNAT | 336 | 345 | 10 | HLA-B*56:01 | 0.43 |
| **SPRRARSVA** | 680 | 688 | 9 | HLA-B*56:01 | 0.43 |
| RSFIEDLLF | 815 | 823 | 9 | HLA-C*07:01 | 0.43 |
| DLLFNKVTL | 820 | 828 | 9 | HLA-B*08:01 | 0.43 |
| LGDIAARDL | 841 | 849 | 9 | HLA-C*01:02 | 0.43 |
| TFGAGAAL | 887 | 894 | 8 | HLA-C*01:02 | 0.43 |
| VLYENQKLI | 915 | 923 | 9 | HLA-A*02:01 | 0.43 |
| LPLVSSQCV | 8 | 16 | 9 | HLA-B*56:01 | 0.44 |
| TTLDSKTQSL | 108 | 117 | 10 | HLA-C*01:02 | 0.44 |
| VLYQDVNCTEV | 610 | 620 | 11 | HLA-A*02:01 | 0.44 |
| QLPPAYTNSF | 23 | 32 | 10 | HLA-C*01:02 | 0.45 |
| GAEHVNNSY | 652 | 660 | 9 | HLA-A*01:01 | 0.45 |
| EPVLKGVKL | 1262 | 1270 | 9 | HLA-B*08:01 | 0.45 |
| WMESEFRVY | 152 | 160 | 9 | HLA-A*01:01 | 0.46 |
| QPRTFLLKY | 271 | 279 | 9 | HLA-B*56:01 | 0.46 |
| VVIGIVNNTV | 1128 | 1137 | 10 | HLA-A*02:01 | 0.46 |
| SLSSTASAL | 937 | 945 | 9 | HLA-C*01:02 | 0.47 |
| FVFLVLLPL | 2 | 10 | 9 | HLA-A*02:01 | 0.48 |
| VASQSIIAY | 687 | 695 | 9 | HLA-A*01:01 | 0.49 |
| LITGRLQSL | 996 | 1004 | 9 | HLA-B*08:01 | 0.49 |
| FVFKNIDGY | 192 | 200 | 9 | HLA-A*01:01 | 0.5 |
| LPQGFSAL | 216 | 223 | 8 | HLA-B*56:01 | 0.5 |
| KLNDLCFTNVY | 386 | 396 | 11 | HLA-A*01:01 | 0.5 |
| AQVKQIYKT | 783 | 791 | 9 | HLA-A*02:01 | 0.5 |
| LQELGKYEQY | 1200 | 1209 | 10 | HLA-A*01:01 | 0.5 |

**Table S6-2. Peptides of SARS-CoV-2 Spike predicted to bind the donors’ HLA class I molecules by MHCflurry 2.0 (Donor 2).**

| Peptide | Start | End | Length | Allele | MHCflurry presentation percentile |
|---|---|---|---|---|---|
| **YLQPRTFLL** | 269 | 277 | 9 | HLA-A*02:01 | 0 |
| **KIADYNYKL** | 417 | 425 | 9 | HLA-A*02:01 | 0 |
| RVQPTESIVRF | 319 | 329 | 11 | HLA-B*57:01 | 0.01 |
| VRFPNITNL | 327 | 335 | 9 | HLA-C*06:02 | 0.01 |
| IADYNYKL | 418 | 425 | 8 | HLA-C*05:01 | 0.01 |
| VLNDILSRL | 976 | 984 | 9 | HLA-A*02:01 | 0.01 |
| VVFLHVTYV | 1060 | 1068 | 9 | HLA-A*02:01 | 0.01 |
| VYDPLQPEL | 1137 | 1145 | 9 | HLA-C*05:01 | 0.01 |
| TEKSNIIRGW | 95 | 104 | 10 | HLA-B*44:02 | 0.02 |
| NATNVVIKV | 122 | 130 | 9 | HLA-C*06:02 | 0.02 |
| HADQLTPTW | 625 | 633 | 9 | HLA-B*57:01 | 0.02 |
| REGVFVSNGTHW | 1091 | 1102 | 12 | HLA-B*44:02 | 0.02 |
| STEKSNIIRGW | 94 | 104 | 11 | HLA-B*57:01 | 0.03 |
| TLDSKTQSL | 109 | 117 | 9 | HLA-C*05:01 | 0.03 |
| ILDITPCSF | 584 | 592 | 9 | HLA-C*05:01 | 0.04 |
| LTDEMIAQY | 865 | 873 | 9 | HLA-C*05:01 | 0.04 |
| **RLQSLQTYV** | 1000 | 1008 | 9 | HLA-A*02:01 | 0.04 |
| LPFFSNVTW | 56 | 64 | 9 | HLA-B*57:01 | 0.05 |
| KSNIIRGW | 97 | 104 | 8 | HLA-B*57:01 | 0.05 |
| REFVFKNIDGY | 190 | 200 | 11 | HLA-B*44:02 | 0.05 |
| LVDLPIGI | 226 | 233 | 8 | HLA-C*05:01 | 0.05 |
| VAIHADQLTPTW | 622 | 633 | 12 | HLA-B*57:01 | 0.05 |
| AEHVNNSY | 653 | 660 | 8 | HLA-B*44:02 | 0.05 |
| VRDPQTLEI | 576 | 584 | 9 | HLA-C*06:02 | 0.06 |
| KSNIIRGWIF | 97 | 106 | 10 | HLA-B*57:01 | 0.07 |
| **KSWMESEFRVY** | 150 | 160 | 11 | HLA-B*57:01 | 0.07 |
| VGYLQPRTF | 267 | 275 | 9 | HLA-C*06:02 | 0.07 |
| ATRFASVYAW | 344 | 353 | 10 | HLA-B*57:01 | 0.07 |
| KLNDLCFTNV | 386 | 395 | 10 | HLA-A*02:01 | 0.07 |
| RSFIEDLLF | 815 | 823 | 9 | HLA-B*57:01 | 0.07 |
| SAPHGVVFL | 1055 | 1063 | 9 | HLA-C*05:01 | 0.07 |
| MESEFRVY | 153 | 160 | 8 | HLA-B*44:02 | 0.08 |
| GEVFNATRF | 339 | 347 | 9 | HLA-B*44:02 | 0.08 |
| AEIRASANL | 1016 | 1024 | 9 | HLA-B*44:02 | 0.09 |
| ASTEKSNIIRGW | 93 | 104 | 12 | HLA-B*57:01 | 0.1 |
| TRFQTLLAL | 236 | 244 | 9 | HLA-C*06:02 | 0.1 |
| LLFNKVTLA | 821 | 829 | 9 | HLA-A*02:01 | 0.1 |
| RLDKVEAEV | 983 | 991 | 9 | HLA-C*05:01 | 0.1 |
| FIAGLIAIV | 1220 | 1228 | 9 | HLA-A*02:01 | 0.1 |
| LGDIAARDL | 841 | 849 | 9 | HLA-C*05:01 | 0.11 |
| RLDKVEAEV | 983 | 991 | 9 | HLA-A*02:01 | 0.11 |
| QELGKYEQY | 1201 | 1209 | 9 | HLA-B*44:02 | 0.11 |
| IRGDEVRQI | 402 | 410 | 9 | HLA-C*06:02 | 0.12 |
| QEVFAQVKQIY | 779 | 789 | 11 | HLA-B*44:02 | 0.12 |
| KEIDRLNEV | 1181 | 1189 | 9 | HLA-B*44:02 | 0.12 |
| AIHADQLTPTW | 623 | 633 | 11 | HLA-B*57:01 | 0.13 |
| IAIPTNFTI | 712 | 720 | 9 | HLA-B*57:01 | 0.13 |
| VTWFHAIHV | 62 | 70 | 9 | HLA-A*02:01 | 0.14 |
| FERDISTEIY | 464 | 473 | 10 | HLA-B*44:02 | 0.15 |
| RSVASQSIIAY | 685 | 695 | 11 | HLA-B*57:01 | 0.15 |

| | | | | | |
|---|---|---|---|---|---|
| SIIAYTMSL | 691 | 699 | 9 | HLA-A*02:01 | 0.15 |
| QSAPHGVVF | 1054 | 1062 | 9 | HLA-B*57:01 | 0.15 |
| **GTITSGWTF** | 880 | 888 | 9 | HLA-B*57:01 | 0.16 |
| FLPFFSNVTW | 55 | 64 | 10 | HLA-B*57:01 | 0.17 |
| VADYSVLY | 362 | 369 | 8 | HLA-C*05:01 | 0.17 |
| YRFNGIGVTQNV | 904 | 915 | 12 | HLA-C*06:02 | 0.17 |
| HLMSFPQSA | 1048 | 1056 | 9 | HLA-A*02:01 | 0.17 |
| RVYSSANNCTF | 158 | 168 | 11 | HLA-B*57:01 | 0.18 |
| YQPYRVVVL | 505 | 513 | 9 | HLA-C*06:02 | 0.18 |
| LVDLPIGINI | 226 | 235 | 10 | HLA-C*05:01 | 0.19 |
| YQDVNCTEV | 612 | 620 | 9 | HLA-C*05:01 | 0.19 |
| NSIAIPTNF | 710 | 718 | 9 | HLA-B*57:01 | 0.19 |
| YRFNGIGVTQ | 904 | 913 | 10 | HLA-C*06:02 | 0.19 |
| EGVFVSNGTHW | 1092 | 1102 | 11 | HLA-B*57:01 | 0.19 |
| NATRFASVYAW | 343 | 353 | 11 | HLA-B*57:01 | 0.2 |
| FTISVTTEI | 718 | 726 | 9 | HLA-A*02:01 | 0.2 |
| ALNTLVKQL | 958 | 966 | 9 | HLA-C*06:02 | 0.2 |
| RVDFCGKGYHL | 1039 | 1049 | 11 | HLA-C*05:01 | 0.2 |
| FVSNGTHWFV | 1095 | 1104 | 10 | HLA-A*02:01 | 0.2 |
| ITDAVDCAL | 285 | 293 | 9 | HLA-C*05:01 | 0.21 |
| TECSNLLLQY | 747 | 756 | 10 | HLA-B*44:02 | 0.21 |
| GVFVSNGTHW | 1093 | 1102 | 10 | HLA-B*57:01 | 0.21 |
| TRFASVYAW | 345 | 353 | 9 | HLA-B*57:01 | 0.22 |
| FERDISTEI | 464 | 472 | 9 | HLA-B*44:02 | 0.22 |
| **ADAGFIKQY** | 829 | 837 | 9 | HLA-B*44:02 | 0.22 |
| FQFCNDPFL | 133 | 141 | 9 | HLA-A*02:01 | 0.23 |
| SALLAGTITSGW | 875 | 886 | 12 | HLA-B*57:01 | 0.23 |
| KRFDNPVL | 77 | 84 | 8 | HLA-C*06:02 | 0.24 |
| YRLFRKSNL | 453 | 461 | 9 | HLA-C*06:02 | 0.24 |
| TTDAVRDPQTL | 572 | 582 | 11 | HLA-C*05:01 | 0.24 |
| ALLAGTITSGW | 876 | 886 | 11 | HLA-B*57:01 | 0.24 |
| VFVSNGTHW | 1094 | 1102 | 9 | HLA-B*57:01 | 0.24 |
| TLDSKTQSLL | 109 | 118 | 10 | HLA-C*05:01 | 0.25 |
| YENQKLIANQF | 917 | 927 | 11 | HLA-B*44:02 | 0.25 |
| GRLQSLQTY | 999 | 1007 | 9 | HLA-C*06:02 | 0.25 |
| QRNFYEPQI | 1106 | 1114 | 9 | HLA-C*06:02 | 0.25 |
| KRFDNPVLPF | 77 | 86 | 10 | HLA-C*06:02 | 0.26 |
| SETKCTLKSF | 297 | 306 | 10 | HLA-B*44:02 | 0.26 |
| KSFTVEKGIY | 304 | 313 | 10 | HLA-B*57:01 | 0.26 |
| MTKTSVDCTMY | 731 | 741 | 11 | HLA-B*57:01 | 0.26 |
| YKTPPIKDF | 789 | 797 | 9 | HLA-C*06:02 | 0.26 |
| KLQDVVNQNA | 947 | 956 | 10 | HLA-A*02:01 | 0.26 |
| KLPDDFTGCVI | 424 | 434 | 11 | HLA-A*02:01 | 0.27 |
| SEFRVYSSA | 155 | 163 | 9 | HLA-B*44:02 | 0.28 |
| REFVFKNIDGYF | 190 | 201 | 12 | HLA-B*44:02 | 0.28 |
| FRVQPTESI | 318 | 326 | 9 | HLA-C*06:02 | 0.28 |
| TTEILPVSM | 723 | 731 | 9 | HLA-C*05:01 | 0.28 |
| MIAQYTSAL | 869 | 877 | 9 | HLA-A*02:01 | 0.29 |
| YTNSFTRGV | 28 | 36 | 9 | HLA-A*02:01 | 0.3 |
| LFLPFFSNVTW | 54 | 64 | 11 | HLA-B*57:01 | 0.3 |
| IHADQLTPTW | 624 | 633 | 10 | HLA-B*57:01 | 0.3 |
| GKYEQYIKW | 1204 | 1212 | 9 | HLA-B*57:01 | 0.3 |
| TSNQVAVLY | 604 | 612 | 9 | HLA-B*57:01 | 0.31 |
| KTSVDCTMY | 733 | 741 | 9 | HLA-B*57:01 | 0.31 |
| IADTTDAV | 569 | 576 | 8 | HLA-C*05:01 | 0.32 |
| RDLICAQKF | 847 | 855 | 9 | HLA-B*44:02 | 0.32 |

| | | | | | |
|---|---|---|---|---|---|
| RLITGRLQSL | 995 | 1004 | 10 | HLA-A*02:01 | 0.32 |
| TEVPVAIHA | 618 | 626 | 9 | HLA-B*44:02 | 0.33 |
| VTLADAGFIKQY | 826 | 837 | 12 | HLA-B*57:01 | 0.33 |
| FAMQMAYRF | 898 | 906 | 9 | HLA-B*57:01 | 0.33 |
| AEVQIDRLI | 989 | 997 | 9 | HLA-B*44:02 | 0.33 |
| FLHVTYVPA | 1062 | 1070 | 9 | HLA-A*02:01 | 0.33 |
| EKSNIIRGW | 96 | 104 | 9 | HLA-B*57:01 | 0.34 |
| FRVQPTESIVRF | 318 | 329 | 12 | HLA-C*06:02 | 0.34 |
| LLAGTITSGW | 877 | 886 | 10 | HLA-B*57:01 | 0.34 |
| LAGTITSGW | 878 | 886 | 9 | HLA-B*57:01 | 0.34 |
| YRFNGIGV | 904 | 911 | 8 | HLA-C*06:02 | 0.34 |
| ELDSFKEEL | 1144 | 1152 | 9 | HLA-C*05:01 | 0.34 |
| LADAGFIKQY | 828 | 837 | 10 | HLA-C*05:01 | 0.35 |
| KRFDNPVLP | 77 | 85 | 9 | HLA-C*06:02 | 0.36 |
| NIDGYFKIY | 196 | 204 | 9 | HLA-C*05:01 | 0.36 |
| FTGCVIAW | 429 | 436 | 8 | HLA-B*57:01 | 0.37 |
| FEYVSQPF | 168 | 175 | 8 | HLA-B*44:02 | 0.38 |
| SYLTPGDSSSGW | 247 | 258 | 12 | HLA-B*57:01 | 0.38 |
| NRALTGIAV | 764 | 772 | 9 | HLA-C*06:02 | 0.38 |
| RLNEVAKNL | 1185 | 1193 | 9 | HLA-A*02:01 | 0.38 |
| RFDNPVLPF | 78 | 86 | 9 | HLA-C*05:01 | 0.39 |
| VLSFELLHA | 512 | 520 | 9 | HLA-A*02:01 | 0.39 |
| VEAEVQIDRL | 987 | 996 | 10 | HLA-B*44:02 | 0.39 |
| VYSTGSNVF | 635 | 643 | 9 | HLA-C*06:02 | 0.4 |
| LGDISGINA | 1166 | 1174 | 9 | HLA-C*05:01 | 0.4 |
| FEYVSQPFL | 168 | 176 | 9 | HLA-B*44:02 | 0.42 |
| RVYSTGSNVF | 634 | 643 | 10 | HLA-B*57:01 | 0.42 |
| AARDLICAQKF | 845 | 855 | 11 | HLA-B*57:01 | 0.42 |
| VLYENQKLIA | 915 | 924 | 10 | HLA-A*02:01 | 0.42 |
| KRVDFCGKGYHL | 1038 | 1049 | 12 | HLA-C*06:02 | 0.42 |
| LTPGDSSSGW | 249 | 258 | 10 | HLA-B*57:01 | 0.43 |
| ALDPLSETKCTL | 292 | 303 | 12 | HLA-C*05:01 | 0.43 |
| ARSVASQSI | 684 | 692 | 9 | HLA-C*06:02 | 0.43 |
| KRSFIEDLL | 814 | 822 | 9 | HLA-C*06:02 | 0.43 |
| VLYENQKLI | 915 | 923 | 9 | HLA-A*02:01 | 0.43 |
| VLYQDVNCTEV | 610 | 620 | 11 | HLA-A*02:01 | 0.44 |
| AEVQIDRL | 989 | 996 | 8 | HLA-B*44:02 | 0.44 |
| SAPHGVVF | 1055 | 1062 | 8 | HLA-C*05:01 | 0.44 |
| RNFYEPQII | 1107 | 1115 | 9 | HLA-C*06:02 | 0.45 |
| LPDDFTGCVIAW | 425 | 436 | 12 | HLA-B*57:01 | 0.46 |
| VVIGIVNNTV | 1128 | 1137 | 10 | HLA-A*02:01 | 0.46 |
| QYIKWPWYI | 1208 | 1216 | 9 | HLA-C*06:02 | 0.46 |
| TRTQLPPAY | 20 | 28 | 9 | HLA-C*06:02 | 0.47 |
| FVFLVLLPL | 2 | 10 | 9 | HLA-A*02:01 | 0.48 |
| GVYYHKNNKSW | 142 | 152 | 11 | HLA-B*57:01 | 0.49 |
| VEQDKNTQEVF | 772 | 782 | 11 | HLA-B*44:02 | 0.49 |
| LNDILSRL | 977 | 984 | 8 | HLA-C*05:01 | 0.49 |
| RTQLPPAYTNSF | 21 | 32 | 12 | HLA-B*57:01 | 0.5 |
| RGWIFGTTL | 102 | 110 | 9 | HLA-C*06:02 | 0.5 |
| YSKHTPINL | 204 | 212 | 9 | HLA-C*06:02 | 0.5 |
| INITRFQTL | 233 | 241 | 9 | HLA-C*06:02 | 0.5 |
| RGDEVRQI | 403 | 410 | 8 | HLA-C*05:01 | 0.5 |
| NTQEVFAQV | 777 | 785 | 9 | HLA-C*05:01 | 0.5 |
| AQVKQIYKT | 783 | 791 | 9 | HLA-A*02:01 | 0.5 |
| TVYDPLQPEL | 1136 | 1145 | 10 | HLA-C*05:01 | 0.5 |

**Table S6-3. Peptides of SARS-CoV-2 Spike predicted to bind the donors’ HLA class I molecules by MHCflurry 2.0 (Donor 3).**

| Peptide | Start | End | Length | Allele | MHCflurry presentation percentile |
| --- | --- | --- | --- | --- | --- |
| YLQPRTFLL | 269 | 277 | 9 | HLA-A*02:05 | 0 |
| **KIADYNYKL** | 417 | 425 | 9 | HLA-A*02:05 | 0 |
| VLNDILSRL | 976 | 984 | 9 | HLA-A*02:05 | 0 |
| NATNVVIKV | 122 | 130 | 9 | HLA-A*02:05 | 0.01 |
| VRFPNITNL | 327 | 335 | 9 | HLA-C*07:01 | 0.01 |
| HADQLTPTW | 625 | 633 | 9 | HLA-B*58:01 | 0.01 |
| VVFLHVTYV | 1060 | 1068 | 9 | HLA-A*02:05 | 0.01 |
| VYDPLQPEL | 1137 | 1145 | 9 | HLA-C*07:01 | 0.02 |
| RVQPTESIVRF | 319 | 329 | 11 | HLA-B*15:17 | 0.03 |
| KLNDLCFTNV | 386 | 395 | 10 | HLA-A*02:05 | 0.03 |
| EVFAQVKQIY | 780 | 789 | 10 | HLA-A*26:01 | 0.03 |
| IAIPTNFTI | 712 | 720 | 9 | HLA-B*15:17 | 0.04 |
| RSFIEDLLF | 815 | 823 | 9 | HLA-B*15:17 | 0.04 |
| RLQSLQTYV | 1000 | 1008 | 9 | HLA-A*02:05 | 0.04 |
| VRDPQTLEI | 576 | 584 | 9 | HLA-C*07:01 | 0.05 |
| LTDEMIAQY | 865 | 873 | 9 | HLA-B*15:17 | 0.05 |
| VVIGIVNNTV | 1128 | 1137 | 10 | HLA-A*02:05 | 0.05 |
| YTNSFTRGV | 28 | 36 | 9 | HLA-A*02:05 | 0.06 |
| LPFFSNVTW | 56 | 64 | 9 | HLA-B*58:01 | 0.06 |
| VTWFHAIHV | 62 | 70 | 9 | HLA-A*02:05 | 0.06 |
| TRFASVYAW | 345 | 353 | 9 | HLA-C*07:01 | 0.06 |
| YRFNGIGVTQ | 904 | 913 | 10 | HLA-C*07:01 | 0.06 |
| QSAPHGVVF | 1054 | 1062 | 9 | HLA-B*15:17 | 0.06 |
| FIAGLIAIV | 1220 | 1228 | 9 | HLA-A*02:05 | 0.06 |
| STEKSNIIRGW | 94 | 104 | 11 | HLA-B*58:01 | 0.07 |
| NTQEVFAQV | 777 | 785 | 9 | HLA-A*02:05 | 0.07 |
| KRFDNPVLP | 77 | 85 | 9 | HLA-C*07:01 | 0.08 |
| KSNIIRGW | 97 | 104 | 8 | HLA-B*58:01 | 0.08 |
| TRFQTLLAL | 236 | 244 | 9 | HLA-C*07:01 | 0.08 |
| VAIHADQLTPTW | 622 | 633 | 12 | HLA-B*58:01 | 0.08 |
| LLFNKVTLA | 821 | 829 | 9 | HLA-A*02:05 | 0.08 |
| GTITSGWTF | 880 | 888 | 9 | HLA-B*15:17 | 0.08 |
| FRVQPTESIVRF | 318 | 329 | 12 | HLA-C*07:01 | 0.09 |
| SIIAYTMSL | 691 | 699 | 9 | HLA-A*02:05 | 0.09 |
| ALNTLVKQL | 958 | 966 | 9 | HLA-A*02:05 | 0.09 |
| SVLNDILSRL | 975 | 984 | 10 | HLA-A*02:05 | 0.09 |
| FVFKNIDGY | 192 | 200 | 9 | HLA-A*26:01 | 0.1 |
| VGYLQPRTF | 267 | 275 | 9 | HLA-B*15:17 | 0.1 |
| KKFLPFQQF | 557 | 565 | 9 | HLA-C*07:01 | 0.1 |
| SAPHGVVFL | 1055 | 1063 | 9 | HLA-A*02:05 | 0.1 |
| EILDITPCSF | 583 | 592 | 10 | HLA-A*26:01 | 0.11 |
| FTISVTTEI | 718 | 726 | 9 | HLA-A*02:05 | 0.11 |
| GRLQSLQTY | 999 | 1007 | 9 | HLA-C*07:01 | 0.11 |
| YRFNGIGVTQNV | 904 | 915 | 12 | HLA-C*07:01 | 0.12 |
| HLMSFPQSA | 1048 | 1056 | 9 | HLA-A*02:05 | 0.12 |
| KEIDRLNEV | 1181 | 1189 | 9 | HLA-A*02:05 | 0.12 |
| KRFDNPVLPF | 77 | 86 | 10 | HLA-C*07:01 | 0.13 |
| TSNQVAVLY | 604 | 612 | 9 | HLA-B*15:17 | 0.13 |
| NSIAIPTNF | 710 | 718 | 9 | HLA-B*15:17 | 0.13 |
| TLDSKTQSL | 109 | 117 | 9 | HLA-A*02:05 | 0.14 |
| RSVASQSIIAY | 685 | 695 | 11 | HLA-B*15:17 | 0.14 |
| KTSVDCTMY | 733 | 741 | 9 | HLA-B*15:17 | 0.14 |
| MIAQYTSAL | 869 | 877 | 9 | HLA-A*02:05 | 0.14 |
| KRFDNPVL | 77 | 84 | 8 | HLA-C*07:01 | 0.15 |
| RLDKVEAEV | 983 | 991 | 9 | HLA-A*02:05 | 0.15 |
| RLITGRLQSL | 995 | 1004 | 10 | HLA-A*02:05 | 0.15 |
| FVSNGTHWFV | 1095 | 1104 | 10 | HLA-A*02:05 | 0.15 |
| TVYDPLQPEL | 1136 | 1145 | 10 | HLA-A*02:05 | 0.15 |

| | | | | | |
|---|---|---|---|---|---|
| RVYSSANNCTF | 158 | 168 | 11 | HLA-B*15:17 | 0.16 |
| AQVKQIYKT | 783 | 791 | 9 | HLA-A*02:05 | 0.16 |
| KRVDFCGKGYHL | 1038 | 1049 | 12 | HLA-C*07:01 | 0.16 |
| KSNIIRGWIF | 97 | 106 | 10 | HLA-B*58:01 | 0.17 |
| FQFCNDPFL | 133 | 141 | 9 | HLA-A*02:05 | 0.17 |
| ATRFASVYAW | 344 | 353 | 10 | HLA-B*58:01 | 0.17 |
| IRGDEVRQI | 402 | 410 | 9 | HLA-C*07:01 | 0.17 |
| KLQDVVNQNA | 947 | 956 | 10 | HLA-A*02:05 | 0.17 |
| QRNFYEPQI | 1106 | 1114 | 9 | HLA-C*07:01 | 0.17 |
| YRLFRKSNL | 453 | 461 | 9 | HLA-C*07:01 | 0.18 |
| VASQSIIAY | 687 | 695 | 9 | HLA-B*15:17 | 0.18 |
| NSFTRGVYY | 30 | 38 | 9 | HLA-B*15:17 | 0.19 |
| YKTPPIKDF | 789 | 797 | 9 | HLA-C*07:01 | 0.19 |
| KLIANQFNSA | 921 | 930 | 10 | HLA-A*02:05 | 0.19 |
| **QTYVTQQLI** | 1005 | 1013 | 9 | HLA-B*15:17 | 0.19 |
| SANNCTFEY | 162 | 170 | 9 | HLA-B*15:17 | 0.2 |
| KLPDDFTGCVI | 424 | 434 | 11 | HLA-A*02:05 | 0.2 |
| YVTQQLIRA | 1007 | 1015 | 9 | HLA-A*02:05 | 0.2 |
| KRVDFCGKGY | 1038 | 1047 | 10 | HLA-C*07:01 | 0.2 |
| AISSVLNDI | 972 | 980 | 9 | HLA-A*02:05 | 0.21 |
| TRTQLPPAY | 20 | 28 | 9 | HLA-C*07:01 | 0.22 |
| KSWMESEFRVY | 150 | 160 | 11 | HLA-B*15:17 | 0.22 |
| SVTTEILPV | 721 | 729 | 9 | HLA-A*02:05 | 0.22 |
| KRSFIEDLL | 814 | 822 | 9 | HLA-C*07:01 | 0.22 |
| DILSRLDKV | 979 | 987 | 9 | HLA-A*02:05 | 0.22 |
| FVSGNCDVV | 1121 | 1129 | 9 | HLA-A*02:05 | 0.22 |
| ASFSTFKCY | 372 | 380 | 9 | HLA-B*15:17 | 0.23 |
| FIEDLLFNKV | 817 | 826 | 10 | HLA-A*02:05 | 0.23 |
| SNFGAISSV | 968 | 976 | 9 | HLA-A*02:05 | 0.23 |
| RLNEVAKNL | 1185 | 1193 | 9 | HLA-A*02:05 | 0.23 |
| ASTEKSNIIRGW | 93 | 104 | 12 | HLA-B*58:01 | 0.24 |
| KLPDDFTGCV | 424 | 433 | 10 | HLA-A*02:05 | 0.25 |
| AIHADQLTPTW | 623 | 633 | 11 | HLA-B*58:01 | 0.25 |
| KSFTVEKGIY | 304 | 313 | 10 | HLA-B*15:17 | 0.26 |
| VVLSFELLHA | 511 | 520 | 10 | HLA-A*02:05 | 0.26 |
| VLSFELLHA | 512 | 520 | 9 | HLA-A*02:05 | 0.26 |
| SVASQSIIAY | 686 | 695 | 10 | HLA-A*26:01 | 0.26 |
| VLYENQKLIA | 915 | 924 | 10 | HLA-A*02:05 | 0.26 |
| YSKHTPINL | 204 | 212 | 9 | HLA-B*15:17 | 0.27 |
| SKVGGNYNY | 443 | 451 | 9 | HLA-C*07:01 | 0.27 |
| YQPYRVVVL | 505 | 513 | 9 | HLA-C*07:01 | 0.27 |
| RVYSTGSNVF | 634 | 643 | 10 | HLA-B*15:17 | 0.28 |
| EVFAQVKQI | 780 | 788 | 9 | HLA-A*26:01 | 0.28 |
| LAGTITSGW | 878 | 886 | 9 | HLA-B*58:01 | 0.28 |
| SLSSTASAL | 937 | 945 | 9 | HLA-A*02:05 | 0.28 |
| FLPFFSNVTW | 55 | 64 | 10 | HLA-B*58:01 | 0.29 |
| NRALTGIAV | 764 | 772 | 9 | HLA-C*07:01 | 0.29 |
| VLYENQKLI | 915 | 923 | 9 | HLA-A*02:05 | 0.29 |
| FKNLREFVF | 186 | 194 | 9 | HLA-C*07:01 | 0.3 |
| WTAGAAAYY | 258 | 266 | 9 | HLA-A*26:01 | 0.3 |
| FRVQPTESI | 318 | 326 | 9 | HLA-C*07:01 | 0.3 |
| ELLHAPATV | 516 | 524 | 9 | HLA-A*02:05 | 0.3 |
| SQSIIAYTM | 689 | 697 | 9 | HLA-A*02:05 | 0.3 |
| SIAIPTNFTI | 711 | 720 | 10 | HLA-A*02:05 | 0.3 |
| IITTDNTFV | 1114 | 1122 | 9 | HLA-A*02:05 | 0.3 |
| FVFLVLLPL | 2 | 10 | 9 | HLA-A*02:05 | 0.31 |
| YQDVNCTEV | 612 | 620 | 9 | HLA-A*02:05 | 0.31 |
| RVYSTGSNV | 634 | 642 | 9 | HLA-A*02:05 | 0.31 |
| KRSFIEDLLF | 814 | 823 | 10 | HLA-C*07:01 | 0.31 |
| FAMQMAYRF | 898 | 906 | 9 | HLA-B*15:17 | 0.31 |
| LQTYVTQQL | 1004 | 1012 | 9 | HLA-A*02:05 | 0.31 |
| GVFVSNGTHW | 1093 | 1102 | 10 | HLA-B*58:01 | 0.31 |
| LQYGSFCTQL | 754 | 763 | 10 | HLA-A*02:05 | 0.32 |
| LLALHRSYL | 241 | 249 | 9 | HLA-A*02:05 | 0.33 |

| | | | | | |
|---|---|---|---|---|---|
| LIANQFNSA | 922 | 930 | 9 | HLA-A*02:05 | 0.33 |
| VSNGTHWFV | 1096 | 1104 | 9 | HLA-A*02:05 | 0.33 |
| SVVNIQKEI | 1175 | 1183 | 9 | HLA-A*02:05 | 0.33 |
| YIWLGFIAGL | 1215 | 1224 | 10 | HLA-A*02:05 | 0.33 |
| ITSGWTFGA | 882 | 890 | 9 | HLA-A*02:05 | 0.34 |
| WTFGAGAAL | 886 | 894 | 9 | HLA-A*02:05 | 0.34 |
| LQIPFAMQM | 894 | 902 | 9 | HLA-A*02:05 | 0.34 |
| FLHVTYVPA | 1062 | 1070 | 9 | HLA-A*02:05 | 0.34 |
| YGFQPTNGVGY | 495 | 505 | 11 | HLA-C*07:01 | 0.35 |
| VYSTGSNVF | 635 | 643 | 9 | HLA-C*07:01 | 0.35 |
| FTISVTTEIL | 718 | 727 | 10 | HLA-A*02:05 | 0.35 |
| YRFNGIGV | 904 | 911 | 8 | HLA-C*07:01 | 0.35 |
| SALGKLQDV | 943 | 951 | 9 | HLA-A*02:05 | 0.35 |
| YTNSFTRGVY | 28 | 37 | 10 | HLA-B*15:17 | 0.36 |
| NLNESLIDL | 1192 | 1200 | 9 | HLA-A*02:05 | 0.36 |
| FVFLVLLPLV | 2 | 11 | 10 | HLA-A*02:05 | 0.37 |
| STQDLFLPF | 50 | 58 | 9 | HLA-B*15:17 | 0.37 |
| RGWIFGTTL | 102 | 110 | 9 | HLA-C*07:01 | 0.37 |
| QLNRALTGI | 762 | 770 | 9 | HLA-A*02:05 | 0.37 |
| NQKLIANQF | 919 | 927 | 9 | HLA-C*07:01 | 0.37 |
| KNIDGYFKI | 195 | 203 | 9 | HLA-A*02:05 | 0.38 |
| MIAQYTSALL | 869 | 878 | 10 | HLA-A*02:05 | 0.38 |
| VLHSTQDLFL | 47 | 56 | 10 | HLA-A*02:05 | 0.39 |
| AIPTNFTISV | 713 | 722 | 10 | HLA-A*02:05 | 0.39 |
| FTGCVIAW | 429 | 436 | 8 | HLA-B*58:01 | 0.4 |
| TSVDCTMYI | 734 | 742 | 9 | HLA-A*02:05 | 0.4 |
| LITGRLQSL | 996 | 1004 | 9 | HLA-A*02:05 | 0.4 |
| KSFTVEKGI | 304 | 312 | 9 | HLA-B*15:17 | 0.41 |
| EMIAQYTSA | 868 | 876 | 9 | HLA-A*02:05 | 0.41 |
| STASALGKL | 940 | 948 | 9 | HLA-A*02:05 | 0.41 |
| GLIAIVMVTI | 1223 | 1232 | 10 | HLA-A*02:05 | 0.41 |
| FTNVYADSF | 392 | 400 | 9 | HLA-B*15:17 | 0.42 |
| RVVVLSFEL | 509 | 517 | 9 | HLA-A*02:05 | 0.42 |
| ARSVASQSI | 684 | 692 | 9 | HLA-C*07:01 | 0.42 |
| MAYRFNGIGV | 902 | 911 | 10 | HLA-A*02:05 | 0.42 |
| NVVIKVCEF | 125 | 133 | 9 | HLA-A*26:01 | 0.43 |
| VSQPFLMDL | 171 | 179 | 9 | HLA-B*15:17 | 0.43 |
| AAAYYVGYL | 262 | 270 | 9 | HLA-A*02:05 | 0.43 |
| LIVNNATNV | 118 | 126 | 9 | HLA-A*02:05 | 0.44 |
| YSSANNCTF | 160 | 168 | 9 | HLA-B*15:17 | 0.44 |
| LTPGDSSSGW | 249 | 258 | 10 | HLA-B*58:01 | 0.44 |
| FQPTNGVGY | 497 | 505 | 9 | HLA-C*07:01 | 0.44 |
| WTAGAAAYYV | 258 | 267 | 10 | HLA-A*02:05 | 0.45 |
| **FTVEKGIYQT** | 306 | 315 | 10 | HLA-A*02:05 | 0.45 |
| GIYQTSNFRV | 311 | 320 | 10 | HLA-A*02:05 | 0.45 |
| FRVQPTESIVR | 318 | 328 | 11 | HLA-C*07:01 | 0.45 |
| FVIRGDEVRQI | 400 | 410 | 11 | HLA-A*02:05 | 0.46 |
| MTKTSVDCTMY | 731 | 741 | 11 | HLA-B*15:17 | 0.46 |
| VIGIVNNTV | 1129 | 1137 | 9 | HLA-A*02:05 | 0.46 |
| SANNCTFEYV | 162 | 171 | 10 | HLA-A*02:05 | 0.47 |
| YRVVVLSF | 508 | 515 | 8 | HLA-C*07:01 | 0.47 |
| QLSSNFGAI | 965 | 973 | 9 | HLA-A*02:05 | 0.47 |
| RFDNPVLPF | 78 | 86 | 9 | HLA-C*07:01 | 0.48 |
| TTLDSKTQSL | 108 | 117 | 10 | HLA-A*02:05 | 0.48 |
| NVYADSFVI | 394 | 402 | 9 | HLA-A*02:05 | 0.48 |
| FERDISTEI | 464 | 472 | 9 | HLA-A*02:05 | 0.48 |
| ILDITPCSF | 584 | 592 | 9 | HLA-C*07:01 | 0.48 |
| GVVFLHVTYV | 1059 | 1068 | 10 | HLA-A*02:05 | 0.48 |
| VFVSNGTHW | 1094 | 1102 | 9 | HLA-B*58:01 | 0.48 |
| LIAIVMVTI | 1224 | 1232 | 9 | HLA-A*02:05 | 0.48 |
| YVSQPFLMDL | 170 | 179 | 10 | HLA-A*02:05 | 0.5 |
| FSTFKCYGV | 374 | 382 | 9 | HLA-A*02:05 | 0.5 |
| **EVFNATRFASVY** | 340 | 351 | 12 | HLA-A*26:01 | 0.8 |
| **CVADYSVLY** | 361 | 369 | 9 | HLA-A*26:01 | 0.59 |

**Table S6-4. Peptides of SARS-CoV-2 Spike predicted to bind the donors’ HLA class I molecules by MHCflurry 2.0 (Donor 4).**

| Peptide | Start | End | Length | Allele | MHCflurry presentation percentile |
| --- | --- | --- | --- | --- | --- |
| YLQPRTFLL | 269 | 277 | 9 | HLA-A*02:01 | 0 |
| KIADYNYKL | 417 | 425 | 9 | HLA-A*02:01 | 0 |
| LPFNDGVYF | 84 | 92 | 9 | HLA-B*35:01 | 0.01 |
| QPTESIVRF | 321 | 329 | 9 | HLA-B*35:01 | 0.01 |
| VLNDILSRL | 976 | 984 | 9 | HLA-A*02:01 | 0.01 |
| VVFLHVTYV | 1060 | 1068 | 9 | HLA-A*02:01 | 0.01 |
| GTHWFVTQR | 1099 | 1107 | 9 | HLA-A*11:01 | 0.01 |
| VYDPLQPEL | 1137 | 1145 | 9 | HLA-C*04:01 | 0.01 |
| LPFFSNVTW | 56 | 64 | 9 | HLA-B*35:01 | 0.02 |
| **NATNVVIKV** | 122 | 130 | 9 | HLA-B*51:01 | 0.02 |
| IPFAMQMAY | 896 | 904 | 9 | HLA-B*35:01 | 0.02 |
| SVYAWNRKR | 349 | 357 | 9 | HLA-A*11:01 | 0.03 |
| **IPIGAGICASY** | 664 | 674 | 11 | HLA-B*35:01 | 0.03 |
| IPIGAGICA | 664 | 672 | 9 | HLA-B*35:01 | 0.03 |
| RSFIEDLLFNK | 815 | 825 | 11 | HLA-A*11:01 | 0.03 |
| IADYNYKL | 418 | 425 | 8 | HLA-C*04:01 | 0.04 |
| IPTNFTISV | 714 | 722 | 9 | HLA-B*51:01 | 0.04 |
| EILPVSMTK | 725 | 733 | 9 | HLA-A*11:01 | 0.04 |
| EVFAQVKQIYK | 780 | 790 | 11 | HLA-A*11:01 | 0.04 |
| RLQSLQTYV | 1000 | 1008 | 9 | HLA-A*02:01 | 0.04 |
| TLDSKTQSL | 109 | 117 | 9 | HLA-C*04:01 | 0.05 |
| DPFLGVYY | 138 | 145 | 8 | HLA-B*35:01 | 0.05 |
| ILDITPCSF | 584 | 592 | 9 | HLA-C*04:01 | 0.05 |
| VTYVPAQEK | 1065 | 1073 | 9 | HLA-A*11:01 | 0.05 |
| QPRTFLLKY | 271 | 279 | 9 | HLA-B*35:01 | 0.06 |
| KPFERDISTEIY | 462 | 473 | 12 | HLA-B*35:01 | 0.06 |
| VYSTGSNVF | 635 | 643 | 9 | HLA-C*14:02 | 0.06 |
| VFAQVKQIY | 781 | 789 | 9 | HLA-C*14:02 | 0.06 |
| GVYYPDKVFR | 35 | 44 | 10 | HLA-A*11:01 | 0.07 |
| KLNDLCFTNV | 386 | 395 | 10 | HLA-A*02:01 | 0.07 |
| NYNYLYRLF | 448 | 456 | 9 | HLA-C*14:02 | 0.07 |
| VRDPQTLEI | 576 | 584 | 9 | HLA-C*04:01 | 0.07 |
| VASQSIIAY | 687 | 695 | 9 | HLA-B*35:01 | 0.07 |
| IAIPTNFTI | 712 | 720 | 9 | HLA-B*51:01 | 0.07 |
| QSAPHGVVF | 1054 | 1062 | 9 | HLA-B*35:01 | 0.07 |
| TLKSFTVEK | 302 | 310 | 9 | HLA-A*11:01 | 0.08 |
| SANNCTFEY | 162 | 170 | 9 | HLA-B*35:01 | 0.09 |
| VGYLQPRTF | 267 | 275 | 9 | HLA-C*14:02 | 0.09 |
| YFPLQSYGF | 489 | 497 | 9 | HLA-C*14:02 | 0.09 |
| TLADAGFIK | 827 | 835 | 9 | HLA-A*11:01 | 0.09 |
| GVYFASTEK | 89 | 97 | 9 | HLA-A*11:01 | 0.1 |
| NATRFASVY | 343 | 351 | 9 | HLA-B*35:01 | 0.1 |
| LLFNKVTLA | 821 | 829 | 9 | HLA-A*02:01 | 0.1 |
| FIAGLIAIV | 1220 | 1228 | 9 | HLA-A*02:01 | 0.1 |
| LPIGINITRF | 229 | 238 | 10 | HLA-B*35:01 | 0.11 |
| NSASFSTFK | 370 | 378 | 9 | HLA-A*11:01 | 0.11 |
| SVLNDILSR | 975 | 983 | 9 | HLA-A*11:01 | 0.11 |
| RLDKVEAEV | 983 | 991 | 9 | HLA-A*02:01 | 0.11 |
| FPQSAPHGVVF | 1052 | 1062 | 11 | HLA-B*35:01 | 0.11 |
| FVFKNIDGY | 192 | 200 | 9 | HLA-B*35:01 | 0.12 |
| FVFKNIDGYFK | 192 | 202 | 11 | HLA-A*11:01 | 0.12 |
| HADQLTPTW | 625 | 633 | 9 | HLA-B*35:01 | 0.13 |
| VTLADAGFIK | 826 | 835 | 10 | HLA-A*11:01 | 0.13 |
| LTDEMIAQY | 865 | 873 | 9 | HLA-B*35:01 | 0.13 |
| LPPAYTNSF | 24 | 32 | 9 | HLA-B*35:01 | 0.14 |
| VTWFHAIHV | 62 | 70 | 9 | HLA-A*02:01 | 0.14 |
| VRFPNITNL | 327 | 335 | 9 | HLA-C*14:02 | 0.14 |
| TPCNGVEGFNCY | 478 | 489 | 12 | HLA-B*35:01 | 0.14 |

| | | | | | |
|---|---|---|---|---|---|
| FAQVKQIYK | 782 | 790 | 9 | HLA-A*11:01 | 0.14 |
| QYIKWPWYI | 1208 | 1216 | 9 | HLA-C*14:02 | 0.14 |
| SIIAYTMSL | 691 | 699 | 9 | HLA-A*02:01 | 0.15 |
| QIYKTPPIK | 787 | 795 | 9 | HLA-A*11:01 | 0.15 |
| AQALNTLVK | 956 | 964 | 9 | HLA-A*11:01 | 0.15 |
| SAPHGVVFL | 1055 | 1063 | 9 | HLA-C*04:01 | 0.15 |
| EYVSQPFLM | 169 | 177 | 9 | HLA-C*14:02 | 0.16 |
| GYQPYRVVV | 504 | 512 | 9 | HLA-C*14:02 | 0.16 |
| YYPDKVFRSSV | 37 | 47 | 11 | HLA-C*14:02 | 0.17 |
| TFEYVSQPF | 167 | 175 | 9 | HLA-C*14:02 | 0.17 |
| RQIAPGQTGK | 408 | 417 | 10 | HLA-A*11:01 | 0.17 |
| NQFNSAIGK | 925 | 933 | 9 | HLA-A*11:01 | 0.17 |
| HLMSFPQSA | 1048 | 1056 | 9 | HLA-A*02:01 | 0.17 |
| IAIVMVTI | 1225 | 1232 | 8 | HLA-B*51:01 | 0.17 |
| SWMESEFRVY | 151 | 160 | 10 | HLA-C*14:02 | 0.19 |
| TFGAGAAL | 887 | 894 | 8 | HLA-C*14:02 | 0.19 |
| VFVSNGTHW | 1094 | 1102 | 9 | HLA-C*14:02 | 0.19 |
| YYVGYLQPRTF | 265 | 275 | 11 | HLA-C*14:02 | 0.2 |
| FTISVTTEI | 718 | 726 | 9 | HLA-A*02:01 | 0.2 |
| FVSNGTHWFV | 1095 | 1104 | 10 | HLA-A*02:01 | 0.2 |
| LGDIAARDL | 841 | 849 | 9 | HLA-C*04:01 | 0.21 |
| YQPYRVVVL | 505 | 513 | 9 | HLA-C*14:02 | 0.22 |
| NASVVNIQK | 1173 | 1181 | 9 | HLA-A*11:01 | 0.22 |
| RFDNPVLPF | 78 | 86 | 9 | HLA-C*04:01 | 0.23 |
| FQFCNDPFL | 133 | 141 | 9 | HLA-A*02:01 | 0.23 |
| KSNLKPFER | 458 | 466 | 9 | HLA-A*11:01 | 0.23 |
| DAVRDPQTL | 574 | 582 | 9 | HLA-B*51:01 | 0.23 |
| VFQTRAGCL | 642 | 650 | 9 | HLA-C*14:02 | 0.23 |
| ASANLAATK | 1020 | 1028 | 9 | HLA-A*11:01 | 0.23 |
| ALNTLVKQL | 958 | 966 | 9 | HLA-A*02:01 | 0.24 |
| GYLQPRTFL | 268 | 276 | 9 | HLA-C*14:02 | 0.25 |
| LPIGINITR | 229 | 237 | 9 | HLA-B*35:01 | 0.26 |
| LPDPSKPSKRSF | 806 | 817 | 12 | HLA-B*35:01 | 0.26 |
| KLQDVVNQNA | 947 | 956 | 10 | HLA-A*02:01 | 0.26 |
| FPREGVFV | 1089 | 1096 | 8 | HLA-B*51:01 | 0.26 |
| IYSKHTPINL | 203 | 212 | 10 | HLA-C*14:02 | 0.27 |
| KLPDDFTGCVI | 424 | 434 | 11 | HLA-A*02:01 | 0.27 |
| GYQPYRVVVL | 504 | 513 | 10 | HLA-C*14:02 | 0.27 |
| QPYRVVVL | 506 | 513 | 8 | HLA-B*51:01 | 0.27 |
| TSNQVAVLY | 604 | 612 | 9 | HLA-B*35:01 | 0.27 |
| QYGSFCTQL | 755 | 763 | 9 | HLA-C*14:02 | 0.27 |
| ILPDPSKPSK | 805 | 814 | 10 | HLA-A*11:01 | 0.27 |
| APHGVVFLH | 1056 | 1064 | 9 | HLA-B*35:01 | 0.27 |
| YYPDKVFRSS | 37 | 46 | 10 | HLA-C*14:02 | 0.28 |
| YLQPRTFLLK | 269 | 278 | 10 | HLA-A*11:01 | 0.28 |
| RVQPTESIVR | 319 | 328 | 10 | HLA-A*11:01 | 0.28 |
| NPVLPFNDGVYF | 81 | 92 | 12 | HLA-B*35:01 | 0.29 |
| GVYYHKNNK | 142 | 150 | 9 | HLA-A*11:01 | 0.29 |
| RFPNITNL | 328 | 335 | 8 | HLA-C*14:02 | 0.29 |
| RLFRKSNLK | 454 | 462 | 9 | HLA-A*11:01 | 0.29 |
| YGFQPTNGVGY | 495 | 505 | 11 | HLA-B*35:01 | 0.29 |
| MIAQYTSAL | 869 | 877 | 9 | HLA-A*02:01 | 0.29 |
| IGIVNNTVY | 1130 | 1138 | 9 | HLA-B*35:01 | 0.29 |
| VYDPLQPELDSF | 1137 | 1148 | 12 | HLA-C*04:01 | 0.29 |
| YTNSFTRGV | 28 | 36 | 9 | HLA-A*02:01 | 0.3 |
| EVFAQVKQI | 780 | 788 | 9 | HLA-B*51:01 | 0.3 |
| FAMQMAYRF | 898 | 906 | 9 | HLA-B*35:01 | 0.3 |
| FYEPQIITT | 1109 | 1117 | 9 | HLA-C*04:01 | 0.3 |
| STGSNVFQTR | 637 | 646 | 10 | HLA-A*11:01 | 0.31 |
| KEIDRLNEV | 1181 | 1189 | 9 | HLA-A*02:01 | 0.31 |
| GIYQTSNFR | 311 | 319 | 9 | HLA-A*11:01 | 0.32 |
| GFQPTNGVGY | 496 | 505 | 10 | HLA-C*14:02 | 0.32 |
| YQDVNCTEV | 612 | 620 | 9 | HLA-A*02:01 | 0.32 |
| IYKTPPIKDF | 788 | 797 | 10 | HLA-C*14:02 | 0.32 |

| | | | | | |
|---|---|---|---|---|---|
| RLITGRLQSL | 995 | 1004 | 10 | HLA-A*02:01 | 0.32 |
| SFKEELDKY | 1147 | 1155 | 9 | HLA-C*14:02 | 0.32 |
| VFKNIDGYF | 193 | 201 | 9 | HLA-C*14:02 | 0.33 |
| TPCNGVEGF | 478 | 486 | 9 | HLA-B*35:01 | 0.33 |
| AARDLICAQK | 845 | 854 | 10 | HLA-A*11:01 | 0.33 |
| FLHVTYVPA | 1062 | 1070 | 9 | HLA-A*02:01 | 0.33 |
| CPFGEVFNATRF | 336 | 347 | 12 | HLA-B*35:01 | 0.34 |
| LYNSASFSTF | 368 | 377 | 10 | HLA-C*14:02 | 0.34 |
| FQPTNGVGY | 497 | 505 | 9 | HLA-C*14:02 | 0.34 |
| VYYPDKVF | 36 | 43 | 8 | HLA-C*14:02 | 0.35 |
| CTLKSFTVEK | 301 | 310 | 10 | HLA-A*11:01 | 0.35 |
| NSFTRGVYY | 30 | 38 | 9 | HLA-B*35:01 | 0.36 |
| LPDDFTGCVIAW | 425 | 436 | 12 | HLA-B*35:01 | 0.36 |
| CYGVSPTKL | 379 | 387 | 9 | HLA-C*14:02 | 0.37 |
| FPLQSYGF | 490 | 497 | 8 | HLA-B*35:01 | 0.37 |
| MTSCCSCLK | 1237 | 1245 | 9 | HLA-A*11:01 | 0.37 |
| YYPDKVFRSSVL | 37 | 48 | 12 | HLA-C*14:02 | 0.38 |
| NSIAIPTNF | 710 | 718 | 9 | HLA-B*35:01 | 0.38 |
| EVFAQVKQIY | 780 | 789 | 10 | HLA-B*35:01 | 0.38 |
| RLNEVAKNL | 1185 | 1193 | 9 | HLA-A*02:01 | 0.38 |
| IVNNATNVVIK | 119 | 129 | 11 | HLA-A*11:01 | 0.39 |
| DGYFKIYSK | 198 | 206 | 9 | HLA-A*11:01 | 0.39 |
| QIAPGQTGK | 409 | 417 | 9 | HLA-A*11:01 | 0.39 |
| CYFPLQSY | 488 | 495 | 8 | HLA-C*14:02 | 0.39 |
| VLSFELLHA | 512 | 520 | 9 | HLA-A*02:01 | 0.39 |
| IGAGICASY | 666 | 674 | 9 | HLA-B*35:01 | 0.39 |
| NPVLPFNDGVY | 81 | 91 | 11 | HLA-B*35:01 | 0.4 |
| QILPDPSKPSK | 804 | 814 | 11 | HLA-A*11:01 | 0.4 |
| SSTASALGK | 939 | 947 | 9 | HLA-A*11:01 | 0.4 |
| SAPHGVVF | 1055 | 1062 | 8 | HLA-C*14:02 | 0.4 |
| GINASVVNIQK | 1171 | 1181 | 11 | HLA-A*11:01 | 0.4 |
| LVDLPIGI | 226 | 233 | 8 | HLA-C*04:01 | 0.41 |
| SLIDLQELGK | 1196 | 1205 | 10 | HLA-A*11:01 | 0.41 |
| KSTNLVKNK | 529 | 537 | 9 | HLA-A*11:01 | 0.42 |
| LGAENSVAY | 699 | 707 | 9 | HLA-B*35:01 | 0.42 |
| VLYENQKLIA | 915 | 924 | 10 | HLA-A*02:01 | 0.42 |
| RASANLAATK | 1019 | 1028 | 10 | HLA-A*11:01 | 0.42 |
| FPQSAPHGV | 1052 | 1060 | 9 | HLA-B*51:01 | 0.42 |
| KVTLADAGFIK | 825 | 835 | 11 | HLA-A*11:01 | 0.43 |
| VLYENQKLI | 915 | 923 | 9 | HLA-A*02:01 | 0.43 |
| DILSRLDKV | 979 | 987 | 9 | HLA-B*51:01 | 0.43 |
| YYPDKVFRS | 37 | 45 | 9 | HLA-C*14:02 | 0.44 |
| VLYQDVNCTEV | 610 | 620 | 11 | HLA-A*02:01 | 0.44 |
| SAPHGVVFL | 1055 | 1063 | 9 | HLA-A*02:01 | 0.44 |
| SVASQSIIAY | 686 | 695 | 10 | HLA-B*35:01 | 0.45 |
| APHGVVFLHVTY | 1056 | 1067 | 12 | HLA-B*35:01 | 0.45 |
| YYVGYLQPR | 265 | 273 | 9 | HLA-C*14:02 | 0.46 |
| ASVYAWNRK | 348 | 356 | 9 | HLA-A*11:01 | 0.46 |
| APGQTGKIADY | 411 | 421 | 11 | HLA-B*35:01 | 0.46 |
| NGVEGFNCY | 481 | 489 | 9 | HLA-B*35:01 | 0.46 |
| SFPQSAPHGVVF | 1051 | 1062 | 12 | HLA-C*14:02 | 0.46 |
| VVIGIVNNTV | 1128 | 1137 | 10 | HLA-A*02:01 | 0.46 |
| GFIAGLIAI | 1219 | 1227 | 9 | HLA-C*14:02 | 0.46 |
| LFLPFFSNV | 54 | 62 | 9 | HLA-C*14:02 | 0.47 |
| ELDSFKEEL | 1144 | 1152 | 9 | HLA-C*04:01 | 0.47 |
| FVFLVLLPL | 2 | 10 | 9 | HLA-A*02:01 | 0.48 |
| ITDAVDCAL | 285 | 293 | 9 | HLA-C*04:01 | 0.48 |
| VPVAIHADQL | 620 | 629 | 10 | HLA-B*35:01 | 0.48 |
| VFAQVKQIYK | 781 | 790 | 10 | HLA-A*11:01 | 0.48 |
| TLDSKTQSLL | 109 | 118 | 10 | HLA-C*04:01 | 0.49 |
| STFKCYGVSPTK | 375 | 386 | 12 | HLA-A*11:01 | 0.5 |
| GSFCTQLNR | 757 | 765 | 9 | HLA-A*11:01 | 0.5 |
| AQVKQIYKT | 783 | 791 | 9 | HLA-A*02:01 | 0.5 |

**Table S6-5. Peptides of SARS-CoV-2 Spike predicted to bind the donors’ HLA class I molecules by MHCflurry 2.0 (Donor 5).**

| Peptide | Start | End | Length | Allele | MHCflurry presentation percentile |
|---|---|---|---|---|---|
| YLQPRTFLL | 269 | 277 | 9 | HLA-A*02:05 | 0 |
| KIADYNYKL | 417 | 425 | 9 | HLA-A*02:05 | 0 |
| VLNDILSRL | 976 | 984 | 9 | HLA-A*02:05 | 0 |
| NATNVVIKV | 122 | 130 | 9 | HLA-A*02:05 | 0.01 |
| VRFPNITNL | 327 | 335 | 9 | HLA-C*07:01 | 0.01 |
| HADQLTPTW | 625 | 633 | 9 | HLA-B*58:01 | 0.01 |
| VVFLHVTYV | 1060 | 1068 | 9 | HLA-A*02:05 | 0.01 |
| VYDPLQPEL | 1137 | 1145 | 9 | HLA-C*07:01 | 0.02 |
| RVQPTESIVRF | 319 | 329 | 11 | HLA-B*15:17 | 0.03 |
| KLNDLCFTNV | 386 | 395 | 10 | HLA-A*02:05 | 0.03 |
| EVFAQVKQIY | 780 | 789 | 10 | HLA-A*26:01 | 0.03 |
| IAIPTNFTI | 712 | 720 | 9 | HLA-B*15:17 | 0.04 |
| RSFIEDLLF | 815 | 823 | 9 | HLA-B*15:17 | 0.04 |
| RLQSLQTYV | 1000 | 1008 | 9 | HLA-A*02:05 | 0.04 |
| VRDPQTLEI | 576 | 584 | 9 | HLA-C*07:01 | 0.05 |
| LTDEMIAQY | 865 | 873 | 9 | HLA-B*15:17 | 0.05 |
| VVIGIVNNTV | 1128 | 1137 | 10 | HLA-A*02:05 | 0.05 |
| YTNSFTRGV | 28 | 36 | 9 | HLA-A*02:05 | 0.06 |
| LPFFSNVTW | 56 | 64 | 9 | HLA-B*58:01 | 0.06 |
| VTWFHAIHV | 62 | 70 | 9 | HLA-A*02:05 | 0.06 |
| TRFASVYAW | 345 | 353 | 9 | HLA-C*07:01 | 0.06 |
| YRFNGIGVTQ | 904 | 913 | 10 | HLA-C*07:01 | 0.06 |
| QSAPHGVVF | 1054 | 1062 | 9 | HLA-B*15:17 | 0.06 |
| FIAGLIAIV | 1220 | 1228 | 9 | HLA-A*02:05 | 0.06 |
| STEKSNIIRGW | 94 | 104 | 11 | HLA-B*58:01 | 0.07 |
| NTQEVFAQV | 777 | 785 | 9 | HLA-A*02:05 | 0.07 |
| KRFDNPVLP | 77 | 85 | 9 | HLA-C*07:01 | 0.08 |
| KSNIIRGW | 97 | 104 | 8 | HLA-B*58:01 | 0.08 |
| TRFQTLLAL | 236 | 244 | 9 | HLA-C*07:01 | 0.08 |
| VAIHADQLTPTW | 622 | 633 | 12 | HLA-B*58:01 | 0.08 |
| LLFNKVTLA | 821 | 829 | 9 | HLA-A*02:05 | 0.08 |
| GTITSGWTF | 880 | 888 | 9 | HLA-B*15:17 | 0.08 |
| FRVQPTESIVRF | 318 | 329 | 12 | HLA-C*07:01 | 0.09 |
| SIIAYTMSL | 691 | 699 | 9 | HLA-A*02:05 | 0.09 |
| ALNTLVKQL | 958 | 966 | 9 | HLA-A*02:05 | 0.09 |
| SVLNDILSRL | 975 | 984 | 10 | HLA-A*02:05 | 0.09 |
| FVFKNIDGY | 192 | 200 | 9 | HLA-A*26:01 | 0.1 |
| VGYLQPRTF | 267 | 275 | 9 | HLA-B*15:17 | 0.1 |
| KKFLPFQQF | 557 | 565 | 9 | HLA-C*07:01 | 0.1 |
| SAPHGVVFL | 1055 | 1063 | 9 | HLA-A*02:05 | 0.1 |
| EILDITPCSF | 583 | 592 | 10 | HLA-A*26:01 | 0.11 |
| FTISVTTEI | 718 | 726 | 9 | HLA-A*02:05 | 0.11 |
| GRLQSLQTY | 999 | 1007 | 9 | HLA-C*07:01 | 0.11 |
| YRFNGIGVTQNV | 904 | 915 | 12 | HLA-C*07:01 | 0.12 |
| HLMSFPQSA | 1048 | 1056 | 9 | HLA-A*02:05 | 0.12 |
| KEIDRLNEV | 1181 | 1189 | 9 | HLA-A*02:05 | 0.12 |
| KRFDNPVLPF | 77 | 86 | 10 | HLA-C*07:01 | 0.13 |
| TSNQVAVLY | 604 | 612 | 9 | HLA-B*15:17 | 0.13 |
| NSIAIPTNF | 710 | 718 | 9 | HLA-B*15:17 | 0.13 |
| TLDSKTQSL | 109 | 117 | 9 | HLA-A*02:05 | 0.14 |
| RSVASQSIIAY | 685 | 695 | 11 | HLA-B*15:17 | 0.14 |
| KTSVDCTMY | 733 | 741 | 9 | HLA-B*15:17 | 0.14 |
| MIAQYTSAL | 869 | 877 | 9 | HLA-A*02:05 | 0.14 |
| KRFDNPVL | 77 | 84 | 8 | HLA-C*07:01 | 0.15 |
| RLDKVEAEV | 983 | 991 | 9 | HLA-A*02:05 | 0.15 |
| RLITGRLQSL | 995 | 1004 | 10 | HLA-A*02:05 | 0.15 |
| FVSNGTHWFV | 1095 | 1104 | 10 | HLA-A*02:05 | 0.15 |
| TVYDPLQPEL | 1136 | 1145 | 10 | HLA-A*02:05 | 0.15 |

| | | | | | |
|---|---|---|---|---|---|
| RVYSSANNCTF | 158 | 168 | 11 | HLA-B*15:17 | 0.16 |
| AQVKQIYKT | 783 | 791 | 9 | HLA-A*02:05 | 0.16 |
| KRVDFCGKGYHL | 1038 | 1049 | 12 | HLA-C*07:01 | 0.16 |
| KSNIIRGWIF | 97 | 106 | 10 | HLA-B*58:01 | 0.17 |
| FQFCNDPFL | 133 | 141 | 9 | HLA-A*02:05 | 0.17 |
| ATRFASVYAW | 344 | 353 | 10 | HLA-B*58:01 | 0.17 |
| IRGDEVRQI | 402 | 410 | 9 | HLA-C*07:01 | 0.17 |
| KLQDVVNQNA | 947 | 956 | 10 | HLA-A*02:05 | 0.17 |
| QRNFYEPQI | 1106 | 1114 | 9 | HLA-C*07:01 | 0.17 |
| YRLFRKSNL | 453 | 461 | 9 | HLA-C*07:01 | 0.18 |
| VASQSIIAY | 687 | 695 | 9 | HLA-B*15:17 | 0.18 |
| NSFTRGVYY | 30 | 38 | 9 | HLA-B*15:17 | 0.19 |
| YKTPPIKDF | 789 | 797 | 9 | HLA-C*07:01 | 0.19 |
| KLIANQFNSA | 921 | 930 | 10 | HLA-A*02:05 | 0.19 |
| **QTYVTQQLI** | 1005 | 1013 | 9 | HLA-B*15:17 | 0.19 |
| SANNCTFEY | 162 | 170 | 9 | HLA-B*15:17 | 0.2 |
| KLPDDFTGCVI | 424 | 434 | 11 | HLA-A*02:05 | 0.2 |
| YVTQQLIRA | 1007 | 1015 | 9 | HLA-A*02:05 | 0.2 |
| KRVDFCGKGY | 1038 | 1047 | 10 | HLA-C*07:01 | 0.2 |
| AISSVLNDI | 972 | 980 | 9 | HLA-A*02:05 | 0.21 |
| TRTQLPPAY | 20 | 28 | 9 | HLA-C*07:01 | 0.22 |
| KSWMESEFRVY | 150 | 160 | 11 | HLA-B*15:17 | 0.22 |
| SVTTEILPV | 721 | 729 | 9 | HLA-A*02:05 | 0.22 |
| KRSFIEDLL | 814 | 822 | 9 | HLA-C*07:01 | 0.22 |
| DILSRLDKV | 979 | 987 | 9 | HLA-A*02:05 | 0.22 |
| FVSGNCDVV | 1121 | 1129 | 9 | HLA-A*02:05 | 0.22 |
| ASFSTFKCY | 372 | 380 | 9 | HLA-B*15:17 | 0.23 |
| FIEDLLFNKV | 817 | 826 | 10 | HLA-A*02:05 | 0.23 |
| SNFGAISSV | 968 | 976 | 9 | HLA-A*02:05 | 0.23 |
| RLNEVAKNL | 1185 | 1193 | 9 | HLA-A*02:05 | 0.23 |
| ASTEKSNIIRGW | 93 | 104 | 12 | HLA-B*58:01 | 0.24 |
| KLPDDFTGCV | 424 | 433 | 10 | HLA-A*02:05 | 0.25 |
| AIHADQLTPTW | 623 | 633 | 11 | HLA-B*58:01 | 0.25 |
| KSFTVEKGIY | 304 | 313 | 10 | HLA-B*15:17 | 0.26 |
| VVLSFELLHA | 511 | 520 | 10 | HLA-A*02:05 | 0.26 |
| VLSFELLHA | 512 | 520 | 9 | HLA-A*02:05 | 0.26 |
| SVASQSIIAY | 686 | 695 | 10 | HLA-A*26:01 | 0.26 |
| VLYENQKLIA | 915 | 924 | 10 | HLA-A*02:05 | 0.26 |
| YSKHTPINL | 204 | 212 | 9 | HLA-B*15:17 | 0.27 |
| SKVGGNYNY | 443 | 451 | 9 | HLA-C*07:01 | 0.27 |
| YQPYRVVVL | 505 | 513 | 9 | HLA-C*07:01 | 0.27 |
| RVYSTGSNVF | 634 | 643 | 10 | HLA-B*15:17 | 0.28 |
| EVFAQVKQI | 780 | 788 | 9 | HLA-A*26:01 | 0.28 |
| LAGTITSGW | 878 | 886 | 9 | HLA-B*58:01 | 0.28 |
| SLSSTASAL | 937 | 945 | 9 | HLA-A*02:05 | 0.28 |
| FLPFFSNVTW | 55 | 64 | 10 | HLA-B*58:01 | 0.29 |
| NRALTGIAV | 764 | 772 | 9 | HLA-C*07:01 | 0.29 |
| VLYENQKLI | 915 | 923 | 9 | HLA-A*02:05 | 0.29 |
| FKNLREFVF | 186 | 194 | 9 | HLA-C*07:01 | 0.3 |
| WTAGAAAYY | 258 | 266 | 9 | HLA-A*26:01 | 0.3 |
| FRVQPTESI | 318 | 326 | 9 | HLA-C*07:01 | 0.3 |
| ELLHAPATV | 516 | 524 | 9 | HLA-A*02:05 | 0.3 |
| SQSIIAYTM | 689 | 697 | 9 | HLA-A*02:05 | 0.3 |
| SIAIPTNFTI | 711 | 720 | 10 | HLA-A*02:05 | 0.3 |
| IITTDNTFV | 1114 | 1122 | 9 | HLA-A*02:05 | 0.3 |
| FVFLVLLPL | 2 | 10 | 9 | HLA-A*02:05 | 0.31 |
| YQDVNCTEV | 612 | 620 | 9 | HLA-A*02:05 | 0.31 |
| RVYSTGSNV | 634 | 642 | 9 | HLA-A*02:05 | 0.31 |
| KRSFIEDLLF | 814 | 823 | 10 | HLA-C*07:01 | 0.31 |
| FAMQMAYRF | 898 | 906 | 9 | HLA-B*15:17 | 0.31 |
| LQTYVTQQL | 1004 | 1012 | 9 | HLA-A*02:05 | 0.31 |
| GVFVSNGTHW | 1093 | 1102 | 10 | HLA-B*58:01 | 0.31 |
| LQYGSFCTQL | 754 | 763 | 10 | HLA-A*02:05 | 0.32 |
| LLALHRSYL | 241 | 249 | 9 | HLA-A*02:05 | 0.33 |

| | | | | | |
|---|---|---|---|---|---|
| LIANQFNSA | 922 | 930 | 9 | HLA-A*02:05 | 0.33 |
| VSNGTHWFV | 1096 | 1104 | 9 | HLA-A*02:05 | 0.33 |
| SVVNIQKEI | 1175 | 1183 | 9 | HLA-A*02:05 | 0.33 |
| YIWLGFIAGL | 1215 | 1224 | 10 | HLA-A*02:05 | 0.33 |
| ITSGWTFGA | 882 | 890 | 9 | HLA-A*02:05 | 0.34 |
| WTFGAGAAL | 886 | 894 | 9 | HLA-A*02:05 | 0.34 |
| LQIPFAMQM | 894 | 902 | 9 | HLA-A*02:05 | 0.34 |
| FLHVTYVPA | 1062 | 1070 | 9 | HLA-A*02:05 | 0.34 |
| YGFQPTNGVGY | 495 | 505 | 11 | HLA-C*07:01 | 0.35 |
| VYSTGSNVF | 635 | 643 | 9 | HLA-C*07:01 | 0.35 |
| FTISVTTEIL | 718 | 727 | 10 | HLA-A*02:05 | 0.35 |
| YRFNGIGV | 904 | 911 | 8 | HLA-C*07:01 | 0.35 |
| SALGKLQDV | 943 | 951 | 9 | HLA-A*02:05 | 0.35 |
| YTNSFTRGVY | 28 | 37 | 10 | HLA-B*15:17 | 0.36 |
| NLNESLIDL | 1192 | 1200 | 9 | HLA-A*02:05 | 0.36 |
| FVFLVLLPLV | 2 | 11 | 10 | HLA-A*02:05 | 0.37 |
| STQDLFLPF | 50 | 58 | 9 | HLA-B*15:17 | 0.37 |
| RGWIFGTTL | 102 | 110 | 9 | HLA-C*07:01 | 0.37 |
| QLNRALTGI | 762 | 770 | 9 | HLA-A*02:05 | 0.37 |
| NQKLIANQF | 919 | 927 | 9 | HLA-C*07:01 | 0.37 |
| KNIDGYFKI | 195 | 203 | 9 | HLA-A*02:05 | 0.38 |
| MIAQYTSALL | 869 | 878 | 10 | HLA-A*02:05 | 0.38 |
| VLHSTQDLFL | 47 | 56 | 10 | HLA-A*02:05 | 0.39 |
| AIPTNFTISV | 713 | 722 | 10 | HLA-A*02:05 | 0.39 |
| FTGCVIAW | 429 | 436 | 8 | HLA-B*58:01 | 0.4 |
| TSVDCTMYI | 734 | 742 | 9 | HLA-A*02:05 | 0.4 |
| LITGRLQSL | 996 | 1004 | 9 | HLA-A*02:05 | 0.4 |
| KSFTVEKGI | 304 | 312 | 9 | HLA-B*15:17 | 0.41 |
| EMIAQYTSA | 868 | 876 | 9 | HLA-A*02:05 | 0.41 |
| STASALGKL | 940 | 948 | 9 | HLA-A*02:05 | 0.41 |
| GLIAIVMVTI | 1223 | 1232 | 10 | HLA-A*02:05 | 0.41 |
| FTNVYADSF | 392 | 400 | 9 | HLA-B*15:17 | 0.42 |
| RVVVLSFEL | 509 | 517 | 9 | HLA-A*02:05 | 0.42 |
| ARSVASQSI | 684 | 692 | 9 | HLA-C*07:01 | 0.42 |
| MAYRFNGIGV | 902 | 911 | 10 | HLA-A*02:05 | 0.42 |
| NVVIKVCEF | 125 | 133 | 9 | HLA-A*26:01 | 0.43 |
| VSQPFLMDL | 171 | 179 | 9 | HLA-B*15:17 | 0.43 |
| AAAYYVGYL | 262 | 270 | 9 | HLA-A*02:05 | 0.43 |
| LIVNNATNV | 118 | 126 | 9 | HLA-A*02:05 | 0.44 |
| YSSANNCTF | 160 | 168 | 9 | HLA-B*15:17 | 0.44 |
| LTPGDSSSGW | 249 | 258 | 10 | HLA-B*58:01 | 0.44 |
| FQPTNGVGY | 497 | 505 | 9 | HLA-C*07:01 | 0.44 |
| WTAGAAAYYV | 258 | 267 | 10 | HLA-A*02:05 | 0.45 |
| **FTVEKGIYQT** | 306 | 315 | 10 | HLA-A*02:05 | 0.45 |
| GIYQTSNFRV | 311 | 320 | 10 | HLA-A*02:05 | 0.45 |
| FRVQPTESIVR | 318 | 328 | 11 | HLA-C*07:01 | 0.45 |
| FVIRGDEVRQI | 400 | 410 | 11 | HLA-A*02:05 | 0.46 |
| MTKTSVDCTMY | 731 | 741 | 11 | HLA-B*15:17 | 0.46 |
| VIGIVNNTV | 1129 | 1137 | 9 | HLA-A*02:05 | 0.46 |
| SANNCTFEYV | 162 | 171 | 10 | HLA-A*02:05 | 0.47 |
| YRVVVLSF | 508 | 515 | 8 | HLA-C*07:01 | 0.47 |
| QLSSNFGAI | 965 | 973 | 9 | HLA-A*02:05 | 0.47 |
| RFDNPVLPF | 78 | 86 | 9 | HLA-C*07:01 | 0.48 |
| TTLDSKTQSL | 108 | 117 | 10 | HLA-A*02:05 | 0.48 |
| NVYADSFVI | 394 | 402 | 9 | HLA-A*02:05 | 0.48 |
| FERDISTEI | 464 | 472 | 9 | HLA-A*02:05 | 0.48 |
| ILDITPCSF | 584 | 592 | 9 | HLA-C*07:01 | 0.48 |
| GVVFLHVTYV | 1059 | 1068 | 10 | HLA-A*02:05 | 0.48 |
| VFVSNGTHW | 1094 | 1102 | 9 | HLA-B*58:01 | 0.48 |
| LIAIVMVTI | 1224 | 1232 | 9 | HLA-A*02:05 | 0.48 |
| YVSQPFLMDL | 170 | 179 | 10 | HLA-A*02:05 | 0.5 |
| FSTFKCYGV | 374 | 382 | 9 | HLA-A*02:05 | 0.5 |
| **EVFNATRFASVY** | 340 | 351 | 12 | HLA-A*26:01 | 0.8 |
